# scPrior: a domain-specific prior boosts single-cell analysis from few labels across studies and species

**DOI:** 10.64898/2026.11.29.770017

**Authors:** Philipp Flotho, Moritz Piening, Pirya Rani, Matthias Flotho, Andreas Keller

## Abstract

We present scPrior, a fully synthetic single-cell prior for training prior fitted networks (PFNs). Unlike simulators that reproduce existing datasets, scPrior simulates biological and technical variation through randomly instantiated hierarchical models of gene expression without persistent gene identities. A model trained on it interprets each gene’s role from the supplied context alone and generalizes to unseen data better than most foundation models trained on experimental data. Our scPrior-trained network scPFN annotates cells from a small labeled reference, directly on raw counts of all genes. It matches or outperforms all tested foundation models across studies, most clearly across species (91.0% ours, 83.8% TranscriptFormer with 100-cell support per type). Fine-tuning on scPrior consistently improved PFNs (TabICLv2: +2.5 points across studies with 10-cell support). In the ROSMAP cohort, scPFN classified held-out donors by neuritic-plaque density (CERAD) without task-specific training (AUROC 0.755), and its single-nucleus predictions tracked tangle density beyond the plaque label.

---

In recent years, single-cell RNA sequencing (scRNA-seq) has emerged as an important approach for biological discovery, with atlases on the order of a hundred million cells ^1,2^. While those data are sufficient to train foundation models for biology, scRNA-seq data are inherently noisy and rarely have high-quality labels: thousands of cells usually share the same clinical label of a single donor regardless of local differences ^3^. Even today, many large human datasets contain only a few hundred donors as compared to thousands of individuals in state-of-the-art computer vision datasets ^4,5^ and, similarly to other domains, donor diversity improved generalization more than cell number in supervised learning ^6^. A new species, a perturbation screen or a patient cohort is therefore usually analyzed from a few labeled cells or donors, known as few-shot inference.

Single-cell foundation models approach few-shot inference by pretraining on millions of real cells ^7–14^ (Supplementary Note 1). However, foundation models are not easy to train and scRNA-seq data are noisy. Disentangling the contributions of these models, Souza and Mehta reached or approached the best reported results with careful normalization and linear methods alone, and outperformed foundation models on cell types and organisms absent from the training data ^15^. Furthermore, already earlier it has been shown that much simpler methods can match or outperform these models ^16,17^. Also, those models are usually tied to fixed gene vocabularies and often cannot be evaluated on new data with different nomenclature, unclear gene-to-gene mapping or unseen genes. Finally, a model may be evaluated on cells that it saw in pretraining, possibly accidentally, if the cells are part of a separately published sub-cohort (e.g. compare refs. 18 and 19).

Prior fitted networks (PFNs), which are trained on prediction problems sampled from a synthetic prior, solve a new problem from its labeled examples in a single forward pass ^20^. General-purpose PFNs are trained mostly on synthetic tables, and the strongest now outperform tuned ensembles on small datasets ^21–24^. Their prior teaches them to learn algorithms for machine learning, so they can be used on bulk transcriptomes, where they outperformed self-supervised transcriptomic models ^25^. Their priors are generic, however: they encode causal structures between the columns of a table, and these models might benefit from learning the invariances of raw single-cell counts, for example to sequencing depth, batch and donor, which a prior that describes single-cell experiments could teach. In biology, the principle has also been applied to small gene networks and perturbation maps ^26–28^. None of these methods directly addresses tens of thousands of sparse count features under the symmetry that gene identity is unavailable across tasks.

Simulators of scRNA-seq data are mostly designed to reproduce a reference dataset ^29–35^. Fitting a reference produces proper ground truth but can only reproduce effects that can be estimated from the data. Realism alone, however, does not necessarily translate into reliable downstream method evaluations ^29^. While the current generation of scRNA-seq analysis pipelines can work with datasets on the order of 100 million cells already ^2,36^, simulators usually operate on much smaller scales sufficient for qualitative benchmarks.

In fields such as computer vision, natural language processing, and robotics, researchers have demonstrated that models trained predominantly or exclusively on synthetic data can achieve high performance on real-world tasks and domain-specific synthetic data generators and simulators came long before synthetic general-purpose priors: face-analysis models trained on synthetic faces alone ^4,5^ and optical-flow networks trained on rendered scenes ^37^ transfer to real images.

For a PFN, the prior determines what the network can learn, as ablations of the priors of TabICLv2 and Mitra show ^23,38^, so designing the prior is the central modeling step. Here, we show that a PFN can be trained on simulated single-cell experiments alone, and that fine-tuning on the same prior improves general-purpose PFNs on biological classification tasks. We propose scPrior, which procedurally simulates complete single-cell experiments with randomly sampled biology and gene-anonymous tasks. Downstream performance of large PFNs has been shown to struggle with many columns and their dense architecture has large memory and compute implications even for sparse scRNA-seq data ^39^. We propose scPFN, a network of 12.3 million parameters that was trained on these tasks alone, and which can read all tens of thousands of genes of a cell simultaneously. From ten labeled cells per class, scPFN matched general-purpose PFNs and outperformed most single-cell foundation models across studies and species. Fine-tuning on scPrior improved Kumo-L ^24^ and TabICLv2^23^. In an Alzheimer’s disease cohort with donors labeled by plaque density, the predictions of scPFN for single nuclei followed the tangle burden of the donors.

## Results

### Hierarchical, procedural simulation of single-cell experiments

In supervised learning, a network learns the mapping from data to labels. PFNs, however, learn algorithms that find this mapping from labeled examples ^20,21,23,24,40,41^. Thus, for in-context learning of single-cell classification, every task from the prior needs to provide a complete single-cell dataset with labeled and unlabeled cells. Furthermore, a new dataset with thousands of cells has to be drawn fast enough to supply training. We examined five of the most established single-cell simulators, and they cannot supply this. None can draw a new experiment design for every dataset, and three of the five need hours for a single simulation ^31–35^ (Fig. 1c,d and Supplementary Note 2). We built scPrior, a hierarchical, procedural model of scRNA-seq experiments. Every dataset is generated from explicit sampling rules, without fitted references, and each level of an experiment is sampled within the level above (see Fig. 1a and Extended Data Fig. 1a,b). For each simulated dataset, scPrior first draws the design of a whole experiment and randomly generated biology. It generates a hierarchy of cell types with hidden subtypes and gene programs, and then creates a donor distribution with covariates such as age and sex, and the studies and batches in which the donors are measured (see Methods). It then samples individual cells from this design. Donors differ in the composition of their cell types, in their usage of shared programs and through aging. Studies, batches and donors shift expression and sequencing depth. Counts are drawn from a gamma–Poisson model ^42^ whose dispersion decreases with expression. In the configuration we used for the experiments in this paper, a training dataset has eight donors, eight cell types, 16,384 cells and 8,192 genes, in which cells separate by cell type and donors mix within each type (Fig. 1b), but the simulator scales to any configuration.

**Fig. 1.**
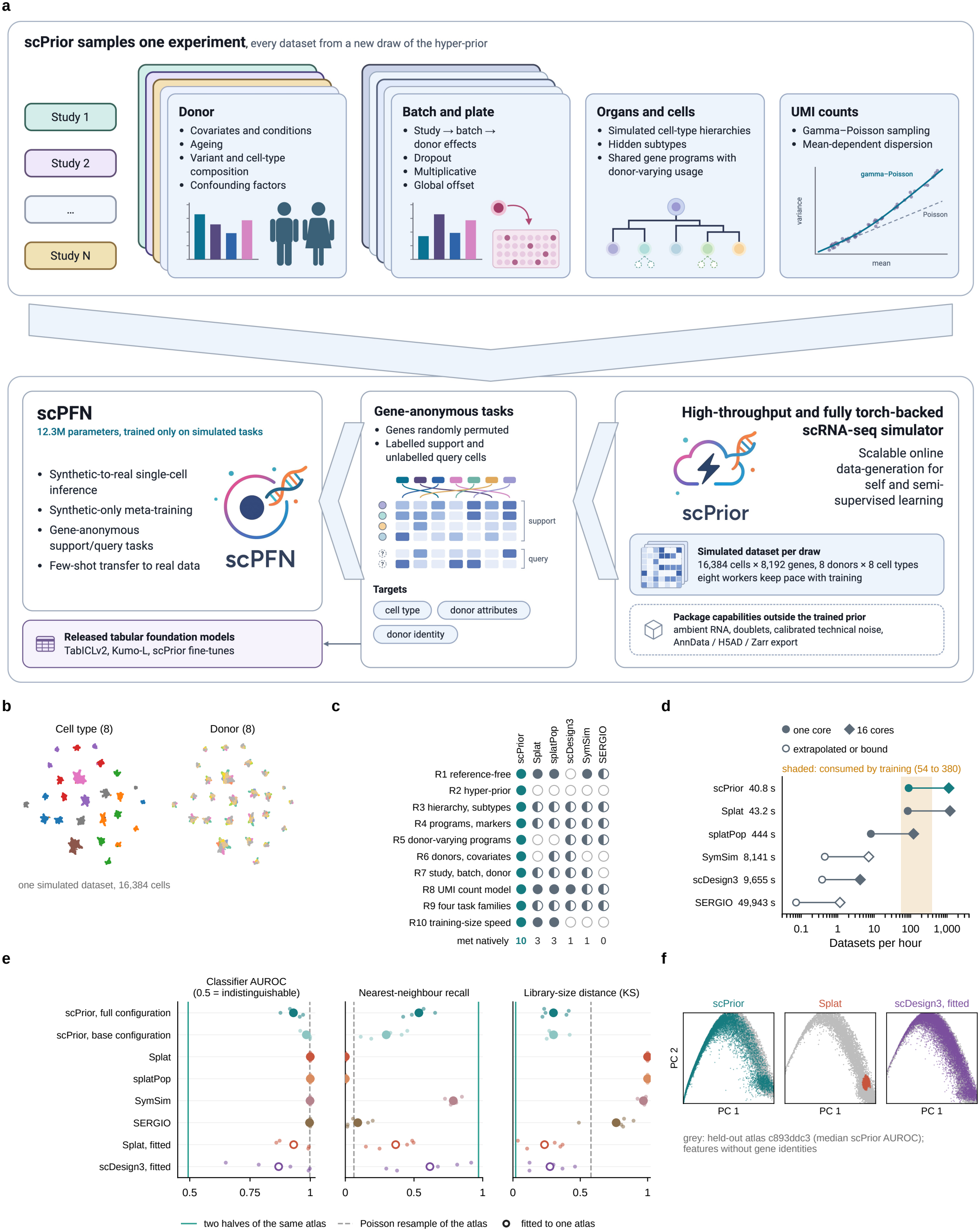
A simulator of single-cell experiments provides a prior for prior fitted networks. **a**, scPrior samples an experiment design (cell-type hierarchy and gene programs, donors with covariates, studies and batches, count observation) and renders it as gene-anonymous few-shot tasks that train scPFN or fine-tune released general-purpose PFNs (details in Extended Data Fig. 1). The dashed box lists package capabilities outside the trained prior. **b**, One simulated dataset, colored by cell type and by donor. **c**, Requirements met natively by scPrior and five published simulators. Filled circles mark native support, half-filled circles partial support and open circles none. R10 (speed) is met when eight one-core workers generate datasets at least as fast as training consumed them in its final 16,000 updates (d). **d**, Datasets of 16,384 cells and 8,192 genes generated per hour on one CPU core (circles, with the seconds per dataset at the left) and with 16 cores (diamonds). With 16 cores, scPrior and Splat ran 16 workers, splatPop 16 independent processes and scDesign3 its option to use several cores for one dataset. SymSim and SERGIO have no such option, and their diamonds mark 16 times the one-core value as an upper bound. Open symbols are extrapolated from smaller runs or are bounds. The shaded band spans the datasets per hour that training on one GPU consumed, from its final 16,000 updates to its first 40,000. **e**, Atlas plausibility against five held-out atlases: classifier two-sample AUROC, nearest-neighbor recall and library-size distance. Small points show atlases and large points means, with reference levels for two halves of the same atlas and for Poisson resamples of it. Open circles mark simulators fitted to one atlas. **f**, The held-out atlas with scPrior’s median separability (gray), with simulated cells overlaid, on the first two principal components of per-cell features without gene identities.

Each simulated dataset is cut into 32 training tasks (Extended Data Fig. 1c). A task has a target (the cell type, a donor attribute or the identity of the donor), between 1 and 100 labeled cells per class and unlabeled query cells to classify. It keeps 2,048, 4,096 or 8,192 of the genes in random order and without names, so that the genes are anonymous: within a task a column is the same gene in labeled and query cells, but nothing identifies a gene across tasks. scPFN receives the labeled and the query cells of one task and returns class probabilities for the query cells. Training does not contain any real cell, gene identity or label. scPFN was trained on scPrior alone, in two stages: 80,000 updates in the base configuration and 16,000 in the full configuration, which adds the cell-type hierarchy, hidden subtypes, donor-varying programs and donor composition. Released general-purpose PFNs were fine-tuned on tasks from the full configuration.

We derived ten requirements that a simulator has to meet to be used as a prior for single-cell classification (see Methods). Splat, splatPop ^31,32^, scDesign3^33^, SymSim ^34^ and SERGIO ^35^ each meet at most three of them natively, and none draws a new experiment design for every dataset or natively generates donors with covariates (Fig. 1c). A prior that is generated during training has to be produced at least as fast as training consumes it. On eight CPU cores, scPrior generated 582 datasets per hour, whereas training on one GPU consumed at most 380 per hour. The GPU, and not the simulator, therefore limited training (Fig. 1d). Splat is about as fast as scPrior but lacks the hierarchical, donor-aware content, and scDesign3, SymSim and SERGIO need hours per dataset (Extended Data Fig. 2b,d and Supplementary Note 2).

The ranges of the scalar parameters of scPrior, such as sequencing depth, dispersion, donor variation and marker strength, were calibrated so that simulated datasets cover the corresponding summary statistics of four datasets from brain, blood and kidney (see Methods). This is all that real data contributed to the prior. We measured atlas plausibility on five atlases that were used neither for calibration nor for model selection. A classifier separated the datasets of scPrior from the cells of these atlases with a mean area under the receiver operating characteristic curve (AUROC) of 0.930. An AUROC of 0.5 means that simulated and real cells cannot be told apart. The default simulators reached 0.997 to 1.000 (Fig. 1e,f). Simulators fitted to an atlas came as close or closer (Splat 0.931, scDesign3 0.869), and the base configuration was further away (0.984). scPrior can also add technical artifacts such as ambient RNA, doublets and dropout (Extended Data Fig. 2c), which were not part of the trained prior, and training with them did not make models more robust to such artifacts in the query cells (Extended Data Fig. 2e–g and Supplementary Note 2).

### Real-world cross-study and cross-species benchmark

We evaluated scPFN, general-purpose PFNs, ten single-cell foundation models and classical methods on the same benchmark of four suites, each comprising a set of related evaluation tasks (Supplementary Table 2). The cross-study suite contains 72 human cell-typing tasks from 19 tissue groups in which the labeled cells (the support) and the cells to classify (the query) come from different studies. A second suite contains further human cell-typing tasks of two kinds: 9 post-cutoff tasks, whose query collections were released after every foundation model’s corpus cutoff, and 6 new-donor tasks, whose query cells come from new donors of a cohort (Extended Data Fig. 4c). The species suite contains 37 cell-typing tasks in 12 species, from *Arabidopsis* to planarian, among them species that no foundation model was trained on. The fourth suite, beyond cell type, contains tasks whose label is not a cell type, in five families: the disease, age group and sex of a donor (sex with all sex-chromosome genes masked), the drug or CRISPR-interference target that perturbed a cell, and the developmental stage of zebrafish cells. We tested different few-shot configurations with support budgets of either 1, 10 or 100 labeled cells per class or 2, 4 or 8 donors per class. Five further panels served to set parameter ranges and to choose between model variants: four core panels of PBMCs and human cortex and one kidney panel. We call them the development panels and report them apart from the benchmark (Extended Data Fig. 3). Where a foundation model’s pretraining corpus contained a task’s query cells, its result is shown in gray (Extended Data Fig. 4), which was the case for 261 of the 720 pairs of task and foundation model in the cross-study suite.

We report the balanced accuracy on the query cells, or the donor AUROC for donor phenotypes, averaged for each task over five random draws of the labeled cells. Two models are compared by the mean difference of their task values over the tasks that both completed, in percentage points, with a 95% interval from a bootstrap that resamples the published collections that supplied the query cells (see Methods). We call a model ahead of or behind another when this interval excludes zero, and level with it when the interval includes zero.

### scPFN matches general-purpose PFNs

scPFN has 12.3 million parameters, TabICLv2 about 28 million ^23^ and Kumo-L 214 million ^24^. scPFN was trained on a schedule of 384,000 simulated tasks cut from 12,000 simulated datasets. TabICLv2 and Kumo-L report about 35 million and 138 million synthetic tables for their pretraining ^23,24^, so scPFN saw 1.1% and 0.3% as many training problems, about 90 and 360 times fewer. On the cross-study tasks it was equivalent to TabPFN-3.5, TabICLv2 and Kumo-L within two percentage points with 10 and 100 labeled cells per class, except that it was ahead of TabICLv2 with ten (mean paired differences of 0.2, 1.5 and 0.2 points with ten and −0.6, −0.3 and −0.6 with 100). With one labeled cell per class, its mean balanced accuracy over the 72 tasks was 22.9 percentage points higher than that of TabPFN-3.5 (20.1–25.6). It was 12.5 points higher than that of TabICLv2 and 9.5 points higher than that of Kumo-L (Fig. 2a, Table 1 and Extended Data Fig. 5). On the species tasks it was likewise ahead with one cell per class (30.1, 17.3 and 12.2 points) and with 100, and level with ten. scPFN read all genes of each task (up to 59,392) and thus needed no gene selection, at a cost of at most 1.5 points against the same model on 2,000 highly variable genes. TabPFN-3.5 lost up to 6.4 points on the 72 tasks when given all genes, so the general-purpose PFNs were compared on 2,000 genes (Extended Data Fig. 6 and Supplementary Table 13). On this standard selection and with ten labeled cells per class on the cross-study tasks, TabPFN-3.5 was 10.3 percentage points ahead of TabPFN-Wide and 16.0 ahead of GeneICL, PFNs built for many feature columns and for bulk transcriptomes, both given all genes ^25,39^. Each of the three general-purpose PFNs was ahead of or level with nine of the ten single-cell foundation models (Supplementary Table 12).

**Table 1.** Balanced accuracy, donor AUROC and explanation time of scPFN and the compared models by suite and support budget.

|  | Cross-study |  |  | Species |  |  | Unseen species |  | Beyond cell type |  | Explain |
| Model | 1 | 10 | 100 | 1 | 10 | 100 | 1 | 10 | Donor | Pert. | s/cell |
|---|---|---|---|---|---|---|---|---|---|---|---|
| scPFN | 60.3 | 80.3 | 82.2 | **59.3** | 80.4 | **91.0** | 47.6 | 76.5 | 66.3 | 40.4 | **0.060** |
| TabPFN-3.5<sup>†</sup> | 37.4 | 80.1 | 82.7 | 29.3 | 79.9 | 87.3 | 20.9 | 77.4 | – | – | 2.4 |
| TabICLv2 | 47.8 | 78.8 | 82.4 | 42.1 | 79.4 | 87.5 | 30.6 | 77.8 | 65.8 | 34.1 | – |
| TabICLv2 + scPrior | 57.7 | **81.3** | **83.6** | 54.8 | 80.5 | 88.7 | 39.3 | 77.8 | 67.0 | 41.9 | – |
| Kumo-L | 50.8 | 80.2 | 82.8 | 47.1 | 81.2 | 87.9 | 34.5 | 80.6 | 66.4 | 40.2 | – |
| Kumo-L + scPrior | 59.2 | **81.3** | 83.3 | 58.7 | **81.8** | 88.0 | **49.1** | **81.4** | 66.4 | **42.0** | 3.3 |
| UCE | 73.4 | **83.3** | 81.3 | 57.0 | 71.7 | 78.9 | 27.5 | 54.9 | 66.1 | 25.0 | 139 |
| TranscriptFormer (Metazoa) | 72.0 | 78.8 | 79.8 | 57.7 | 72.3 | 83.8 | 28.0 | 60.2 | 63.1 | 30.4 | – |
| TranscriptFormer (Sapiens) | 62.1 | 77.1 | 78.8 | 36.1 | 57.2 | 67.8 | 22.5 | 52.5 | 62.7 | 31.1 | 47.3 |
| SCimilarity<sup>§</sup> | ***76.8*** | *78.2* | 76.9 | *70.3* | *73.8* | *78.5* | – | – | 64.8 | 26.5 | – |
| scConcept (170M) | 63.6 | 79.0 | 78.9 | *53.8* | *71.5* | *83.1* | – | – | 65.4 | 26.9 | – |
| scConcept (30M) | 64.4 | 79.7 | 78.6 | *64.3* | *79.6* | *85.6* | – | – | 63.8 | 25.7 | – |
| scGPT | 62.6 | 78.4 | 77.1 | *64.2* | *80.9* | *85.5* | – | – | 65.3 | 25.5 | 11.0 |
| Geneformer V2 | 49.3 | 78.9 | 80.2 | *53.3* | *82.4* | *88.8* | – | – | 67.7 | 37.0 | 152 |
| Geneformer V1 | 35.3 | 61.4 | 69.6 | *34.9* | *59.4* | *74.2* | – | – | 63.1 | 24.7 | – |
| scPRINT-2 | ***64.3*** | *70.8* | 73.4 | *34.0* | *42.3* | 47.2 | – | – | 63.5 | *16.3* | – |
| Logistic regression | 40.2 | 77.9 | 81.3 | *35.6* | 78.9 | 87.3 | 25.1 | 74.0 | 66.9 | 33.9 | – |
| kNN | 39.6 | 57.2 | 77.4 | 33.8 | 56.9 | 85.6 | 21.4 | 47.4 | **68.7** | 17.9 | – |
| CellTypist | 42.2 | 74.8 | 80.3 | 41.1 | 77.3 | 87.6 | 30.5 | 77.4 | – | – | – |
| SingleR | 55.4 | 78.3 | 79.3 | 52.7 | 77.7 | 87.4 | 34.9 | 66.7 | – | – | – |
| Seurat label transfer | – | 76.1 | 81.1 | – | 69.2 | 86.8 | – | 58.5 | – | – | – |
| scANVI | – | 75.1 | 80.4 | – | 75.5 | 86.1 | – | 74.0 | – | – | – |

Columns give mean balanced accuracy (%) with 1, 10 or 100 labeled cells per class on cross-study human cell typing (Cross-study, 72 tasks, 43 with 100 cells), on cell typing across species (Species, 37 tasks, 21 with 100 cells) and on the four tasks from species that no foundation model has seen (Unseen species, no task with 100 cells). Beyond cell type, they give donor AUROC × 100 with four donors per class for donor phenotypes (disease, age group and masked sex pooled) and balanced accuracy with ten cells per class for perturbation identity. The last column gives the median seconds on a single GPU to explain one cell over every gene in the model’s input, by one-sweep deletion for scPFN, exact deletion for the general-purpose PFNs and extrapolated in silico deletion for foundation models. scPFN reads all genes, the general-purpose PFNs, logistic regression and kNN read 2,000 highly variable genes, and the other models the genes of their declared input routes (see Methods). Seurat and scANVI need at least ten labeled cells per class. Gray marks a model that saw query cells of at least one averaged task in pretraining. Italics mark means over the subset of tasks to which a model could be applied or on which it ran. Such means are not comparable with full-suite means (paired comparisons are in Fig. 3), and means over less than 95% of the tasks are not ranked. Bold marks the best value overall and the best value without pretraining exposure, with ties at displayed precision all bold. A model trained on scPrior (scPFN, or TabICLv2 or Kumo-L after fine-tuning) has the highest ranked value in seven of the ten columns of balanced accuracy and donor AUROC, and the highest value without pretraining exposure in eight. The exceptions are the cross-study tasks with one labeled cell per class, where SCimilarity leads overall and scPRINT-2 among the models without exposure, the cross-study tasks with ten, where UCE leads in gray, and donor phenotypes, where kNN leads. Paired comparisons with intervals are in Fig. 2e and Supplementary Table 14. Dashes mark comparisons that were not applicable or not run. <sup>†</sup>Non-commercial license. <sup>§</sup>Trained with cell-type labels.

**Fig. 2.**
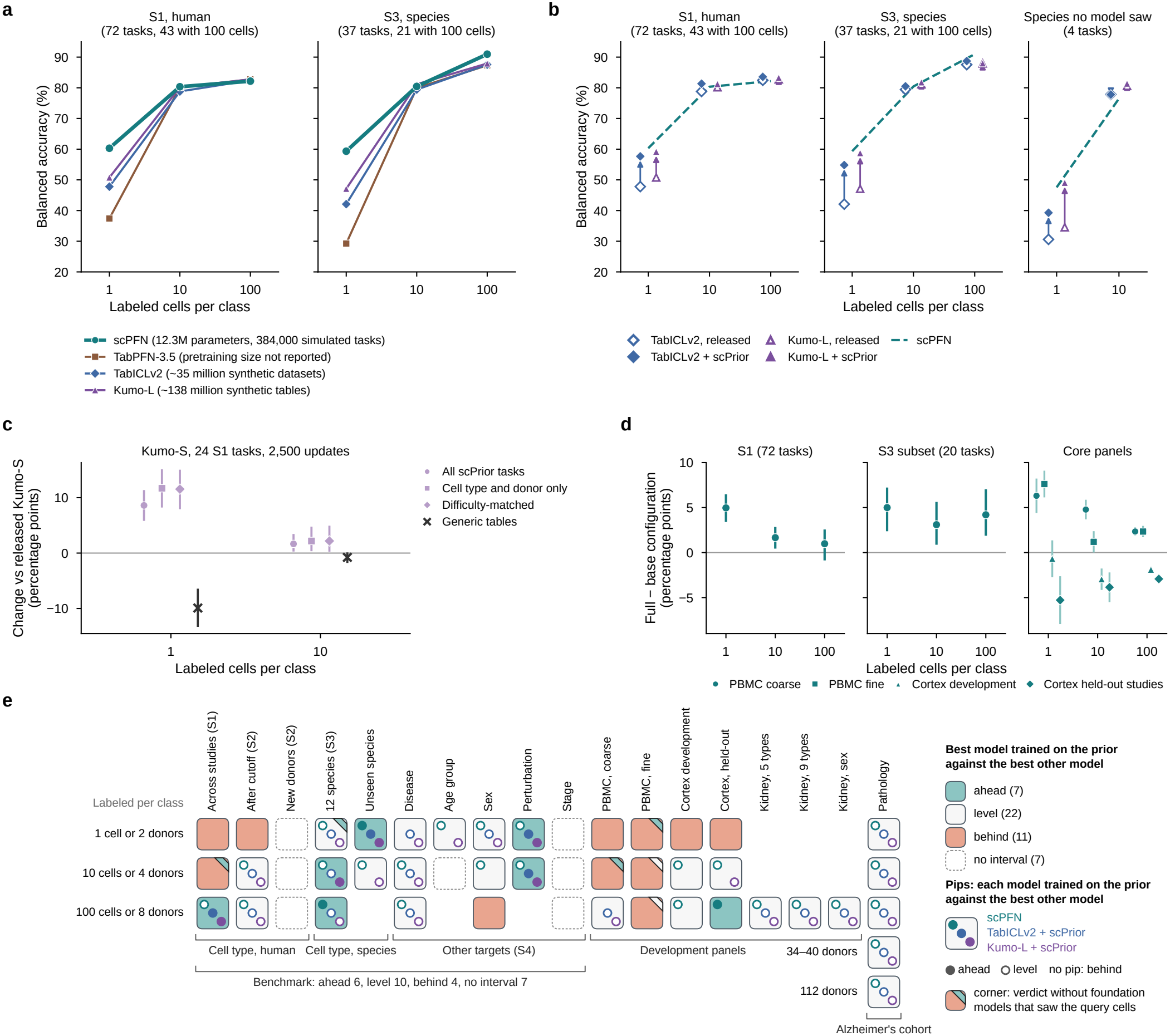
A network trained on simulated tasks alone matches general-purpose PFNs, and the same prior improves them. **a**, Mean balanced accuracy of scPFN (all genes) and of TabPFN-3.5, TabICLv2 and Kumo-L (2,000 highly variable genes) with 1, 10 and 100 labeled cells per class on cross-study human cell typing (72 tasks, 43 with 100 cells) and on cell typing across species (37 tasks, 21 with 100 cells), with the pretraining scale that each developer reports. **b**, Fine-tuning on scPrior. Released (open) and prior-trained (filled) TabICLv2 and Kumo-L are shown per budget on the cross-study tasks, the species tasks and the four tasks from species that no foundation model has seen, with scPFN as a dashed line. **c**, Cellular versus generic tasks. Kumo-S on a 24-task subset of the cross-study tasks after fine-tuning on scPrior tasks (all, cell-type and donor-identity tasks only, or difficulty-matched) or on generic synthetic tables, which also differed in size, for the same number of updates, relative to the released model. **d**, The prior within scPFN. Matched variants without the gene–gene operator were finished in the full or the base configuration and are compared per budget on the cross-study tasks, a 20-task species subset and the core panels. In a–d, points show means over tasks and bars 95% cluster-bootstrap intervals over query collections (for the core panels, *t* intervals over 20 support draws). **e**, Dice plot ^43^ of all 47 comparisons between the models trained on the prior and the best other model, by task family (columns) and labeled cells or donors per class (rows). The color of a die gives the verdict for the best model trained on the prior: ahead or behind (95% interval of the paired difference above or below zero), level (interval including zero) or no interval (a single query collection). Pips mark the three models at fixed positions, filled where a model is ahead of the best other model and open where it is level. Corners give the verdict when foundation models that saw the query cells are set aside, where it differs. The development panels served to set parameter ranges and to choose between model variants, and the cohort comparison uses donor AUROC (Extended Data Fig. 9).

### Fine-tuning general-purpose PFNs with scPrior

Fine-tuning on 40,000 tasks from scPrior raised the mean balanced accuracy of TabICLv2 for single-cell data over the cross-study tasks with one labeled cell per class by 9.9 percentage points (8.0–11.7). That of Kumo-L rose by 8.4 points (6.7–10.1). On the species tasks the gains were 12.7 and 11.6 points (Fig. 2b). On a 24-task subset of the cross-study tasks, fine-tuning of the smaller Kumo-S on scPrior tasks raised its accuracy with one labeled cell per class by 8.6 points. The same number of updates on generic synthetic tables, which also differed in size from the simulated tasks, lowered it by 9.9 (Fig. 2c), so that fine-tuning as such does not explain the gain. After fine-tuning, the two large general-purpose PFNs were level with or ahead of scPFN on the cross-study tasks with 10 and 100 cells per class (Table 1), whereas scPFN remained ahead on the species tasks with 100. On generic tables, balanced accuracy on 21 TabArena tasks ^44^ fell by 1.6 and 1.5 points (Extended Data Fig. 7). For every task family and support budget, we compared the best model trained on the prior (scPFN or one of the two general-purpose PFNs after fine-tuning) with the best other model (Fig. 2e). Of the 20 comparisons of the benchmark that have an interval, the best model trained on the prior was ahead in 6, level in 10 and behind in 4 (Supplementary Table 14).

Within scPFN, finishing training in the full rather than the base configuration, in matched variants without the gene–gene operator of the network, raised cross-study accuracy by 5.0 points (3.5–6.3) with one labeled cell per class, 1.7 (0.6–2.7) with ten and 1.0 (−0.7 to 2.4) with 100. On a 20-task species subset it raised accuracy by 5.0, 3.1 and 4.2 points (Fig. 2d). The two variants also differ in four aspects of task construction (see Methods). The effect was positive on the PBMC development panels, negative on the cortex panels (Fig. 2d) and small on the tasks beyond cell type (Extended Data Fig. 7). Further variants added properties of real experiments: simulated datasets with more donors and studies and wider gene panels changed the accuracy on the cross-study tasks by at most 0.2 points, and study-specific gene absence and detection lowered it by 3.7 points (Supplementary Table 9 and Supplementary Note 2).

### scPFN is ahead of or level with all foundation models from 100 labeled cells

With 100 labeled cells per class on the cross-study tasks, scPFN was ahead of nine of the ten single-cell foundation models and level with UCE (0.9 points, −1.0 to 2.9). With ten, it was ahead of six, level with three and behind UCE, whose mean balanced accuracy was 2.9 percentage points higher (Fig. 3a). With a single labeled cell per class, six foundation models were ahead, by 3.3 to 16.7 points, among them scPRINT-2, which had seen none of the query cells, and SCimilarity, which was trained with cell-type labels (Supplementary Table 15 and Supplementary Note 2).

**Fig. 3.**
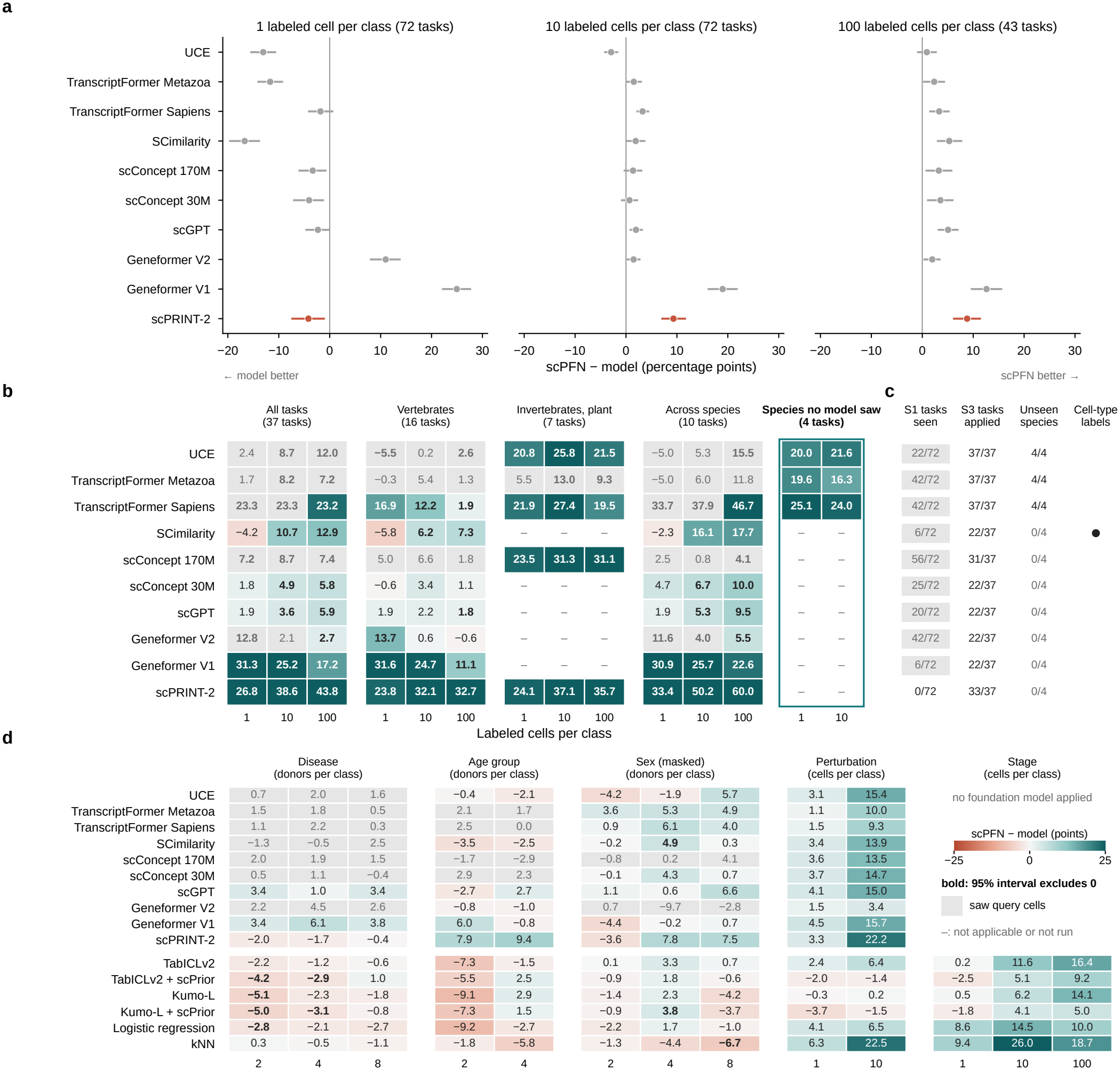
From 100 labeled cells per class, scPFN is ahead of or level with all single-cell foundation models across studies and species. **a**, scPFN minus each of ten single-cell foundation models in balanced accuracy on the cross-study tasks with 1, 10 and 100 labeled cells per class. Points show means over tasks and bars 95% cluster-bootstrap intervals over query collections, in red for models that saw none of the query cells. **b**, The same comparison on the species tasks by species group, on the tasks each model could be applied to. Numbers give mean differences in percentage points, bold marks 95% intervals that exclude zero, and the box marks species that no foundation model has seen. **c**, Cross-study tasks whose query cells each model saw in pretraining, species tasks it could be applied to and, of these, the four from species that no model has seen. A dot marks the model trained with cell-type labels. **d**, Beyond cell type. scPFN minus each foundation model, general-purpose PFN and classical model in donor phenotypes (disease, age group and sex with sex-chromosome genes masked, donor AUROC × 100 with 2, 4 or 8 donors per class, for age group 2 or 4), perturbation identity (balanced accuracy with 1 and 10 cells per class) and zebrafish developmental stage (1, 10 and 100 cells, no foundation model applied). Bold marks 95% intervals that exclude zero and is shown only for families with at least three query collections. In all panels, gray marks a model that saw query cells of at least one task in pretraining, and dashes mark comparisons that were not applicable or not run.

On the species tasks, in paired comparisons on the tasks each model could run, scPFN was ahead of all ten foundation models with 100 labeled cells per class (Fig. 3b). Its mean balanced accuracy over the 21 tasks with 100 cells was 91.0%, against 83.8% for TranscriptFormer (Metazoa), the most accurate of the foundation models that could be applied to all of them (Table 1). With ten, scPFN was ahead of nine of ten, and with one it was ahead of five and level with five. On the four tasks from planarian and *Nematostella*, species that no foundation model has seen, scPFN led the three applicable foundation models by 19.6 to 25.1 points with one cell per class, whereas the seven bound to fixed gene vocabularies could not be applied (Fig. 3b,c). On the cross-study tasks, scrambling gene identities cost the foundation models 24.3 to 43.8 points with ten cells per class, and left scPFN’s predictions unchanged up to numerical rounding (Extended Data Fig. 8).

Beyond cell type, scPFN’s mean accuracy in identifying drugs and CRISPR-interference targets with ten cells per class exceeded that of every foundation model by 3.4 points or more, on seven tasks from two query collections (Fig. 3d). On disease and masked sex it was level with or ahead of every foundation model, but with two donors per class logistic regression, Kumo-L and both general-purpose PFNs fine-tuned on the prior were more accurate on disease (Fig. 3d, with age group and developmental stage in Extended Data Fig. 9). On Alzheimer’s neuropathology in the Religious Orders Study and Rush Memory and Aging Project (ROSMAP) ^45^, a cohort of which scPFN had never seen a cell, gene identity or label (see Methods), its donor AUROC rose from 0.529 with two donors per class to 0.612 (0.575–0.649) with 34 to 40, level with the general-purpose PFNs and ahead of eight of ten foundation models (Extended Data Fig. 9d). In microglia, Kumo-L trained on the prior led with a donor AUROC of 0.692, against 0.662 for scPFN (Supplementary Table 11).

### Models trained on the prior outperform logistic regression in cell typing

Logistic regression on selected genes is a baseline that single-cell foundation models often do not exceed ^15,17^, so we compared the models trained on the prior with it directly, in cell typing across studies and across species (Supplementary Table 16). On all genes, the input of scPFN, scPFN was ahead of logistic regression at every support budget in both suites. On the cross-study tasks its mean balanced accuracy was higher by 19.2 percentage points (16.9–21.4) with one labeled cell per class, 7.9 (6.1–9.8) with ten and 2.5 (1.4– 3.7) with 100. Against logistic regression on 2,000 highly variable genes scPFN was 2.5 points ahead with ten cells on the cross-study tasks (0.9–4.1) and level with 100 (0.8 points, −0.8 to 2.4). The general-purpose PFNs read the same 2,000 genes as this baseline, and after fine-tuning on the prior they were ahead of it at every budget on the cross-study tasks. In all six combinations of suite and budget, at least one model trained on the prior was ahead of logistic regression on selected genes.

### One sweep attributes a prediction to every gene

Because scPFN pools the per-gene comparisons with functions that ignore the order of the genes, the effect of deleting each gene can be computed for all genes of a cell in one sweep (Fig. 4a). On a single GPU, this sweep estimated the deletion effects of the 8,600 to 32,000 genes of a cell in 0.060 s and agreed with exact gene deletion (median per-cell Spearman correlation 0.998). Exact deletion took 2.4 s per cell for TabPFN-3.5 and 3.3 s for Kumo-L after fine-tuning, on 2,000 genes each (Fig. 4b). Among 19 canonical markers of a PBMC task, the sweep gave *CD79A* and *MS4A1* the largest attributions for B cells (Fig. 4c,d). Over all genes, the rankings of scPFN recovered interferon-stimulated genes after interferon-*β* stimulation and sex-chromosome genes in unmasked sex prediction with average precisions of 0.111 and 0.126, against at most 0.095 and 0.078 for the explanations of the general-purpose PFNs and 0.0060 and 0.0004 for random rankings (Fig. 4e). A differential-expression test on the support cells recovered both better (0.151 and 0.142). The sweep missed CRISPR-interference targets (0.008 against 0.0010 for random rankings), which replacing a gene by its value in the other classes recovers, as shown below (Extended Data Fig. 10 and Supplementary Note 2).

**Fig. 4.**
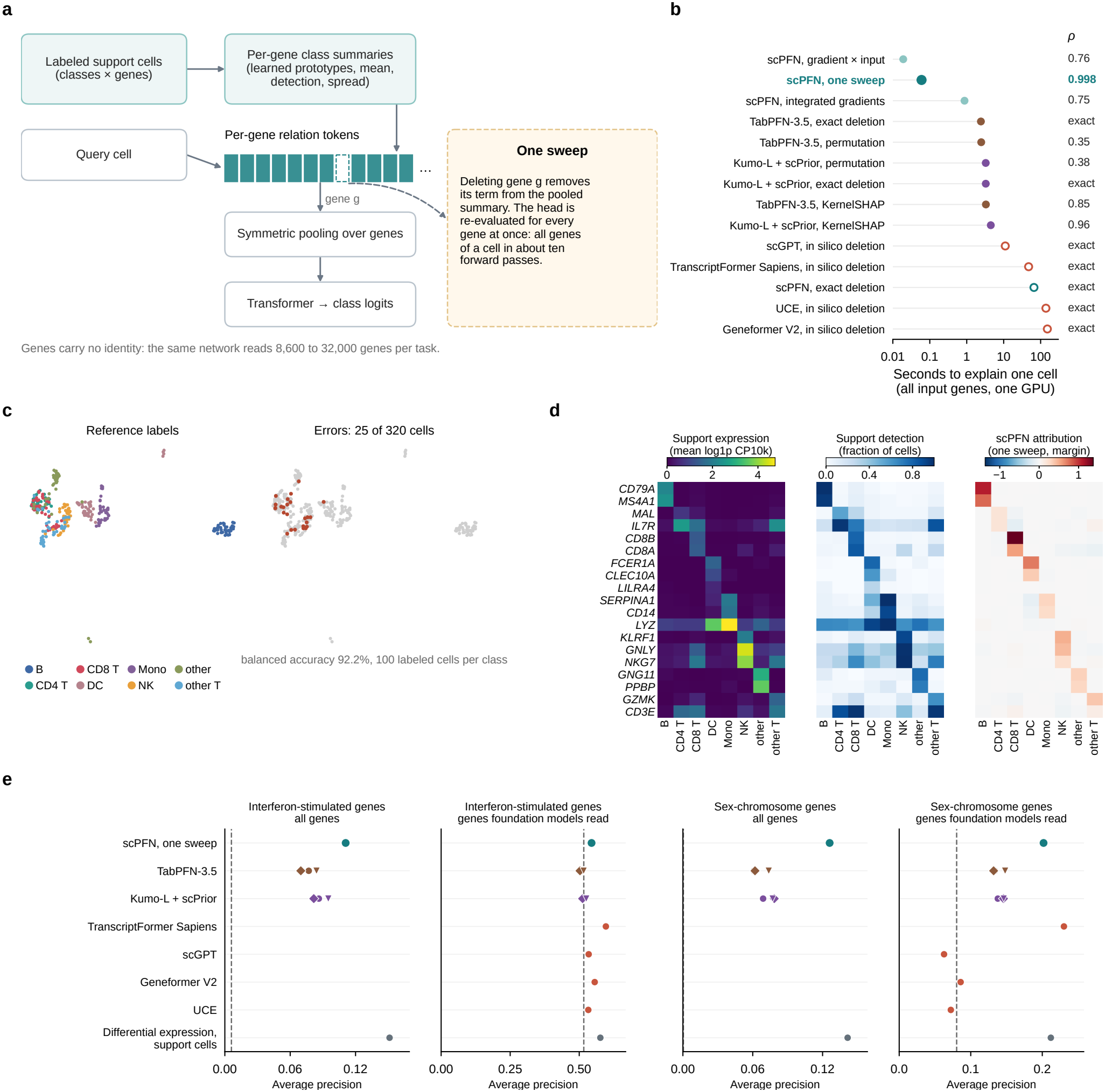
One sweep attributes a prediction to every gene of a cell. **a**, scPFN compares each query cell with summaries of the labeled support cells and pools per-gene relations symmetrically (full architecture in Extended Data Fig. 1d,e). Deleting a gene therefore changes the pooled summaries in a way that can be evaluated for all genes of a cell in one sweep (8,600 to 32,000 genes in the tasks explained here). **b**, Seconds to explain one cell over every gene of the model’s input on one GPU, and agreement with the model’s own exact gene deletion (*ρ*, median per-cell Spearman correlation, ‘exact’ for the deletion itself). Shown are scPFN (one sweep, gradient-based alternatives and exact deletion), general-purpose PFNs (exact deletion and two approximations on 2,000 genes) and foundation models (in silico deletion). Open symbols mark times extrapolated from the measured time per gene. **c**, PBMC query cells (100 labeled cells per class) colored by reference label and by prediction error. **d**, Canonical PBMC markers, grouped by the class they mark: expression and detection in the support cells and scPFN attribution. **e**, Recovery of genes with known ground truth (average precision) for interferon-stimulated genes after interferon-*β* stimulation and sex-chromosome genes in unmasked sex prediction, over all genes and over the genes that foundation models read. Circles mark deletion (one sweep for scPFN, exact for general-purpose PFNs and in silico for foundation models), diamonds KernelSHAP, triangles permutation importance and dashed lines random rankings, and a differential-expression test on the support cells serves as reference. CRISPR-interference targets are shown in Extended Data Fig. 10.

### Predictions from plaque labels follow tangle burden

A pseudobulk analysis of the full ROSMAP atlas from which the benchmark donors were drawn lists, for each cell type, the genes that differ between donors with definite Alzheimer’s disease (CERAD score 1, the highest density of neuritic plaques) and without it (CERAD 4) ^46^. In the ROSMAP benchmark, scPFN’s explanations recovered the microglial genes higher in the disease with an average precision of 0.124 with two donors per class and 0.279 (0.268–0.291) with 112, against 0.091 for genes of matched expression, and supports with permuted labels stayed at that level (0.103; Fig. 5a, with other cell types in Supplementary Table 17). PTPRG, the largest microglial change in the atlas analysis, rose from rank 349 with two donors per class to rank 2 of 13,656 genes with 112 (Fig. 5c). The class-mean difference of the labeled donors recovered these genes slightly better (0.308 with 112 donors per class).

**Fig. 5.**
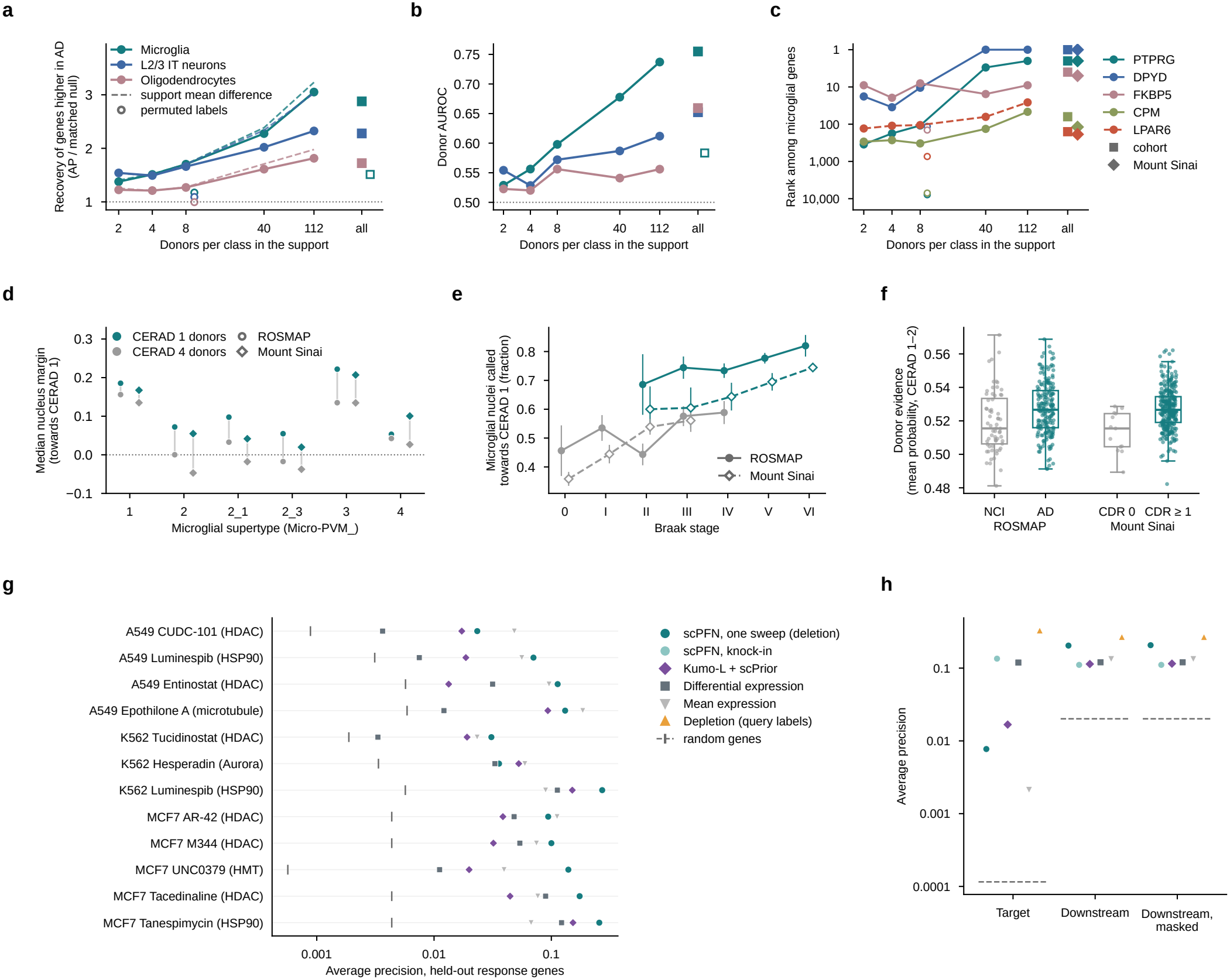
Predictions follow Alzheimer’s pathology beyond the labels, and explanations recover drug responses. **a–c**, ROSMAP, CERAD 1 versus 4. **a**, Recovery of the genes that a pseudobulk analysis of the full atlas found higher in definite Alzheimer’s disease, as the average precision of scPFN’s attribution ranking divided by that of random genes of matched detection, expression and variation, against the number of labeled donors per class (benchmark cases, ten splits; squares, every ROSMAP donor explained once by five-fold cross-fitting). Dashed lines, the class-mean difference of the labeled donors as ranking; open circles and open squares, supports with permuted labels. **b**, Donor AUROC on the 20 scored nuclei per donor. **c**, Rank of microglial genes of the atlas analysis in scPFN’s attributions, on the side of the disease (solid) or of its absence (dashed, homeostatic LPAR6), median over splits; squares, the cohort; diamonds, Mount Sinai donors classified with ROSMAP supports. **d–f**, Cohort scale, microglia, prespecified analyses. **d**, Median margin of single nuclei toward CERAD 1 by supertype of the atlas annotation, in CERAD 1 (teal) and CERAD 4 donors (gray), for ROSMAP donors (circles, cross-fitted) and Mount Sinai donors classified with ROSMAP supports (diamonds). **e**, Fraction of a donor’s microglial nuclei called toward CERAD 1 against Braak stage, by class (colors as in d) and bank, mean ± s.e.m. over donors (stages with at least five donors). **f**, Donor evidence (mean predicted probability of CERAD 1–2, CERAD 1–2 versus 3–4 supports) among donors with CERAD 1–2 and Braak stage IV or higher, without cognitive impairment (NCI; Mount Sinai, clinical dementia rating 0) or with Alzheimer’s dementia (AD; clinical dementia rating at least 1). **g**, sci-Plex3: recovery of the 100 genes that changed most in held-out cells of the same drug at a tenth of the dose (against vehicle) by scPFN’s one-sweep attributions of the drug’s cells, exact deletion in Kumo-L trained on scPrior, a differential-expression test on the support cells and mean expression, for the drugs with a measurable response (ticks, random genes). **h**, CRISPR interference in four screens: recovery of the depleted target and of the downstream response (genes that changed in held-out cells of the same target, without the target), by deletion and by knock-in (each gene replaced by its value in the other classes), mean over three support draws; dashed, random genes. Depletion ranks genes by their reduction in the query cells and uses the query labels.

At the scale of the cohort, five-fold cross-fitting predicted and explained each of the 451 ROSMAP donors with enough microglia once, with supports of 159 to 167 donors per class and no case–control matching (see Methods). scPFN read the raw counts of all genes without gene selection. Its donor AUROC was 0.755 with balanced supports (mean of three repeats) and 0.583 with labels permuted within sex and study (Fig. 5b). A pseudobulk logistic regression on normalized counts with genes selected within each training fold, the rebuilt pipeline of Marchi et al. ^47^, reached 0.819 on the same folds. The explanations of scPFN recovered the atlas genes higher in the disease with an average precision of 0.264 (matched genes, 0.092) and those of an independent pseudobulk analysis of the Mount Sinai brain bank, whose donors took no part in this analysis, with 0.201 (matched genes, 0.073, Fig. 5a). PTPRG ranked 2, behind the gene DPYD, consistent with the atlas analysis. With permuted labels DPYD ranked 2 and PTPRG 524, so the rank of DPYD does not by itself show disease specificity (Supplementary Note 2). With ROSMAP supports and no further training, scPFN classified the 490 Mount Sinai donors with an AUROC of 0.822, and its explanations of those donors again ranked DPYD and PTPRG first (Fig. 5c). Fitted on the same ROSMAP donors and applied unchanged, the pseudobulk pipeline reached an AUROC of 0.820 on these donors, level with scPFN (scPFN minus pipeline, 0.002, 95% CI −0.038 to 0.044, Supplementary Table 18).

Because every donor and nucleus was explained, the predictions and their explanations could be related to variables that never served as labels. In each of the six microglial and macrophage supertypes (Micro-PVM) of the atlas annotation, nuclei of CERAD 1 donors were predicted with larger margins toward the disease than those of CERAD 4 donors, and the Mount Sinai donors repeated this pattern (Fig. 5d). The fraction of a donor’s microglial nuclei called toward the disease rose with tangle density beyond the CERAD class (false discovery rate 0.00086, against 0.41 for amyloid load), and with the Braak stage, which grades the spread of tangles, in the Mount Sinai donors, whose records give the stage but not the density (*P* = 0.000081, Fig. 5e). In ROSMAP, the stage itself was not significant (*P* = 0.066; Supplementary Table 19). Among donors with CERAD 1–2 and Braak stage IV or higher, those with Alzheimer’s dementia carried more evidence for the disease than cognitively unimpaired donors in both brain banks (Fig. 5f, with supports of CERAD 1–2 versus 3–4), a difference that tangle density and Braak stage accounted for in ROSMAP. Evidence averaged over Hallmark and microglial state programs, in contrast, was not associated with APOE *ε*4 dosage, cognition or any co-pathology (Supplementary Note 2). For the drugs of the sci-Plex3 screen, the attributions of each drug’s cells recovered the 100 genes that changed most in held-out cells treated with the same drug at a tenth of the dose, against vehicle, with an average precision of 0.120 over the 12 drugs with a measurable response, against 0.0037 for random genes, 0.077 for a ranking by mean expression and 0.054 for exact deletion in Kumo-L trained on the prior (Fig. 5g). Hallmark pathways of the expected mechanisms were not significantly enriched (Supplementary Note 2). For CRISPR interference, deletion cannot credit a target that is already depleted. Replacing each gene by its value in the other classes instead recovered the targets with an average precision of 0.135, against 0.008 for deletion (Fig. 5h). The deletion effects of scPFN pointed instead to the downstream response, which they recovered with an average precision of 0.204 against 0.020 for random genes (Supplementary Note 2).

## Discussion

We have shown that cell-type classification models can be trained on synthetic data without exposure to real cells, genes or labels beyond summary statistics of four datasets, and that a gene-anonymous domain-specific prior can improve biology downstream performance of general-purpose PFNs. Single-cell foundation models have so far been improved mainly by pretraining on more real cells, a route with limits: its returns saturate ^48^, simple models match it ^15,17^, and adding donors improved supervised models more than adding cells ^6^. Where millions of labeled cells are available, however, larger supervised models still improved annotation across tissues ^6^.

Even though general-purpose PFNs are trained mostly on generic synthetic tables, they generalize to single-cell data. In human cell typing across studies, TabPFN-3.5, TabICLv2 and Kumo-L were each ahead of or level with nine of the ten single-cell foundation models with ten labeled cells per class.

A prior that describes single-cell experiments improved on the generic one in both of its uses. scPFN, trained on such a prior alone, matched the general-purpose PFNs after far fewer training tasks and was more accurate than them with one labeled cell per class. Fine-tuning carried this prior into two independently developed general-purpose PFNs, whereas the same number of updates on generic synthetic tables lowered the accuracy of Kumo-S.

A prior can describe biology at different levels of abstraction, from generic tables through simulated experiments to real expression profiles ^25^. scPrior describes how experiments are organized, with cell types that share gene programs, donors, studies and the noise of counting. The unfitted prior transferred, although simulators fitted to one atlas reproduced that atlas as closely or more closely, and calibrated technical noise did not help. Detail beyond the full configuration added at most 0.2 points on the cross-study tasks. Leaving out gene identity cost accuracy with one labeled cell per class on human data, where models pretrained on human atlases know which genes mark the cell types. In return, one model applies to any gene set and species. The level of abstraction that transferred was thus the organization of experiments, without the identity of genes and without the detail of one atlas. scPFN thereby extends prior fitted networks in biology from small regulatory systems and perturbation effects ^26–28^ to whole experiments, with donors, studies and tens of thousands of anonymous genes.

Because scPFN does not use gene identities, non-model organisms may be analyzed without assembling a new pretraining corpus. The same symmetry lets one sweep attribute a prediction to every gene of a cell in a fraction of a second, so gene-level attributions can accompany every prediction. Since nothing is fitted to the task, a patient cohort is analyzed by choosing labeled donors. In an Alzheimer’s disease cohort, scPFN read the raw counts of all genes and classified the donors of a second brain bank by adding them as queries. A pseudobulk classifier fitted to the cohort, at the price of normalization, gene selection and training, was more accurate within it but not in the second bank. Resolved to single nuclei, the predictions also followed each donor’s tangle burden beyond the plaque-based label, in line with known neuropathology: causal modeling in this cohort places a microglial state between amyloid and tau pathology ^49^. The evidence behind such a classifier can thus be checked against established biology wherever it is applied.

Logistic regression remained a strong baseline for cell typing: with ten or more labeled cells per class it came within a few percentage points of the best models. Every task here classifies query cells from a labeled support set, and regression and the discovery of new cell types lie outside this evaluation.

Benchmarks in dense computer vision rely on the hidden ground truth of the test set ^50,51^. A simulator of experiments can hold back exact labels, causal genes and donor effects in the same way. Released, versioned and shared like an atlas, such a simulator could serve to evaluate models.

## Methods

### Overview

This paper makes two main methodological contributions. scPrior simulates synthetic single-cell experiments and cuts each of them into classification tasks with a few labeled cells per class, query cells to classify and anonymous genes. scPFN is a lightweight network that has been trained end-to-end on these synthetic tasks. Given the labeled cells of a new task, it classifies the query cells from raw counts and without gene preselection, so applying it to a real dataset involves no training and only minimal data preprocessing. Extended Data Fig. 1 shows both.

In supervised learning, a classifier is fitted to one labeled dataset, and its parameters hold what it learned there. A prior fitted network is trained across prediction problems instead ^20,21^. Each training task is drawn from a prior *p* and consists of labeled support cells (*X*_*S*_, *y*_*S*_) and query cells, and the network *q*_*θ*_ learns to predict the label *y* of a query cell *x* from the support:

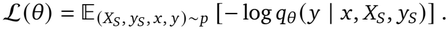

Minimizing this loss makes *q*_*θ*_ approximate the posterior predictive distribution of the label under the prior ^20^. For a new dataset, the labeled cells enter as the support and *θ* stays fixed, so the network reads from the support what a supervised classifier learns by training.

### scPFN prediction task and expression representations

An episode consists of a labeled support matrix 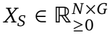, support labels *y*_*S*_ ∈ {1, …, *C*}^*N*^ and a query matrix 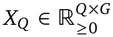. The same *G* gene coordinates occur in support and query, but the network receives neither persistent gene identifiers nor donor, study or simulator metadata. Class names are localized to the support classes. scPFN returns one logit for each query–class pair and class probabilities by softmax. Its parameters remain fixed during prediction, and support fitting constructs episode-specific statistics and learned support summaries. Query cells share this support state but do not attend to one another. The architecture is summarized in Fig. 4a, Extended Data Fig. 1d,e and Supplementary Table 26.

Count and processed-expression inputs use separate linear input projections and a shared nonlinear backbone. For count inputs, the delivered-panel depth is *d*_*i*_ = max (1, ∑_*g*_ *x*_*ig*_), the composition is *p*_*ig*_ = *x*_*ig*_ /*d*_*i*_, and the expression view is *l*_*ig*_ = log (1 + 10^4^ *p*_*ig*_). Processed inputs must already contain nonnegative log-normalized expression, and the supplied values are used as *l*_*ig*_ without another normalization or logarithm. For either mode, we compute support-wide gene means 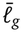, population standard deviations *s*_*g*_ and detection fractions, together with the corresponding statistics within each support class. We use *ϵ* = 10^−6^ and define the support-standardized view

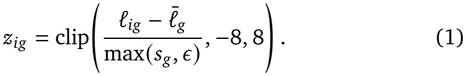

The support statistics also transform query rows. Training assigns count and processed modes in a 70:30 mixture, where processed training inputs are obtained by row-wise log-normalization over the complete delivered gene panel.

### scPrior: simulated experiments and training tasks

scPrior is a procedural simulator of single-cell RNA-sequencing experiments: it generates data from explicit sampling rules and is not fitted to a reference dataset. For each simulated dataset it first draws the design of an experiment (studies and batches, donors with their covariates, a hierarchy of cell types and the gene programs that distinguish them) and then samples cells from this design as counts, keeping the labels and latent variables of every cell (Extended Data Fig. 1a,b).

In a prior fitted network ^20^, the prior is the distribution over prediction problems on which the network is trained. Here it is scPrior, the distribution over simulated datasets together with the rules that cut each dataset into training tasks: the target, the split into support and query cells, the number of labeled cells per class, and a random subset and order of anonymous genes (Extended Data Fig. 1c). Training used two configurations of scPrior, the base and the full configuration.

A configuration specifies a distribution over gene abundance, cell populations, donor attributes and observation processes. We describe the full configuration below. The base configuration has gene programs with the three class-signal mechanisms, donors with covariates and an aging walk, study, batch and donor shifts, the library-size hierarchy and gamma–Poisson counts. The full configuration adds the cell-type hierarchy, hidden subtypes, shared programs with donor-varying usage and donor composition, and strengthens the aging walk. Technical observation effects were not part of either configuration. Optional software capabilities are distinguished in Supplementary Table 25.

Within an experiment, scPrior draws gene abundances from a lognormal body with a sparse high-abundance component and generates class signal by three mechanisms, allocated 2:1:1 across simulated datasets: distributed mean programs along a cell-type hierarchy, intermittently expressed markers superimposed on stable programs, and signed covariance programs that carry class information only in gene–gene relations. Hidden subtypes, optional trajectories and class-by-study and class-by-donor interactions add structure within cell types, and shared sparse programs vary their usage between donors. Donor metadata, including age and sex, are drawn from a vine copula and act through sparse anonymous gene directions, and aging follows a clipped stochastic walk in normalized log-count space ^52^. Profiles combine these effects with study, batch and donor shifts. Library size follows a log-additive study–batch–donor–cell hierarchy, and counts are drawn from a gamma–Poisson model whose overdispersion decreases with expression. Formulas, parameter distributions and the software interfaces are given in the Supplementary Methods and Supplementary Table 24.

### Calibration

We used summary statistics of real datasets to set the ranges of scPrior’s scalar parameters and distributions. The ranges of the full configuration were selected to cover summaries from ROSMAP, ZEBRA, PBMC CITE-seq and kidney. These summaries concern depth, dispersion, donor variation, abundance concentration, marker structure and separability, but no expression means or gene identities. The base configuration was calibrated to aggregate moments of ROSMAP count data and has its own parameter ranges and population definitions, which are part of the code release. The same four datasets also served to choose between model variants and are therefore reported apart from the benchmark.

### Simulator comparison and prior mismatch

We compared established simulators regarding their suitability to supply the trained prior. Ten requirements were derived from the content of scPFN’s prior:

R1 reference-free generation,

R2 a per-dataset hyper-prior,

R3 a cell-type hierarchy with hidden subtypes and trajectories,

R4 three class-signal mechanisms,

R5 shared programs with donor-varying usage,

R6 donors with covariates, aging and composition,

R7 study, batch and donor nuisance,

R8 gamma–Poisson counts with mean-dependent dispersion,

R9 labels for four task families,

R10 training-scale throughput.

Because the list follows from scPFN’s prior, it measures whether a simulator could replace scPrior as this prior, not general simulator quality. Each requirement was scored as native, partial or absent for Splat and splatPop (splatter 1.34.0), scDesign3 (1.8.0), SymSim and SERGIO ^31–35^. Throughput was timed for one dataset of 16,384 cells and 8,192 genes on one pinned CPU core with a single thread, as the median of three repeats and with a two-hour cap. Capped tools were extrapolated from smaller runs. The rate with eight workers comes from a stream of one million cells, and the consumption of training from its log. These measurements, streams of ten million cells, the scaling with cells and genes and the other simulators with 16 cores are described in the Supplementary Methods.

Atlas plausibility compared simulated datasets with five held-out CELLxGENE atlases. For each atlas, ten datasets of 2,048 genes were generated per simulator mode (1,200 genes for SERGIO): the full and the base configuration of scPrior, each competitor at its default settings, and Splat and scDesign3 fitted to one atlas. Cells were described by 261 summaries that do not depend on gene identity, standardized and projected onto 50 principal components fitted once on the pooled atlas cells. On this map we computed *k*-nearest-neighbor precision and recall, the area under the receiver operating characteristic curve of a two-sample classifier (C2ST AUROC), and Kolmogorov–Smirnov statistics for library size, detection rate, mean–variance and mean–detection relations, cell–cell correlation and the eigenvalue spectrum. Two anchors give reference levels for each statistic: two random halves of the same atlas (the ceiling) and a Poisson resample of the atlas’s mean profile (the floor).

The package’s technical observation effects (ambient RNA, doublets, logistic dropout, 5′ and length bias, FFPE decay, batch and plate gene scale, expression jitter and panel masks) were calibrated on ten further atlases, the noise-calibration atlases (six 10x 3′, two 5′ and two Flex datasets, see Supplementary Methods). The held-out atlases share two datasets and the noise-calibration atlases three with evaluation tasks, as their support or query cells (Supplementary Table 8). These atlases entered only as aggregate statistics, in the plausibility maps and in calibrating the technical-noise stack of Extended Data Fig. 2c, and the scPFN model evaluated in the main analyses was trained without them.

### Architecture

Genes arrive without identifiers, in varying number and order, so the network holds no gene-specific parameters. It compares each query cell with summaries of each class gene by gene and pools these comparisons with functions that ignore gene order (Extended Data Fig. 1d). A gene–gene operator adds joint information about genes, estimated from the support cells (Extended Data Fig. 1e).

scPFN reads each cell as a set of anonymous genes. A shared network encodes every cell–gene pair of the support set together with support-wide and class-specific gene statistics, and symmetric reductions over genes (mean, root mean square, maximum and log-mean-exp) give one vector per support cell, so that the model accepts any number and order of genes ^53^. Learned queries pool the support cells of each class into up to four class summaries that keep the correspondence between genes. For every query cell, class, summary and gene, a relation network compares the query’s value with the summary’s, and the same symmetric reduction over genes turns these relations into one token per class summary. Eight learned program tokens attend to these tokens and pass through two transformer layers ^54^, and pooled program tokens give one logit per class. The backbone has 11,925,345 parameters.

The gene–gene operator adds joint gene information without gene identities. From the support cells alone, without gradients, it fits a pooled within-class covariance as a diagonal plus a low-rank part of at most 32 components. For each query cell and class it passes the whitened difference of every gene to the relation network and three scalars derived from the Mahalanobis distance, centered across classes, to the classifier. Both paths are gated to zero for classes with a single labeled cell and initialized at zero, so training starts from the predictions of the model without the operator. The two paths add 404,544 parameters (12,329,889 in total).

### Training

The trainer receives simulated datasets of eight donors, eight cell types and 256 cells per donor and type, with 8,192 genes. Each dataset is reused for 32 training tasks with separately sampled targets (cell type, binary or four-category donor metadata, donor identity), cells, gene panels of 2,048, 4,096 or 8,192 genes, gene orders and label permutations. Support budgets range from 1 to 100 labeled cells per class, and queries contain 100 cells per class. The reference model was trained on 320,000 tasks from 10,000 datasets of the base configuration and then on 64,000 tasks from 2,000 datasets of the full configuration, at the start of which the operator was added: 96,000 optimizer steps in total, in which 276,828 tasks contributed non-zero loss. The objective is the query cross-entropy, optimized with AdamW ^55^ in bfloat16 on one NVIDIA H100 GPU, and the endpoint was the declared training milestone, not a checkpoint selected on real data. Distributions, schedules and optimizer settings are given in the Supplementary Methods and Supplementary Table 27.

Three further scPFN variants share the parent at update 80,000, the seeds, the optimizer and the number of updates: one continued in the full configuration without the gene–gene operator, one used the diagonal operator, and the control continued in the base configuration without the operator. The comparison between the variant without the operator and the control therefore fixes architecture, parent, seeds, optimizer and updates, but changes four aspects of task construction in addition to the simulator content. In the full configuration, cell-type query classes follow their natural frequencies, cells with fewer than 20 counts are redrawn, donor composition is Dirichlet-distributed, and there is no early-prior easing, which the control applied to 1,010 of its 2,000 continuation datasets.

### Fine-tuning of general-purpose PFNs

We initialized TabICL and the small and large Kumo Tabular models from their released weights ^23,24^. The three fine-tuning arms consumed the same stream of scPrior tasks and generic replay tables. Replay tables are generic synthetic tables, drawn from TabICL’s mixed prior of structural causal models, that were mixed into every update so that the models kept training on generic tables alongside the scPrior tasks (Supplementary Methods). Each of 2,500 updates contained 16 scPrior tasks and four generic tables: 40,000 scPrior tasks and 10,000 replay tasks. Tasks from scPrior retained the simulator’s target construction, used 1, 10 or 100 support cells per class in exact thirds over consecutive triples of tasks, and used 32 query cells per class. Task families followed the final curriculum probabilities (60% binary metadata, 20% categorical metadata, 15% cell type and 5% donor identity), with no more than eight classes.

The generic-only Kumo control replaced the 16 cellular slots with generic tables and retained four replay slots, but its row and column counts were not matched to the scPrior stream. Two further Kumo-S arms used a learnable-only stream (cell type and donor identity, no other metadata tasks) and a difficulty-matched stream. All Kumo-S arms were evaluated after 625 and 2,500 updates, on the 24 cross-study tasks marked in Supplementary Table 3. Retention of generic ability was measured on 21 TabArena tasks (15 binary and 6 multiclass) for the released and fine-tuned checkpoints ^44^.

### Benchmark

Every task provides at most 1,000 query cells drawn at natural class frequencies (Supplementary Table 2). The cross-study suite comprises 72 human cell-typing tasks in 19 tissue groups whose query and support come from different CELLxGENE collections (59 query collections from Census LTS 2025-11-08 and a Discover snapshot of 8 October 2026) ^1^. We used the standardized Cell Ontology terms deposited in CELLxGENE as cell-type labels, as released in Census LTS 2025-11-08 or, for datasets not in that release, in the Discover snapshot. To account for differences in annotation granularity across studies, cell-type labels were mapped to common classes using the Cell Ontology (release 2026-03-26, *is_a* relations, without the three most general terms) ^56^ according to a predefined rule. Each label maps to its nearest ancestor, or to itself, among the terms that label cells in both the support and the query collection. Cells without such a term were excluded. All tasks were scored with 1 and 10 labeled cells per class and 43 tasks with enough cells also with 100, each with five random draws of the labeled cells (support draws). The post-cutoff tasks are 9 tasks whose query collections were published after every foundation model’s corpus cutoff, and the new-donor tasks are 6 tasks on new donors of the Sound Life cohort. The species suite contains 37 cell-typing tasks in 12 species, including Arabidopsis, fly, worm, zebrafish, mouse lemur, planarian and the sea anemone *Nematostella vectensis*. It groups tasks into vertebrate, invertebrate or plant, cross-species (support and query from different species) and unseen-by-all tasks, whose species no evaluated foundation model was trained on. scPFN, general-purpose PFNs and classical models read each species’ own genes, whereas foundation models used their native gene vocabulary or protein embeddings, or one-to-one orthologs when these covered at least half of the genes. The species tasks use the same rule with the ontology that annotates each atlas, the Cell Ontology for CELLxGENE collections and the mouse lemur atlas ^57^, the Plant Ontology for Arabidopsis ^58,59^, the fly anatomy ontology for the Fly Cell Atlas ^60^ and the zebrafish anatomy ontology for Zebrahub ^61^. Atlases annotated without an ontology keep their own labels, which are the Daniocell tissues ^62,63^, the CeNGEN neuron classes ^64^ matched by name across worm studies ^65,66^ and the cell partitions of *Nematostella* ^67,68^. Planarian labels ^69,70^ are grouped into broad classes by a fixed keyword table, and the clusters of the 24-hpf zebrafish atlas ^71^ are assigned by a fixed table to the Daniocell tissue that Daniocell’s own annotation gives the same cell type (Supplementary Table 6). Clusters the table does not name are left out. The fourth suite contains 160 task records from 24 base tasks in five families beyond cell type: donor phenotype (Alzheimer’s disease neuropathology in SEA-AD ^72^, COVID-19, systemic lupus erythematosus, heart failure, type 2 diabetes and chronic obstructive pulmonary disease), age group, sex with all sex-chromosome genes masked, perturbation identity (CRISPR interference targets with the target gene masked ^73^ and drug identity across plates ^74^) and zebrafish developmental stage. Donor-level families used 2, 4 or 8 donors per class (age group 2 or 4) and donor-level AUROC of the mean predicted probability, and perturbation used 1 or 10 and stage 1, 10 or 100 cells per class and balanced accuracy. The core panels, PBMC with 8 and 20 classes ^75^ and human cortex development and held-out studies with 4 classes ^76^, were evaluated with 20 support draws. Kidney cell typing and donor sex were evaluated with donor hold-out ^77^. These development panels are reported apart from the benchmark (see ‘Calibration’). Task lists, collection and dataset identifiers, and accession numbers are given in the Supplementary Tables and under Data availability.

### Inputs, comparators and installation checks

All models received the same support and query cells. Expression was log-normalized to 10,000 counts per cell over the genes measured in both arms, and gene selection used the support only. scPFN read all genes (primary view, with 2,000 and 8,192 highly variable genes as secondary views), general-purpose PFNs read 2,000 highly variable genes, and foundation models embedded cells through their published input route with frozen weights. One rule classified the embeddings of every foundation model: with one labeled cell per class, a query cell received the class whose mean support embedding was nearest by cosine similarity, and with 10 or 100, a logistic regression (L2 penalty, *C* = 1) was fitted to embeddings standardized with the support cells. Comparators were ten single-cell foundation models (Geneformer V1 and V2, scGPT, UCE, TranscriptFormer Metazoa and Sapiens, SCimilarity, scConcept with 30 and 170 million parameters, and scPRINT-2) ^7–14^, general-purpose PFNs (TabPFN-3.5, TabPFN-Wide, TabICLv2 and Kumo S, M and L) ^22–24,39^, GeneICL, a PFN for bulk transcriptomes ^25^, the two general-purpose PFNs after fine-tuning on scPrior, and classical baselines (logistic regression, *k*-nearest neighbors, CellTypist, SingleR, scTOP, low-rank linear discriminant analysis, Seurat label transfer and scANVI) ^78–80^. Each foundation-model installation was checked against published reference results where these exist. All passed except SCimilarity, which missed the numerical tolerance (Supplementary Table 1). UCE’s input format admits at most 255 chromosome groups per cell, and a separate rule let it embed species with more scaffolds, such as *Nematostella*, with every gene for which it has a protein embedding.

### Pretraining exposure

For every suite, task, support or query arm and foundation model, we recorded whether the cells were in the model’s pretraining corpus: verified (dataset in the corpus manifest), study-level (same study), likely, unknown, or impossible (published after the corpus cutoff, or a species outside the corpus). Results on query cells coded verified or study-level are shown in gray, and a value averaged over tasks is gray if any of its tasks was seen. For the cortex held-out panel, studies in the Geneformer V2 corpus supply 92.6 % of query cells, and studies verified in the TranscriptFormer and scConcept corpora 69.7 %, and these values are gray.

### Statistics

The unit of analysis is the task, which is defined by a prediction target and by the collections or donors that supply its labeled support cells and its query cells. For each task and number of labeled cells per class, the balanced accuracy of a model on the query cells (the mean of the per-class recalls, in percent, or the donor AUROC for donor-level tasks) is averaged over the five support draws. The accuracy of a model on a suite is the mean of these task values over the tasks that the model completed, and a missing result never counts as zero. Each comparison is a paired difference. The task values of two models are subtracted on the tasks that both completed, and the differences are averaged over the tasks, in percentage points. Ninety-five percent intervals come from a cluster bootstrap that resamples query collections (*B* = 10,000, fixed seeds), and intervals reflect variation across tasks, query collections and support draws. Each model was trained once. The primary endpoint of the prior comparison is the mean over the support budgets that are available for a task, because not every task has enough cells or donors for the largest budget. Supplementary Table 9 lists this mean as “available budgets”, and per-budget estimates are reported throughout. We call a model ahead of another when the 95% interval of the difference lies above zero, behind when it lies below zero and level when it includes zero. This corresponds to a two-sided test at the 5% level for each comparison, without adjustment for the number of comparisons. Two models are equivalent when the 90% interval lies within ±2 percentage points. Core panels and the dedicated studies (see ‘Dedicated studies’) use *t*-intervals over support draws, and TabArena a bootstrap over tasks.

### Further analyses of the benchmark results

Three analyses used the per-task results of the benchmark without new model runs, with the estimator above (cluster bootstrap over query collections, *B* = 10,000). The prior envelope compared, for every suite and support budget (beyond cell type: family and level), and also for the development panels and the Alzheimer’s cohort, the best model trained on the prior (scPFN, or TabICLv2 or Kumo-L after fine-tuning) with the best other model on the tasks both completed. A model entered a comparison when it had completed at least 95% of its tasks, and foundation models that had seen query cells were either kept or set aside. The comparison of gene sets and of variants for wide tables set TabPFN-3.5 on 2,000 highly variable genes against the same model on all genes and on all variable genes, and against TabPFN-Wide and GeneICL on all genes, as run in the benchmark (Supplementary Methods). For the comparison of gene sets, every general-purpose PFN was run on the 2,000 and the 8,192 most variable genes of the support and on all genes of 12 cross-study tasks, with five support draws and 10 and 100 labeled cells per class, and scPFN was read from its benchmark runs on the same tasks and draws. The gains of TabICLv2 and Kumo-L from fine-tuning were computed on the cross-study tasks with the same estimator from the per-task results of the benchmark.

Logistic regression (L2 penalty with *C* = 1, on log-normalized values standardized with the support mean and standard deviation) was scored on 2,000 highly variable genes in the benchmark. For a comparison on the input of scPFN, the same scorer was applied to all genes of every cross-study and species task. Models were compared with logistic regression on the tasks both completed. The analysis of how accuracy and calibration change with the number of labeled cells (Supplementary Table 15) is described in the Supplementary Methods.

### Negative controls and gene anonymity

On every cross-study task and budget, support labels were permuted, gene identities were scrambled consistently across support and query, and foundation models were also evaluated with randomly initialized weights. Gene scrambling tests the claim that scPFN carries no gene identity: its predictions should not change, whereas models that rely on gene vocabularies should degrade.

### Query-gene deletion and attribution validation

For a query cell and fixed support set, the deletion effect of a gene is the change in the margin between the two initially highest-scoring classes when only that query gene is set to zero, with support summaries and the fitted operator held fixed. A gene that is not detected therefore has no deletion effect, and information carried by absence is not measured. DS-LOO obtains all single-gene effects of a cell in one sweep by updating the gene-pooled summaries for each gene’s removal and propagating the change through a first-order expansion of the prediction head, with corrections for read depth and the detected-gene fraction.

Explanations were compared on 12 tasks with known causal genes: interferon-stimulated genes (MSigDB hallmark interferon-alpha response) in interferon-*β*-stimulated monocytes and CD4 T cells ^81^, sex-chromosome genes in sex prediction without masking, and CRISPR interference targets ^73^, together with cross-study and species cell-typing tasks. For scPFN, DS-LOO was compared with integrated gradients with 64 steps ^82^, gradient times input and exact deletion. TabPFN-3.5 and Kumo-L after fine-tuning were explained by exact query-gene deletion, KernelSHAP ^83^ and permutation importance, and foundation models by in silico deletion of the task’s genes. Logistic-regression coefficients times expression and a differential-expression ranking computed on the support cells served as references. We measured faithfulness as the per-cell Spearman correlation with the model’s own exact deletion, deletion curves (fraction of cells whose prediction flips after removing the top *k* genes, *k* = 1–50), the average precision of known genes against their prevalence, stability across support draws, and the median time per explained cell. Foundation-model deletion times were extrapolated from at most eight cells per class on a shared GPU.

### Compute, calibration and robustness

Compute is reported as the median time per cross-study task with ten labeled cells per class, as run in the evaluation. Calibration was summarized by the expected calibration error over 15 bins and the negative log-likelihood. Robustness to technical artifacts was tested by thinning counts and adding ambient RNA to real queries. The effect of technical noise in the prior on robustness was tested by fine-tuning Kumo-S with ambient-RNA or doublet effects and by further training of scPFN with the complete calibrated technical stack against an otherwise identical stream without it.

### Dedicated studies

A pilot on interferon-*β*-stimulated PBMCs ^81^ separated stimulated from control cells with donor-disjoint support and query. Because condition and capture run are confounded, the pilot is reported descriptively. Exposure was tested within model families (TranscriptFormer Metazoa against Sapiens, Geneformer V2 against V1, scConcept 170M against 30M), on tasks unseen by every model, and by comparing the same donors profiled with 3′ chemistry (in several pretraining corpora) and 5′ chemistry (in none) ^75^.

### Application to Alzheimer’s disease neuropathology

We evaluated donor-level prediction of Alzheimer’s disease neuropathology in single-nucleus RNA-seq of the Religious Orders Study and Rush Memory and Aging Project (ROSMAP) ^45^, using a corrected atlas with CellBender-denoised read counts and donors from three studies: multiome profiles of the superior temporal gyrus ^84^, the profiles of Green et al. and Fujita et al. ^49,85^ and those of Mathys et al. ^86^. The endpoints were CERAD 1–2 versus 3–4, CERAD 1 versus 4 and Braak V–VI versus 0–II, and the cell types were microglia, oligodendrocytes and L2/3 intratelencephalic neurons, with the same 20 nuclei per donor and cell type in every task. Ten seeded splits per endpoint matched cases and controls within sex on study and age bin and drew, within each split, donor-disjoint queries and nested supports of 2, 4 and 8 donors per class and a large support of 40 (Braak, 34, and CERAD 1 versus 4 also 112, see Supplementary Methods). The models were scPFN and its variant trained in the base configuration alone; TabICLv2 and Kumo-L, each as released and after fine-tuning on scPrior; TabPFN-3.5, which was not run on the tasks beyond cell type, on 2,000 highly variable genes; the ten single-cell foundation models; logistic regression and *k*-nearest neighbors. Input views, scoring routes and the donor AUROC were those of the donor-phenotype tasks of the benchmark, unchanged. Support labels permuted between donors within sex, with 8 donors per class, served as a null, and a donor-level logistic regression on age and study tested the matching. Intervals come from 10,000 bootstrap replicates that resample query donors within strata of sex, study, age bin and CERAD class and resample the ten splits (Supplementary Methods). Geneformer V2’s pretraining corpus includes one of the three studies ^86^, so its values are marked as seen. No ROSMAP cell, gene identity or label entered training. Aggregate moments of its count data (library size, detection and dispersion) were among the statistics that set parameter ranges in both configurations of scPrior, and results on the cohort were consulted when model variants were chosen. For this reason it was run separately from the benchmark, through the same routes.

### Biological recovery of explanations

For the ROSMAP benchmark cases of CERAD 1 versus 4, the one-sweep attribution explained the first five nuclei of every query donor with the support and the fitted operator fixed, and the effects were averaged per donor. A gene’s score was the mean of the donor averages over the two classes, oriented toward CERAD 1, so that a positive score marks a gene whose presence moves nuclei toward definite Alzheimer’s disease. The cohort-scale analysis used every ROSMAP donor with recorded sex and age and at least 30 nuclei of the cell type in one cortical sample (prefrontal, medial frontal, superior temporal or other cortex, in this order, with nuclei measured on all genes), without case–control matching. Five-fold cross-fitting, stratified by class, sex, study and age bin, predicted and explained every donor once per repeat (three repeats for microglia with balanced supports of CERAD 1 versus 4, one otherwise). Supports held five nuclei of each training donor, either of a subset balanced between the classes or of all training donors. Query donors were scored on 20 nuclei and explained on ten (five outside microglia). scPFN read the raw counts of all genes, without gene selection. Supports with labels permuted within sex and study provided a null. Endpoints were CERAD 1 versus 4, CERAD 1–2 versus 3–4 and the clinicopathological contrast of Marchi et al. ^47^: clinical Alzheimer’s dementia with Braak stage IV or higher and CERAD 1–2 against no cognitive impairment with Braak stage III or lower and CERAD 3–4. ROSMAP donors were the ROS/MAP participants and Mount Sinai donors those of the Mount Sinai brain bank ^46^, by the donor source of the atlas release. Other Rush and NIMH HBCC donors were not used. Donors of the Mount Sinai brain bank in the same atlas never entered a ROSMAP support or query. They served as an independent reference and as queries for ROSMAP supports, with the clinical dementia rating in place of the clinical diagnosis.

References were the differential expression of the atlas analysis (pseudobulk PyDESeq2 with study, age, sex and nucleus number as covariates, at adjusted *P* < 0.05) ^46^ and a pseudobulk PyDESeq2 analysis of the Mount Sinai donors with sex, age and the logarithm of the nucleus number as covariates. Recovery was the average precision of the reference’s genes that were higher in Alzheimer’s disease, ranked by the attribution score, and of those that were lower, ranked by its negative, over the genes detected in at least 1% of the cell type’s nuclei. It was compared with a null that permuted the reference labels within bins of detection, mean expression and coefficient of variation (5 × 5 × 5), with the label-permuted supports and with the class-mean difference of log-normalized expression in the support as a model-free ranking. Pathways were tested by preranked gene-set enrichment with the MSigDB Hallmark sets (10 to 500 genes, 1,000 permutations), as in the atlas analysis. The pipeline of Marchi et al. was rebuilt from its description: pseudobulk counts per million of microglia and astrocytes, log-transformed; highly variable genes selected in each of five inner folds of the training donors and kept if selected in all five; and L1-regularized logistic regression on standardized features, applied to the held-out fold. For the Mount Sinai donors, it was fitted on the ROSMAP donors of scPFN’s support and applied unchanged, and its AUROC difference to scPFN on the same donors was estimated with a class-stratified donor bootstrap (2,000 resamples). The association of the predictions for single nuclei with pathology was tested by regressing the fraction of a donor’s scored nuclei with a positive margin on tangle density and on amyloid load, with class, sex, age and study as covariates. Because Mount Sinai lacked tangle-density measurements, we selected Braak stage as the available measure of tangle pathology before examining the Mount Sinai association. Hypotheses on donor- and cell-resolved evidence, their variables and tests were specified before any association was computed (Supplementary Methods).

Perturbation explanations used the perturbation tasks of the benchmark with ten labeled cells per class and three support draws. For sci-Plex3, the margin of each drug against the most likely other drug was explained on all query cells. References were pseudobulk PyDESeq2 analyses of held-out cells of the same drug at 1 µM (and 100 nM) against vehicle-treated cells of the same line after 24 h, with culture wells as replicates, and a drug counted as active when at least ten genes reached adjusted *P* < 0.05, fixed before any attribution was read. For the CRISPR-interference screens ^73^, the margin between the predicted and the runner-up class was explained. References were one-versus-rest pseudobulk analyses of held-out cells of each target, without the targets themselves. In the knock-in variant of the sweep, each gene of a query cell was replaced by the depth-scaled mean of the support cells of the other classes instead of zero, with the depth and detection corrections recomputed for the replaced value. Kumo-L after fine-tuning was explained by exact deletion of the expressed genes among its 2,000 input genes, and the mean expression of a gene and a Wilcoxon test on the support cells served as rankings without a model.

## Data availability

All evaluation data are public and were acquired externally. ROSMAP data are available as described in the accompanying manuscript ^46^. The cross-study, post-cutoff and new-donor tasks, part of the species tasks and the tasks beyond cell type use CELLxGENE Census LTS 2025-11-08 and Discover collections ^1^, and every task’s collection, dataset and version identifiers are listed in the Supplementary Tables. Further sources are the PBMC CITE-seq reference (GEO GSE164378) ^75^, the ZEBRA human cortex atlas ^76^, healthy human kidney (GEO GSE202109) ^77^, interferon-*β*-stimulated PBMCs (GEO GSE96583) ^81^, genome-scale CRISPR interference screens (figshare 20029387) ^73^, sci-Plex3 (GEO GSE139944) ^74^, SEA-AD ^72^, and the non-CELLxGENE species datasets referenced in the Supplementary Tables. ROSMAP data are available under controlled access from the AD Knowledge Portal ^45^. Generic-table retention used 21 OpenML tasks of TabArena ^44^. The evaluation export with case-level results, aggregated tables, figure source data and provenance records is available as Source Data and will be deposited in a public archive.

## Code availability

scPrior, scPFN and the evaluation code are released under an open-source license on GitHub as https://github.com/gigcell/scpfn and https://github.com/gigcell/scpfn-resources. Model weights are shared and available through links in the code README. Third-party models were used under their licenses, and TabPFN-3.5 results are for non-commercial research use only. Code and model weights will be archived on Zenodo upon acceptance of the manuscript.

## Acknowledgements

The authors acknowledge HPC resources support with hardware funded by the DFG within project 469073465. P.F. acknowledges funding from the Helmholtz Association through its Initiative and Networking Fund under the project QuWIRK (KA-QUS-07), from the German Federal Ministry of Education and Research (BMBF) under the project ACT_PDA (031L0317A) and from the Michael J. Fox Foundation for Parkinson’s Research (MJFF) under the project RNA Research in the PPMI Cohort and Beyond (MJFF-021418). M.P. thanks G. Steidl for supporting the work within her DFG project in the RTG BIOQIC (GRK2260/289347353). M.F. acknowledges funding through the projects RNA Research in the PPMI Cohort and Beyond (MJFF-021418), Advancing Diagnostics for Parkinson’s Disease Progression (MJFF-028018), and MOMA-PD (ASAP-027071, ADB Project ID: 331). This research was funded in part by Aligning Science Across Parkinson’s (ASAP-027071) through the Michael J. Fox Foundation for Parkinson’s Research (MJFF). For the purpose of open access, the author has applied a CC BY public copyright license to all Author Accepted Manuscripts arising from this submission. The authors thank F. Grandke for discussions and input on the cell-typing tasks.

---

**Extended Data Fig. 1.**
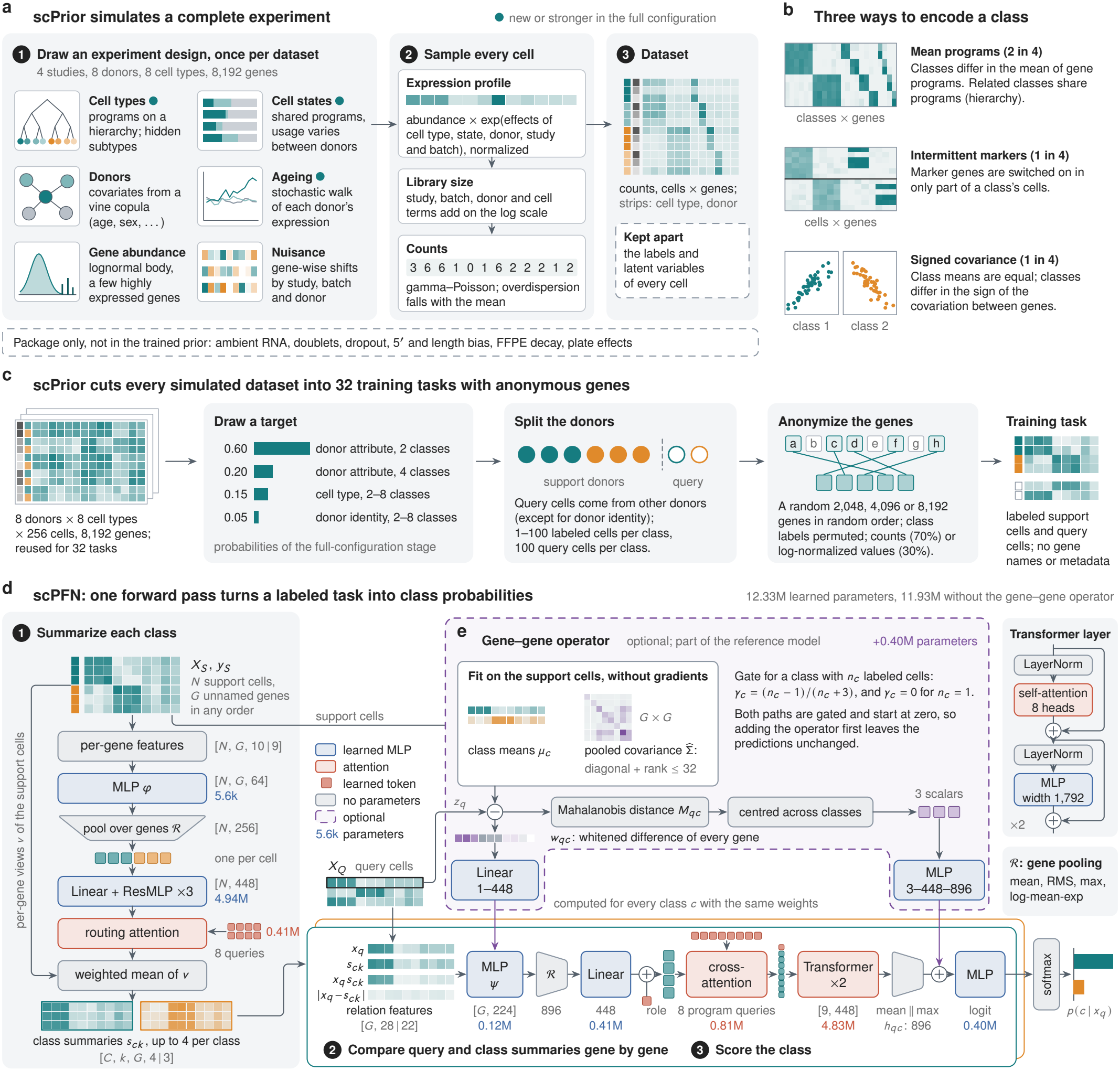
scPrior and scPFN. Schematic with toy values. Parameters are in the Supplementary Methods. **a**, scPrior draws an experiment design once per dataset (1), samples every cell from it (2) and returns counts, with the labels and latent variables of every cell kept apart (3). Dots, new or stronger than in the base configuration. **b**, The three mechanisms that encode a class, allocated 2:1:1 across simulated datasets. **c**, Task construction. Each simulated dataset is reused for 32 training tasks. **d**, scPFN. (1) A shared network (*φ*) and a pooling over genes (ℛ) embed each support cell. Learned queries weight the cells of a class, and weighted means of their per-gene views *v* are the class summaries. (2) Relation features of every gene pass through a shared network (*ψ*) and the same pooling, giving one token per summary. (3) Learned program queries read these tokens, and two transformer layers, pooling and a classifier give one logit per class. Stages 2 and 3 use the same weights for every class. Brackets give output shapes and colored numbers learned parameters (*N* support cells, *G* genes, *C* classes, *k* summaries per class; a | b, count or log-normalized input). The network has 12,329,889 parameters, 11,925,345 without the operator. **e**, The gene–gene operator, optional and part of the reference model, is fitted to the support cells without gradients and enters the network through two learned paths. RMS, root mean square; MLP, multilayer perceptron.

**Extended Data Fig. 2.**
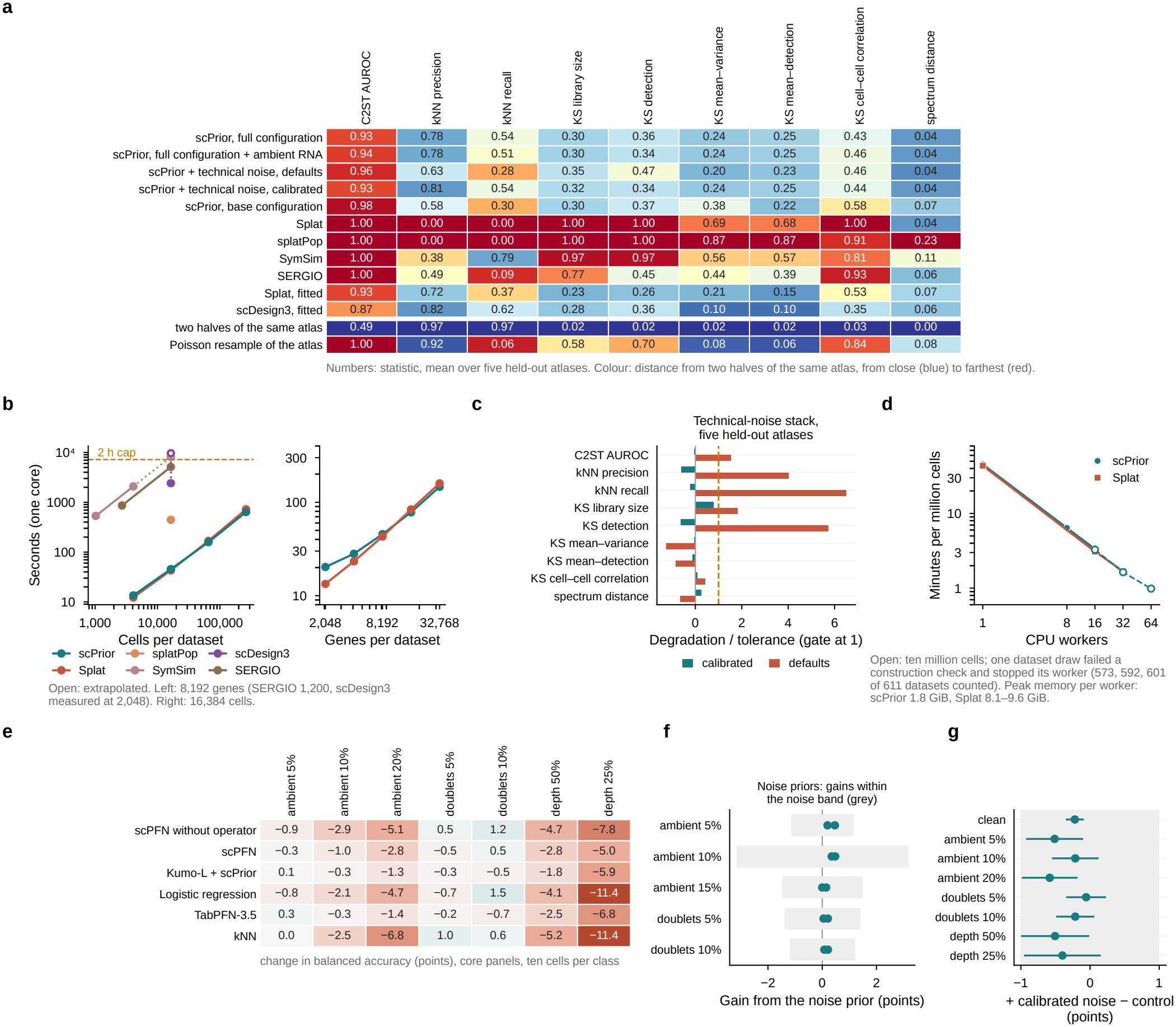
The prior in detail and technical artifacts. **a**, Nine plausibility statistics for every simulator setting against five held-out atlases (means over atlases, 2,048 genes, SERGIO 1,200). Numbers give the statistic, and color gives its distance from two halves of the same atlas, from close (blue) to the farthest simulator (red). The bottom rows show two halves of one atlas and a Poisson resample of it. **b**, Seconds to generate one dataset on one core against its number of cells (left, at 8,192 genes) and against its number of genes (right, at 16,384 cells, for scPrior and Splat). Open symbols are extrapolated from smaller runs (for scDesign3 from 2,048 to 8,192 genes, a lower bound), and the dashed line marks the 2-h cap. **c**, The package’s technical-noise stack calibrated on ten further atlases or left at its defaults. Bars give the change in each statistic on the five held-out atlases relative to scPrior without technical noise, divided by the tolerance derived from two halves of the same atlas, and bars beyond the dashed line fail. **d**, Minutes to stream one million cells (62 simulated datasets of 16,384 cells and 8,192 genes) with 1, 8 or 16 single-thread CPU workers for scPrior (three repeats) and with 1, 16 or 32 for Splat (filled symbols). Open symbols show streams of ten million cells with 16, 32 and 64 workers, as minutes per million cells generated. In each of them the same dataset draw failed a construction check and stopped its worker, whose datasets are not counted. The note below the panel gives the peak memory per worker. **e**, Change in balanced accuracy on the core panels with ten labeled cells per class when query cells receive ambient RNA, doublets or fewer reads. **f**, Training with ambient-RNA or doublet noise added to the prior. Gains in two training arms (points) are shown against the noise band of the comparison (gray), and no setting transfers. **g**, scPFN finished on scPrior with the calibrated technical-noise stack minus the same model without it, on clean and perturbed core panels (means and 95% intervals over panels, budgets and draws). The gray band marks ±1 point.

**Extended Data Fig. 3.**
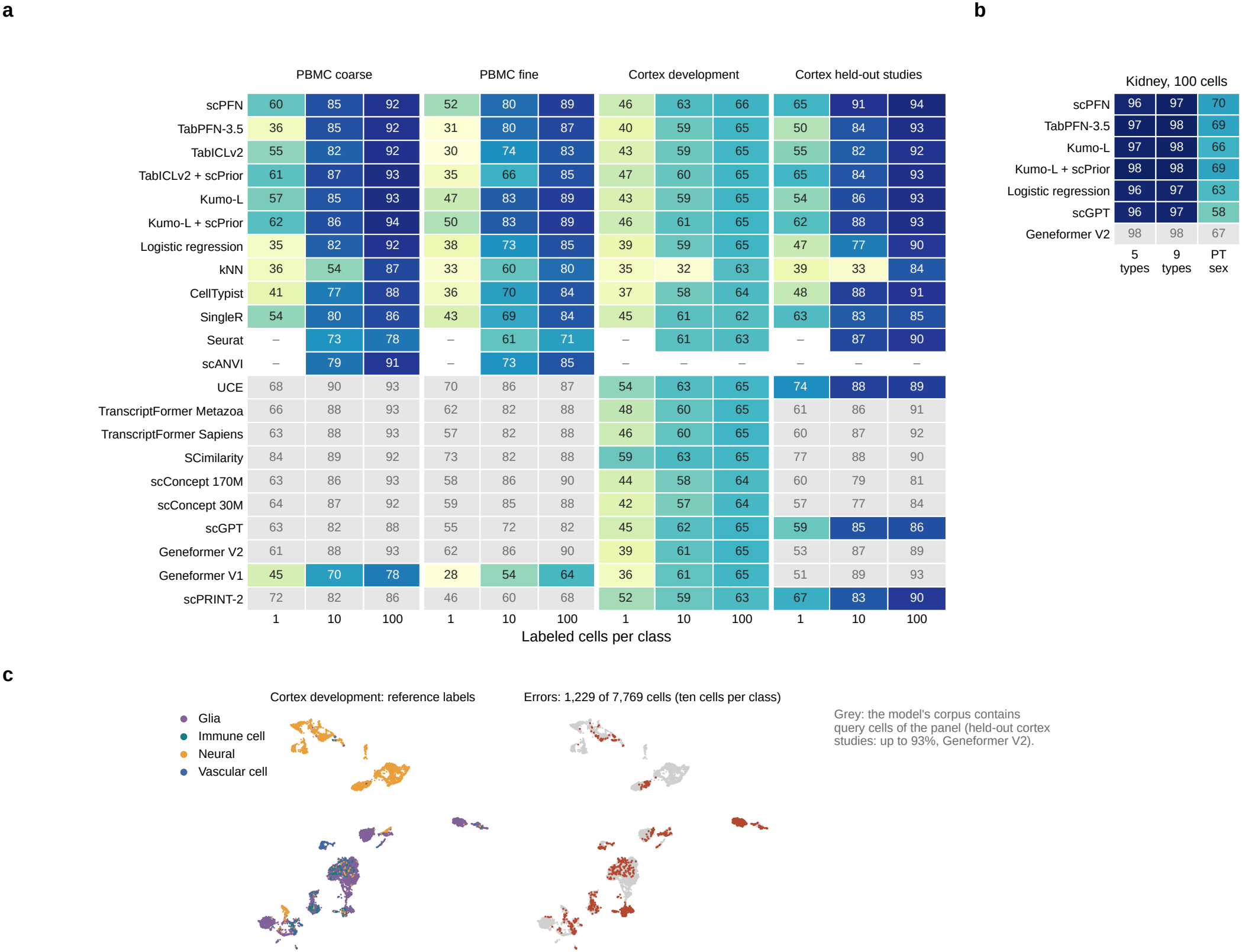
Core panels and kidney. **a**, Mean balanced accuracy over 20 support draws on the four core panels (PBMCs with coarse and fine labels, human cortex development and held-out studies) per model and budget. These panels served to set parameter ranges of the prior and to choose between model variants. **b**, Kidney panel with 100 labeled cells per class (five and nine cell types, proximal-tubule cells by donor sex) for the models that were run on it. **c**, Cortex development query cells with ten labeled cells per class, colored by reference label and by prediction error. Gray marks a model whose pretraining corpus contains query cells of the panel. For the held-out cortex studies the overlap reaches 92.6% (Geneformer V2), which makes confounding very likely.

**Extended Data Fig. 4.**
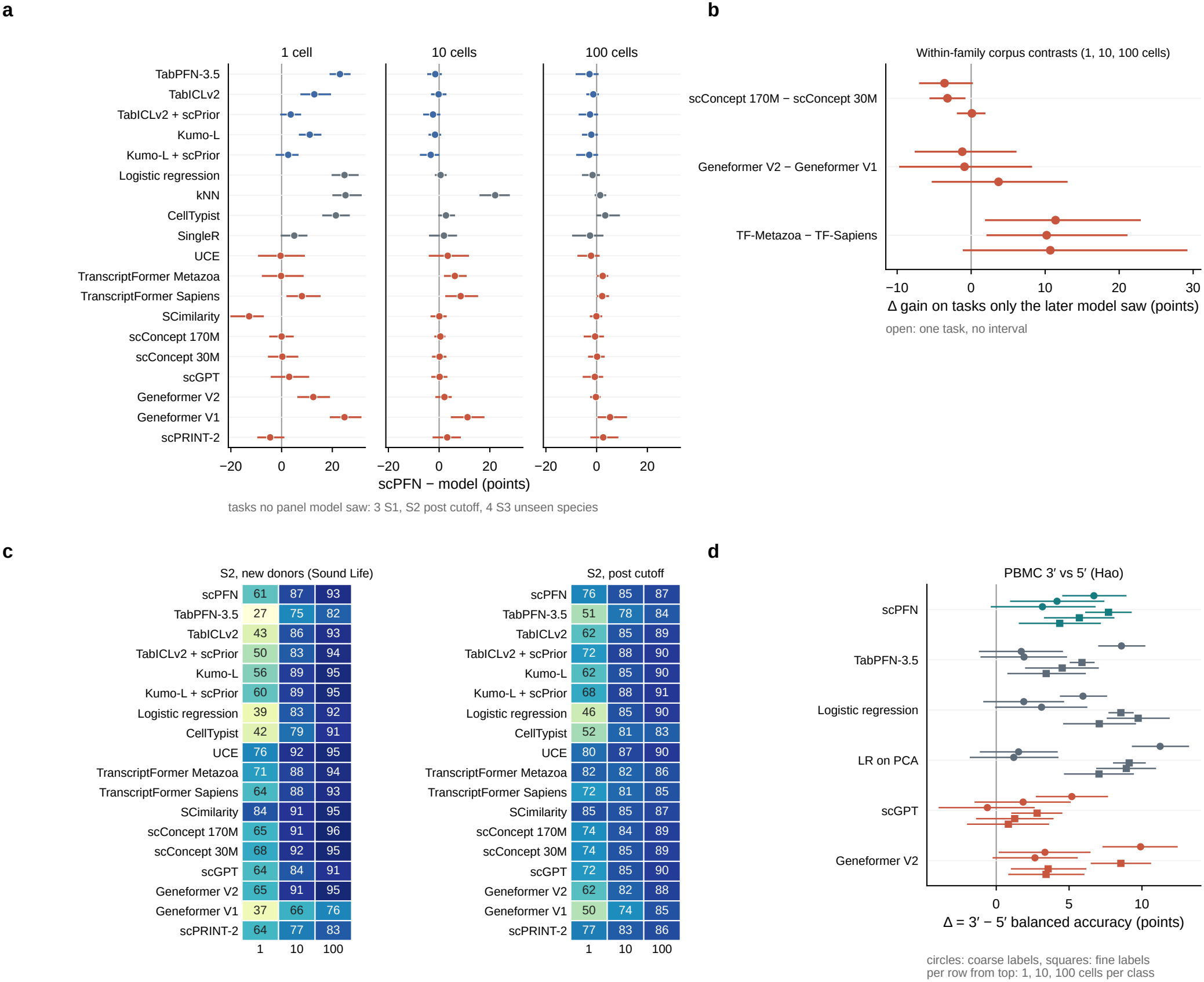
Pretraining exposure, post-cutoff and new-donor tasks, and sequencing chemistry. **a**, scPFN minus each model on the tasks whose query cells no foundation model of the panel saw in pretraining (three cross-study tasks, the post-cutoff tasks from collections released after every corpus cutoff and the four tasks from species no model saw, pooled), with 95% cluster-bootstrap intervals over query collections. **b**, Within-family corpus contrasts: difference in gain on the tasks that only the later model of a family saw, with 1, 10 and 100 labeled cells per class. Open symbols mark single tasks without interval. **c**, Mean balanced accuracy on new donors of a cohort (new-donor tasks, Sound Life, one query collection) and on the post-cutoff tasks from collections released after every corpus cutoff. Daggers mark means over a subset of the tasks, and dashes models that were not run. **d**, PBMCs sequenced with 3′ and 5′ chemistry (Hao): accuracy on 3′ minus 5′ queries with bootstrap intervals.

**Extended Data Fig. 5.**
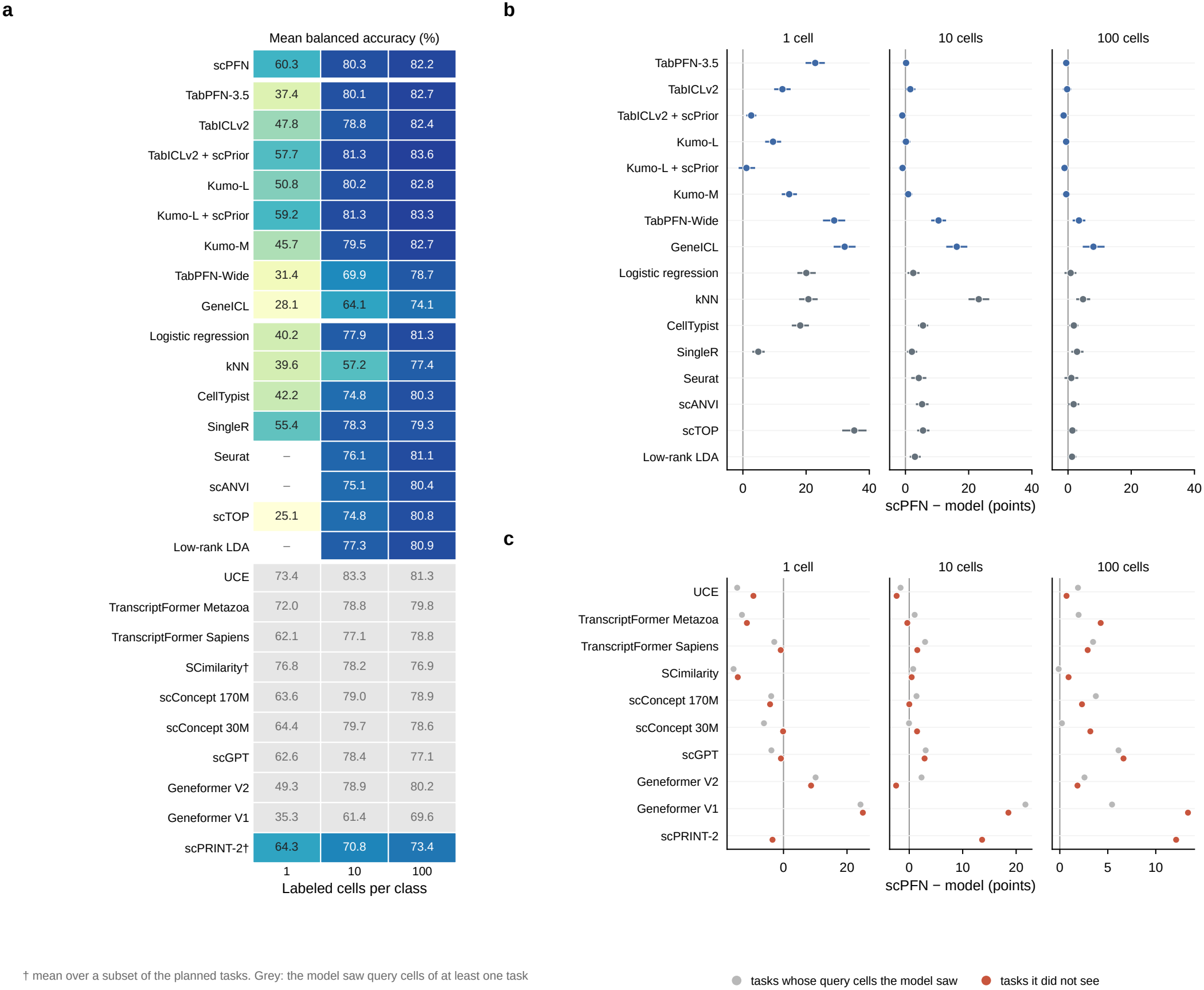
Cross-study tasks, every model and budget. **a**, Mean balanced accuracy on the cross-study tasks per model and budget. scPFN reads all genes, the general-purpose PFNs, logistic regression, kNN and low-rank LDA read 2,000 highly variable genes, and other models their declared inputs. Daggers mark means over a subset of the planned tasks. **b**, scPFN minus each general-purpose PFN and classical model, paired over tasks, with 95% cluster-bootstrap intervals over query collections. **c**, scPFN minus each foundation model on the tasks whose query cells the model saw and on those it did not see (means over tasks). Gray marks a model that saw query cells of at least one task.

**Extended Data Fig. 6.**
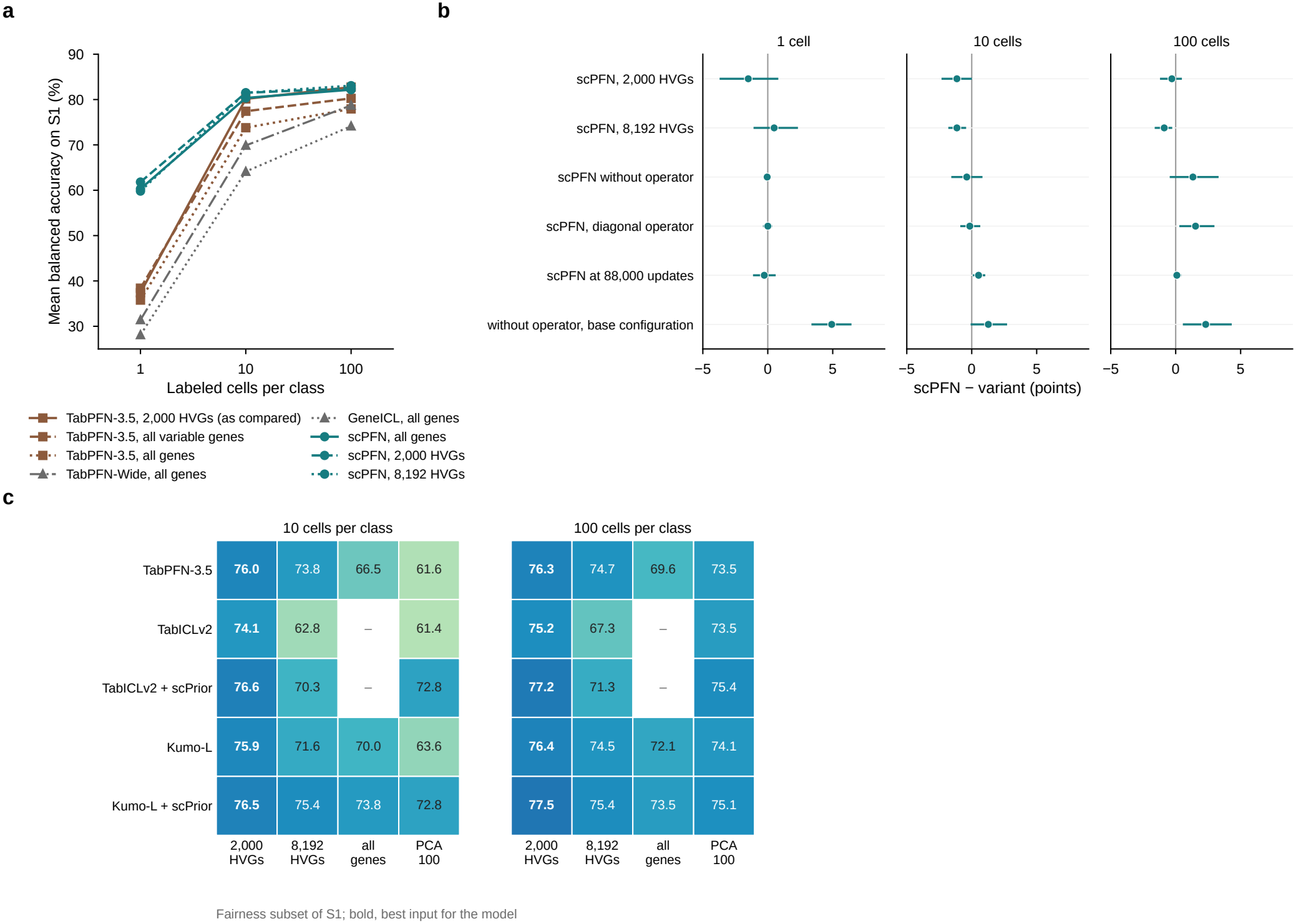
Inputs, operator and comparator fairness. **a**, Mean balanced accuracy on the cross-study tasks of scPFN on all genes and on 2,000 or 8,192 highly variable genes, and of TabPFN-3.5 on 2,000 highly variable genes (as compared), all variable genes and all genes, with TabPFN-Wide and GeneICL on all genes. **b**, scPFN on all genes minus scPFN on highly variable genes, without the gene–gene operator, with a diagonal operator, after 88,000 instead of 96,000 updates, and without the operator in the base configuration. Differences are paired over the cross-study tasks with 95% cluster-bootstrap intervals. **c**, Input views for the general-purpose PFNs on the fairness subset of the cross-study tasks (mean balanced accuracy). Bold marks the best input for each model.

**Extended Data Fig. 7.**
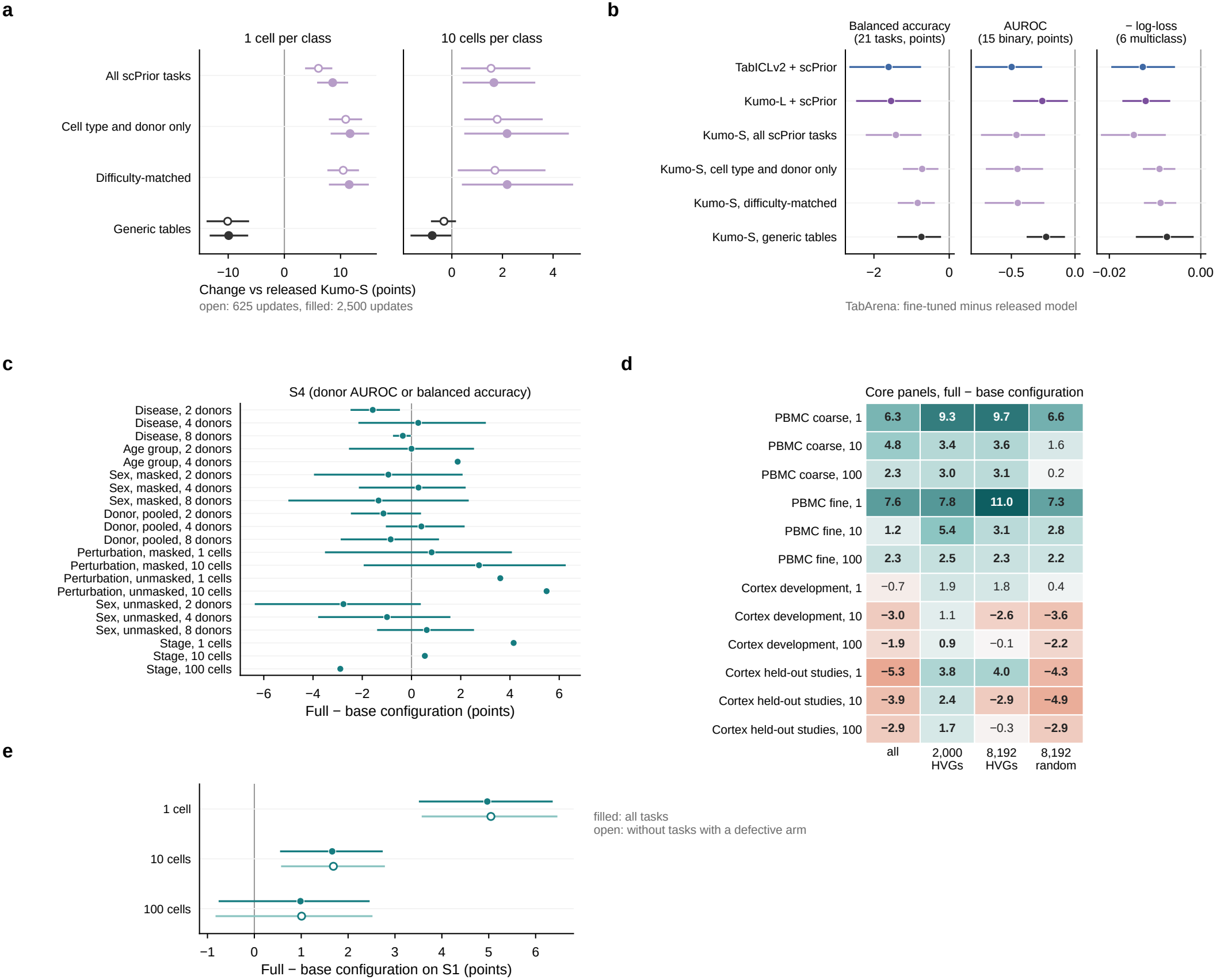
Transfer and prior-effect detail. **a**, Kumo-S after 625 (open) or 2,500 (filled) updates of fine-tuning on all scPrior tasks, on cell-type and donor-identity tasks only, on difficulty-matched tasks or on generic synthetic tables, minus the released model, on the 24-task cross-study subset. **b**, Retention on TabArena: fine-tuned minus released model in balanced accuracy over 21 tasks, AUROC over 15 binary tasks and negative log-loss over 6 multiclass tasks. **c**, The prior effect within scPFN (full minus base configuration, matched variants without the operator) on the families beyond cell type. **d**, The same on the core panels per input view. Bold marks *t* intervals over 20 draws that exclude zero. **e**, The prior effect on the cross-study tasks with all tasks and without the task on which one arm was defective (post hoc). All intervals are 95%.

**Extended Data Fig. 8.**
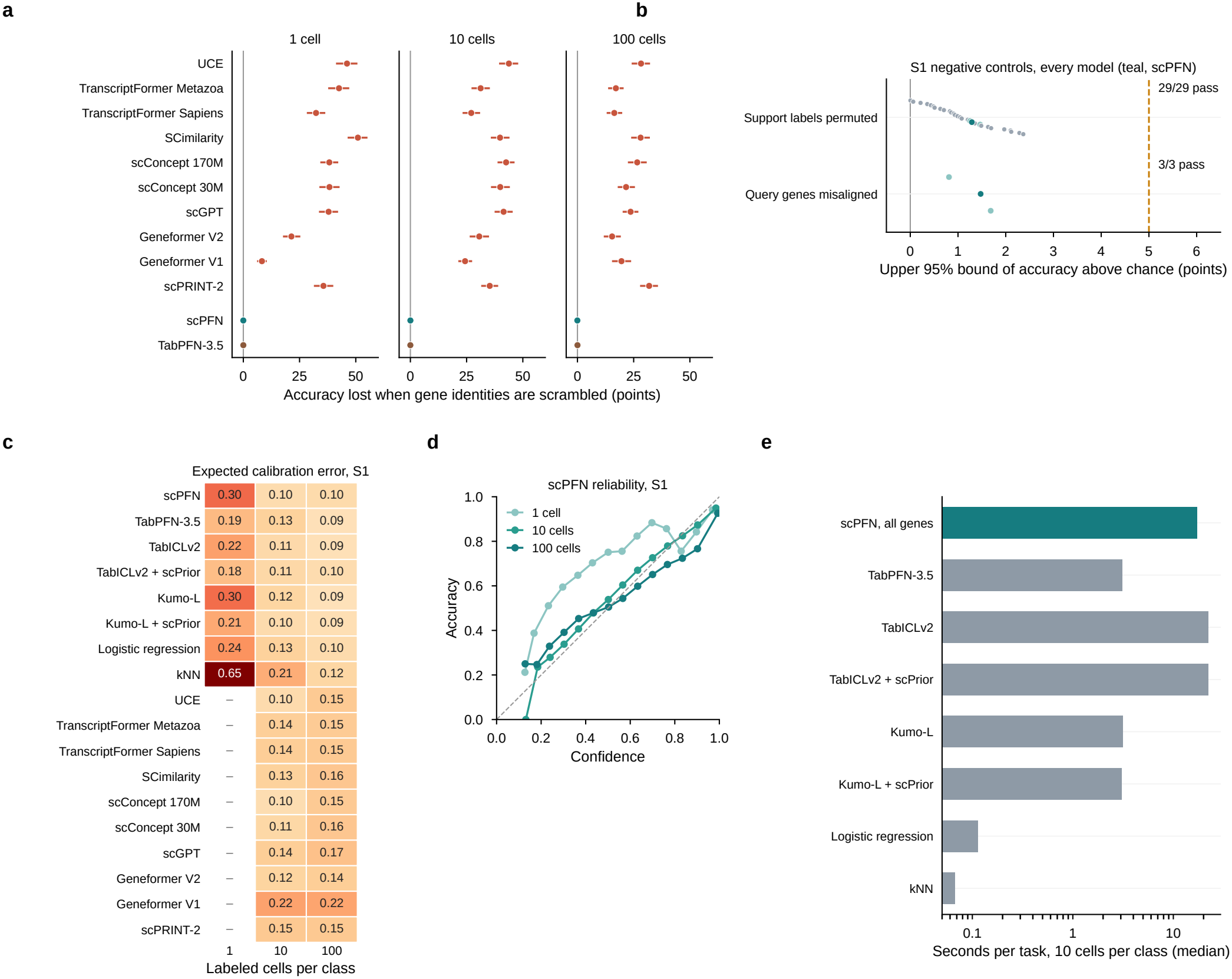
Controls, gene anonymity, calibration and compute. **a**, Accuracy lost on the cross-study tasks when gene identities are scrambled consistently in support and query cells, for each foundation model and for scPFN and TabPFN-3.5, which do not use gene identities. Bars are 95% cluster-bootstrap intervals, and scPFN’s predictions are unchanged up to numerical rounding. **b**, Negative controls on the cross-study tasks for every model. Points give the upper 95% bound of the accuracy above chance when support labels are permuted or query genes are misaligned, and the dashed line marks the prespecified 5-point margin. **c**, Expected calibration error on the cross-study tasks per model and budget (none for heads without probabilities). **d**, Reliability of scPFN on the cross-study tasks. **e**, Median seconds per cross-study task with ten labeled cells per class, as run in the evaluation.

**Extended Data Fig. 9.**
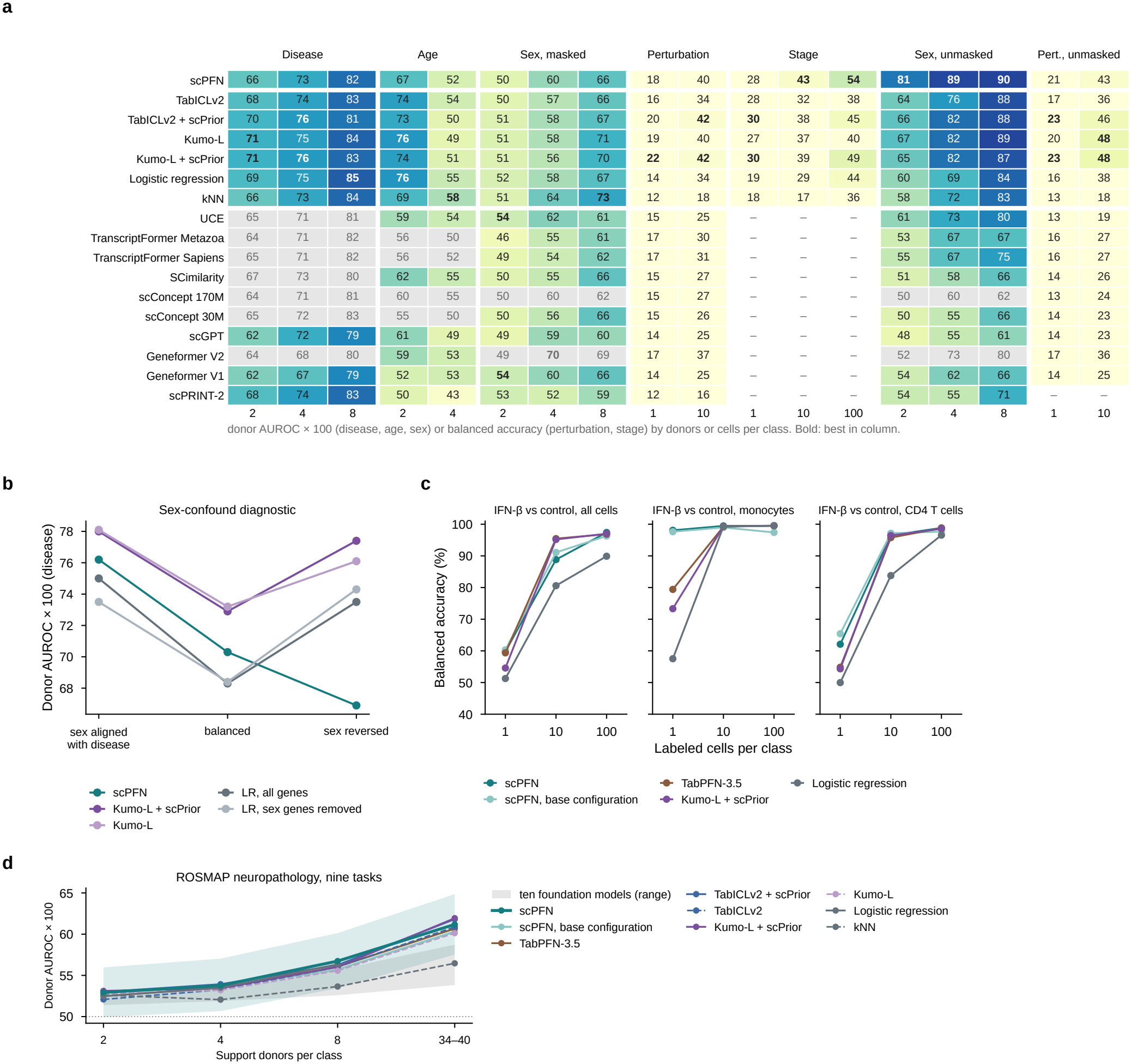
Beyond cell type in full. **a**, Mean donor AUROC × 100 (disease, age group, sex) or balanced accuracy (perturbation, stage) per model, family and number of labeled donors or cells per class, including sex and perturbation with the decisive genes unmasked. Bold marks the best value in each column, and gray a model that saw query cells of at least one task. **b**, Disease prediction when donor sex is aligned with disease, balanced or reversed. **c**, Interferon-*β*-stimulated versus control cells (Kang): mean balanced accuracy. **d**, ROSMAP: donor AUROC × 100 by number of support donors per class, mean over three endpoints and three cell types (nine tasks) and ten splits with donor-disjoint support and query, and cases and controls matched on sex, study and age. The band around scPFN is its 95% donor × split bootstrap interval and the gray area the range of the ten foundation models. Logistic regression returned no output for some splits with 34–40 donors per class and is not shown there. Every model, endpoint and support size, and scPFN’s paired differences with 95% intervals, are in Supplementary Table 10.

**Extended Data Fig. 10.**
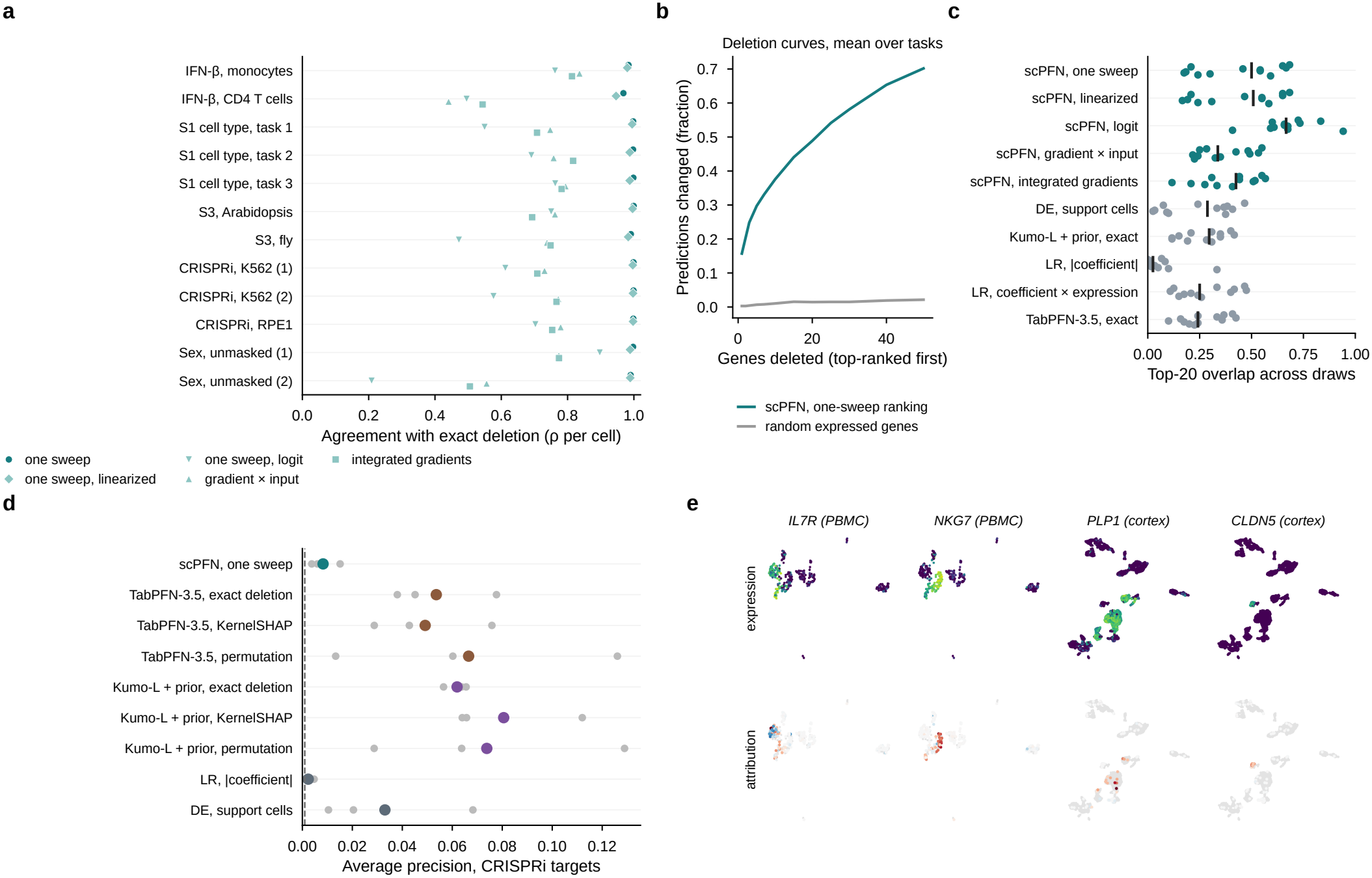
Explanation detail. **a**, Agreement of scPFN’s attributions with exact gene deletion per task, for the one sweep, its linearized and logit variants, gradient × input and integrated gradients. **b**, Fraction of predictions that change as the top-ranked genes are deleted, for scPFN’s one-sweep ranking and for random expressed genes (mean over tasks). **c**, Overlap of the 20 top-ranked genes between support draws, per method. **d**, Recovery of CRISPR-interference targets (average precision, gray points for tasks, dashed line for random rankings). Exact deletion in the general-purpose PFNs ranks them higher than scPFN’s sweep. **e**, Expression and one-sweep attribution of *IL7R* and *NKG7* in PBMCs and of *PLP1* and *CLDN5* in human cortex.

## Supplementary Information

### Supplementary Note 1: scPFN in the context of single-cell and tabular foundation models

#### Single-cell foundation models

Single-cell foundation models differ in how they represent genes, what they are trained to predict and which cells they have seen. Rank-value or binned-expression token models (Geneformer, scGPT, scBERT, scFoundation, CellFM and AIDO.Cell) learn a vocabulary of human genes from tens of millions of measured cells ^7–9,87–90^. UCE and TranscriptFormer represent genes by protein-language-model embeddings, which lets them embed cells of species whose proteins are available ^10,11^. SCimilarity learns a metric space under cell-type supervision ^12^. scPRINT and scPRINT-2 target gene networks across many organisms ^14,91^, Nicheformer and CellPLM model spatial and cell–cell context ^92,93^, C2S-Scale translates cells into text for large language models ^94^, and State predicts perturbation responses across contexts ^95^. Benchmarks show that frozen embeddings of these models often match, but rarely exceed, linear or parameter-free baselines for annotation, and that more pretraining data does not reliably help ^15–17,48^. Every model is tied to its gene vocabulary or protein embeddings, so a new species, panel or technology requires a mapping into that space. Public atlases also supply both pretraining corpora and evaluation data, so evaluation cells are frequently cells the model has seen (Supplementary Table 1). We therefore record pretraining exposure for every task and model and gray such results, as a property of the model rather than of the benchmark.

#### Tabular in-context learners and prior fitted networks

PFNs approximate posterior predictive inference by training a network on many prediction problems drawn from a prior ^20^. TabPFN established that synthetic structural-causal priors yield strong classifiers for small tables ^21,40^, and successors scale the number of rows, columns and classes: TabPFN-2.5 and TabPFN-3.5^22,96^, TabPFN-Wide for extreme feature counts ^39^, TabICL and TabICLv2^23,41^, LimiX ^97^, Mitra with mixed synthetic priors ^38^, TabDPT trained on real tables ^98^ and the Kumo tabular models ^24^. GeneICL adapts tabular in-context learning to bulk transcriptomics ^25^. TabPFN-Wide continues pretraining on a customized synthetic prior and scales beyond 30,000 features ^39^, and GeneICL builds its prior from real bulk expression profiles ^25^. TabArena provides a living benchmark of such models on generic tables ^44^, which we use to measure what fine-tuning on scPrior costs on generic tasks. The priors of the other models describe generic tabular structure, and none generates cell types, donors, studies or count noise. scPFN keeps the PFN principle but replaces the prior by simulated single-cell experiments and the architecture by one that is invariant to gene order and identity.

#### Amortized inference in biology

Amortized inference has been applied to causal structure learning from simulated gene-regulatory systems (AVICI) ^26^, to causal perturbation maps (MapPFN) ^27^ and to drug perturbation responses (PerturbPFN) ^28^. These priors model small gene networks or perturbation effects without donors or study structure. scPrior instead samples complete experiments: 8,192 anonymous genes per simulated dataset, hierarchical cell types and gene programs, donors with covariates, and study and batch effects.

#### Single-cell simulators

Simulators of scRNA-seq data are used to develop and benchmark analysis methods against a known ground truth and to plan experiments ^29,30^. Statistical simulators such as Splatter, splatPop and the scDesign family fit or parameterize count distributions, gene–gene dependence and population structure ^31–33,99^. SymSim, SERGIO, dyngen and scMultiSim simulate kinetics and regulatory networks ^34,35,100,101^, and generative networks synthesize cells for augmentation ^102,103^. Duo et al. tested 49 available approaches for simulation of scRNA-seq and spatially resolved transcriptomics ^30^. Systematic evaluations show that simulator fidelity depends on the statistic and scenario examined ^29,30^. For our use case, the relevant simulator property is not only distributional fidelity to one dataset, but whether controllable biological and technical perturbations teach a downstream annotator to transfer. We therefore compare simulators by the content they can supply to a prior, by their throughput relative to what training consumes, and by atlas plausibility against held-out atlases (Fig. 1).

#### Synthetic-to-real learning and few-shot inference

In fields such as computer vision, natural language processing, and robotics, researchers have demonstrated that models trained predominantly or exclusively on synthetic data can achieve high performance on real-world tasks. Particularly, in computer vision, annotation quality is often a limiting factor. For example, manual facial landmark annotations can never be subpixel accurate bone structure projections. Hence, Wood et al. (2021) showed that a face analysis model can be trained on photo-realistic synthetic images alone and enables dense facial landmark annotations ^4^. Building on that idea, recent work has extended synthetic training to new modalities – for example, the T-FAKE dataset generated thermal infrared face images with ground-truth landmarks by style-transferring synthetic RGB faces ^5^. These studies illustrate that with sufficient realism and diversity in simulation, models can be trained entirely on fake data and still excel on real data. While sparse ground truth has traditionally been generated manually, methods such as *optical flow* (OF) require dense ground truth displacement fields. The first proof-of-concept for deep learning-based OF estimation was only made possible with synthetic training datasets. FlowNet demonstrated that training on the synthetic Flying Chairs dataset generalizes to real-world images ^37^. Following this success, synthetic datasets like FlyingThings3D ^104^ and MPI-Sintel ^51^ further improved synthetic data for OF training and most top-performing OF algorithms today rely heavily on synthetic data for pretraining ^105^. The generators of these data were themselves built from real measurements, a face model learned from 3D scans of 511 people ^4^ and photographs behind the rendered objects ^37^, whereas the networks were trained on synthetic data alone. Domain randomization makes the same point for robotics ^106^. Inference from a labeled support set connects this work to few-shot learning: prototypical and matching networks classify queries from labeled examples, and Deep Sets, Set Transformer and attentive neural processes process unordered context sets ^53,107–110^. MARS transferred cell identities across heterogeneous experiments by meta-learning ^111^.

#### Gene-level explanations

Explanations of single-cell models usually rely on in silico deletion of genes, as introduced for Geneformer ^7^, on gradient attributions such as integrated gradients ^82^, or on model-agnostic Shapley approximations such as KernelSHAP ^83^. Deletion requires one forward pass per gene and cell, which limits it to selected genes, and gradients are fast but only approximate the effect of removing a gene. Because scPFN pools per-gene relations symmetrically, the effect of deleting each gene can be computed for all genes in one sweep, which we compare with these approaches in Fig. 4.

**Supplementary Table 1.** Models compared in this study, with pretraining data and corpus cutoff as recorded in the evaluation registry. Cross-study seen gives the number of the 72 cross-study tasks whose query cells were in the model’s pretraining corpus (verified or study-level overlap, shown in gray in tables and figures). Species applicable gives the number of the 37 species tasks the model could run (scPFN, general-purpose PFNs and classical models read any gene space). Install check is the reproduction of the published reference results. TabPFN-3.5 results are for non-commercial research use only. Dashes denote values the registry does not record.

| Model | Family | Pretraining data | Cutoff | License | Cross-study seen | Species applicable | Install check |
|---|---|---|---|---|---|---|---|
| scPFN | scPFN | simulated experi-ments only | – | – | 0 | 37 | – |
| scPFN without operator | scPFN | simulated experi-ments only | – | – | 0 | 37 | – |
| scPFN, base configuration | scPFN | simulated experi-ments only | – | – | 0 | 37 | – |
| TabPFN-3.5 | general-purpose PFN | synthetic tables | – | non-commercial | 0 | 37 | – |
| TabPFN-Wide | general-purpose PFN | synthetic tables | – | Prior Labs 1.1 | 0 | 37 | – |
| TabICLv2 | general-purpose PFN | synthetic tables | – | – | 0 | 37 | – |
| TabICLv2 + scPrior | general-purpose PFN | synthetic tables, then scPrior | – | – | 0 | 37 | – |
| Kumo-L | general-purpose PFN | synthetic tables | – | – | 0 | 37 | – |
| Kumo-L + scPrior | general-purpose PFN | synthetic tables, then scPrior | – | – | 0 | 37 | – |
| Kumo-M | general-purpose PFN | synthetic tables | – | – | 0 | 37 | – |
| GeneICL | PFN for bulk tran-scriptomes | profiles simulated from real bulk tran-scriptomes | – | MIT | 0 | 37 | – |
| UCE (33 layers) | single-cell | measured cells, sev-eral species | 2023-11-28 | CC BY 4.0 | 22 | 37 | pass |
| TranscriptFormer (Meta-zoa) | single-cell | measured cells, sev-eral species | 2025-04-29 | MIT | 42 | 37 | pass |
| TranscriptFormer (Sapi-ens) | single-cell | measured human cells | 2025-04-29 | MIT | 42 | 37 | pass |
| SCimilarity v1.1 | single-cell | measured human cells | 2024-02-20 | CC BY-SA 4.0 | 6 | 22 | fail |
| scConcept (170M) | single-cell | measured human cells | 2025-11-08 | MIT | 56 | 31 | no published reference |
| scConcept (30M) | single-cell | measured human cells | 2023-12-15 | MIT | 25 | 22 | no published reference |
| scGPT (whole human) | single-cell | measured human cells | 2023-05-15 | – | 20 | 22 | not applica-ble existing install |
| Geneformer V2 | single-cell | measured human cells | 2024-12-31 | – | 42 | 22 | not applica-ble existing install |
| Geneformer V1 | single-cell | measured human cells | 2021-06-30 | Apache-2.0 | 6 | 22 | pass |
| scPRINT-2 | single-cell | measured cells, sev-eral species | 2025-05-06 | MIT | 0 | 33 | pass |

### Supplementary Note 2: additional results

This note gives the detail behind statements that the Results summarize, in the order of the Results. Figures, tables and Methods are those of the main text.

#### Throughput and scaling of the simulator

A prior that is generated during training has to be produced at least as fast as training consumes it. Each training run used one GPU, and scPrior generated the datasets on eight CPU cores of the same machine. scPrior generates a training-size dataset of 16,384 cells and 8,192 genes in 40.8 s on one core, that is 88 datasets per hour, and eight cores generated 582 per hour. Training consumed at most 380 datasets per hour, during its first 40,000 updates, and 54 per hour during its final 16,000 updates in the full configuration. Fetching simulated tasks took 2.2% of the training time. The GPU, and not the simulator, therefore limited training (Fig. 1d). Splat is about as fast (43.2 s) but lacks the hierarchical, donor-aware content, and scDesign3, SymSim and SERGIO need hours per dataset (at least 9,655 s for scDesign3, Fig. 1d). Of the five simulators, only scDesign3 can use several cores for one dataset. With 16 cores it needed 872 s per dataset, that is 4.1 datasets per hour. With 16 workers, scPrior generated 1,114 datasets per hour and Splat 1,203, and splatPop generated 120 as 16 independent processes. Generation time grew less than proportionally with the size of a dataset. From 4,096 to 262,144 cells per dataset, 64 times more, it rose 47.2-fold (scaling exponent 0.92). From 2,048 to 32,768 genes, 16 times more, it rose 7.2-fold (exponent 0.72; Extended Data Fig. 2b). The largest dataset, with 262,144 cells, took 637 s and 13.0 GiB of memory with scPrior, and 720 s and 161 GiB with Splat. With 16 CPU workers, scPrior streamed one million cells in 3.3 minutes using 1.8 GiB of memory per worker (Extended Data Fig. 2d). In streams of ten million cells, throughput rose 2.00-fold from 16 to 32 workers and 1.66-fold from 32 to 64. With 64 workers, scPrior generated 9.8 million cells in 9.7 minutes. scDesign3 could not generate one million cells of 2,048 genes within a memory limit of 256 GiB. It failed after 103 minutes, of which 42 were fitting, at 248 GiB.

#### Reference levels of atlas plausibility

The classifier that separates simulated from real cells has two reference levels. Poisson resamples of the mean profile of each atlas reached an AUROC of 0.998, and two halves of the same atlas 0.493 (Fig. 1e,f). Without being fitted to any atlas, scPrior was closer to held-out atlases than every simulator at its default settings, and closer in its full than in its base configuration.

#### Technical artifacts

scPrior can also add technical artifacts such as ambient RNA, doublets and dropout, which were not part of the trained prior. We measured how far adding them moves simulated data away from the held-out atlases. For each of the nine statistics of atlas plausibility (see Methods), we took as tolerance the largest difference between two halves of the same atlas. With artifact strengths calibrated on ten further atlases, no statistic moved away from the atlases by more than this tolerance. With the package’s default strengths, five did: nearest-neighbor precision and recall, the classifier AUROC, library size and detection rate (Extended Data Fig. 2c). Training on the prior with the calibrated artifacts did not make models more robust to such artifacts in the query cells (Extended Data Fig. 2e–g).

#### Gene sets and variants for wide tables

The other general-purpose PFNs also became less accurate and slower with more genes. On a subset of 12 cross-study tasks we ran every general-purpose PFN on 2,000 and 8,192 highly variable genes and, except TabICLv2, on all genes. With ten labeled cells per class, every model was most accurate on 2,000 genes. On all genes of these tasks, the mean balanced accuracy of TabPFN-3.5 was 9.5 points lower (5.5–14.0) and that of Kumo-L 5.9 points lower (3.4–8.7). TabICLv2 lost 11.3 points already on 8,192 genes (6.7–16.6) and needed 64.9 GiB of GPU memory for a single task on all genes, so it was not run further. On the same tasks scPFN reached 76.0% on 2,000 genes and 76.7% on all genes. With ten labeled cells per class it used at most 1.0 GiB of GPU memory on any cross-study task. Reading all genes took scPFN more time, 15.0 s per task against 1.7 s on 2,000 genes. TabPFN-3.5 needed 5.6 s on all genes and 3.3 s on 2,000 (Supplementary Table 13). With this standard selection the released general-purpose PFNs outperformed versions built for many feature columns or for transcriptomes: with ten labeled cells per class on the cross-study tasks, TabPFN-3.5 on 2,000 highly variable genes was 10.3 percentage points (8.4–12.3) ahead of TabPFN-Wide and 16.0 (13.1–19.0) ahead of GeneICL, both given all genes ^25,39^. TabPFN-3.5 was ahead of four and level with five of the ten single-cell foundation models with ten cells per class and ahead of nine with 100 (Supplementary Table 12), so that general-purpose models on selected genes are a demanding comparison for single-cell foundation models.

#### General-purpose PFNs against single-cell foundation models with one labeled cell

With one labeled cell per class, TabPFN-3.5, TabICLv2 and Kumo-L were behind nine, eight and eight of them.

#### Fine-tuning of Kumo-S and the tallies of the comparison with the best other model

Fine-tuning on 40,000 tasks from the same prior raised the mean balanced accuracy of TabICLv2 over the cross-study tasks with one labeled cell per class by 9.9 percentage points (8.0–11.7). That of Kumo-L rose by 8.4 points (6.7–10.1). On the species tasks the gains were 12.7 and 11.6 points (Fig. 2b). On a 24-task subset of the cross-study tasks, fine-tuning of the smaller Kumo-S on scPrior tasks raised its accuracy with one labeled cell per class by 8.6 points, and by 11.7 and 11.5 when restricted to cell-type and donor-identity tasks or to difficulty-matched tasks. The same number of updates on generic synthetic tables, which also differed in size, lowered it by 9.9 (Fig. 2c), so that fine-tuning as such does not explain the gain. After fine-tuning, the two large general-purpose PFNs were level with or ahead of scPFN on the cross-study tasks with 10 and 100 cells per class (Table 1), whereas scPFN remained ahead on the species tasks with 100. The cost on generic tables was small: balanced accuracy on 21 TabArena tasks ^44^ fell by 1.6 and 1.5 points, about twice as much as after fine-tuning of Kumo-S on generic tables (0.7 points, Extended Data Fig. 7). For every task family and support budget, we compared the best model trained on the prior with the best other model (Fig. 2e). This comparison is strict, because the best other model is chosen anew for every comparison. The models trained on the prior are scPFN and the two general-purpose PFNs after fine-tuning. Of the 20 comparisons of the benchmark that have an interval, the best of them was ahead in 6, level in 10 and behind in 4. With foundation models that had seen the query cells set aside, it was ahead in 8, level in 9 and behind in 3. With the development panels and the Alzheimer’s cohort included, it was ahead in 7, level in 22 and behind in 11 of 40 comparisons. With foundation models that had seen the query cells again set aside, it was ahead in 11, level in 23 and behind in 6 (Supplementary Table 14).

#### Variants of the prior

Four further variants added properties of real experiments that the full configuration leaves out, each in 4,000 additional updates (Supplementary Table 9). Simulated datasets with up to 256 donors in up to 32 studies changed the accuracy on the cross-study tasks by 0.2 points, averaged over the support budgets of each task. Gene panels of up to 32,768 genes changed it by 0.1 points. Studies that differ in the genes they measure and in how well they detect transcripts changed it by −3.7 points (−4.6 to −2.9).

#### Scaling of foundation models with labels

With ten labeled cells per class on the cross-study tasks, scPFN was ahead of six of the ten single-cell foundation models, level with three and behind UCE. The mean balanced accuracy of UCE was 2.9 percentage points higher (Fig. 3a). With 100 labeled cells per class it was ahead of nine and level with UCE (0.9 points, −1.0 to 2.9), for example by 5.1 points over scGPT (3.0–7.1), 5.3 over SCimilarity and 2.0 over Geneformer V2. With a single labeled cell per class, six foundation models were ahead, by 3.3 to 16.7 points, among them scPRINT-2, which had seen none of the query cells, and SCimilarity, which was trained with cell-type labels. With a single cell, pretraining on millions of human cells thus carries information that the prior does not. This information did not grow with labels. On the cross-study tasks with 1, 10 and 100 labeled cells per class, scPFN gained 4.4 points from 10 to 100 cells (3.2–5.6) and logistic regression on genes 5.4, whereas SCimilarity changed by 0.8 and UCE by −1.2. Over the same step, the negative log-likelihood of UCE rose by 0.50 (0.24–0.81) while scPFN’s fell by 0.08, and with permuted support labels the classifiers on foundation-model embeddings were confidently wrong (negative log-likelihood up to 9.24 with 100 cells per class, against 1.75 for uniform guessing), whereas scPFN and the general-purpose PFNs fine-tuned on the prior stayed at 1.74 (Supplementary Table 15). SCimilarity’s lead with one labeled cell per class held on the 65 cross-study tasks whose cells it had not seen (16.8 points, 13.6–20.0) but not in species no foundation model had seen. Pretraining on human atlases thus supplies which genes mark human cell types, and further labels added less to these models than to scPFN, in line with simple baselines that match them ^15,17^.

#### Species tasks and negative controls

On the species tasks, the lead of scPFN over UCE was 8.7 points with ten cells and 12.0 with 100. On the four tasks from planarian and *Nematostella*, fine-tuning on the prior brought Kumo-L from 13.0 points behind scPFN to level with it with one labeled cell per class (Fig. 2b). With ten, Kumo-L after fine-tuning was 4.9 points ahead of scPFN, and released Kumo-L had been level with it (scPFN minus Kumo-L, −4.1 points, −7.4 to 0.7), so fine-tuning changed little there. On a zebrafish developmental-stage task, to which no foundation model was applied, scPFN had higher mean accuracy than every general-purpose PFN and classical model with 10 and 100 cells (Extended Data Fig. 9a). On the cross-study tasks, scrambling gene identities cost the foundation models 24.3 to 43.8 points with ten cells per class (Extended Data Fig. 8). With randomly initialized weights and the same classifier on their embeddings, they lost 11.8 (Geneformer V1) to 50.8 points (UCE).

#### Comparison with logistic regression

Logistic regression on selected genes is a baseline that single-cell foundation models often do not exceed ^15,17^, so we compared the models trained on the prior with it directly (Supplementary Table 16). The comparison covers cell typing, on the cross-study and the species tasks. scPFN reads all genes of a task. On these genes it was ahead of logistic regression at every support budget in both suites. Its mean balanced accuracy was higher by 19.2 percentage points (16.9–21.4) with one labeled cell per class, 7.9 (6.1–9.8) with ten and 2.5 (1.4–3.7) with 100 on the cross-study tasks. On the species tasks it was higher by 20.1, 6.0 and 3.3 points. Logistic regression depended on gene selection: on 2,000 highly variable genes it was 5.5 points (3.5–7.4) more accurate than on all genes with ten cells per class on the cross-study tasks, and 4.4 points on the species tasks. Against logistic regression on these selected genes, scPFN was 2.5 points ahead with ten cells on the cross-study tasks (0.9–4.1) and level with 100 (0.8 points, −0.8 to 2.4). The general-purpose PFNs read the same 2,000 genes as this baseline. After fine-tuning on the prior they were ahead of it at every budget on the cross-study tasks, TabICLv2 by 17.4, 3.5 and 2.2 points with 1, 10 and 100 cells and Kumo-L by 18.9, 3.4 and 1.9, whereas the released TabICLv2 was level with it with 10 and 100 cells (0.9 and 1.1 points). In all six combinations of suite and budget, at least one model trained on the prior was ahead of logistic regression on selected genes, and scPFN was ahead of logistic regression on all genes. The margins were largest with one labeled cell and shrank with more labels. Logistic regression was also overconfident: with permuted support labels and 100 cells per class its negative log-likelihood was 3.33, against 1.75 for uniform guessing, which the models trained on the prior matched.

#### Recovery of known genes by the one-sweep attribution

Because scPFN pools per-gene relations symmetrically, the effect of deleting each gene can be computed for all genes of a cell in one sweep (Fig. 4a). On a single GPU, this sweep estimated the deletion effects of the 8,600 to 32,000 genes of a cell in 0.060 s and agreed with exact gene deletion (median per-cell Spearman correlation 0.998). Exact deletion took 2.4 s per cell for TabPFN-3.5 and 3.3 s for Kumo-L after fine-tuning, on 2,000 genes each, and in silico deletion in foundation models an extrapolated 11.0 to 152 s (Fig. 4b). Among 19 canonical PBMC markers, the sweep gave *CD79A* and *MS4A1* the largest attributions for B cells, and *IL7R* and *CD8A* the second largest for CD4 and CD8 T cells (Fig. 4d). On new donors of the Sound Life cohort (the new-donor tasks), these markers ranked at a median of 3 among 32,357 genes for their class with 100 cells per class and of 5 with ten, and 11 kidney markers ranked at a median of 4 among 4,096 genes in the kidney panel (Supplementary Table 23). Over all genes, scPFN’s rankings recovered interferon-stimulated genes after interferon-*β* stimulation and sex-chromosome genes in unmasked sex prediction with average precisions of 0.111 and 0.126, against at most 0.095 and 0.078 for the explanations of the general-purpose PFNs and 0.0060 and 0.0004 for random rankings. A differential-expression test on the support cells recovered both better (0.151 and 0.142). Over all 24 unmasked sex records of six base tasks, scPFN’s average precision for these genes was 0.212, above that of exact deletion in Kumo-L after fine-tuning (0.034) and of logistic-regression coefficients (0.027) in every base task, and below that of the support test (0.305) in five of them (Supplementary Table 22). On the smaller gene sets that foundation models read, in silico deletion in TranscriptFormer Sapiens recovered both slightly better (Fig. 4e). scPFN’s sweep missed CRISPR-interference targets (0.008 against 0.0010 for random rankings), which exact deletion in the general-purpose PFNs ranked higher (0.054 and 0.062, Extended Data Fig. 10). Replacing a gene by its value in the other classes recovers such targets (below).

#### The Alzheimer’s cohort: classification, transfer and confounding

At the scale of the cohort, five-fold cross-fitting predicted and explained each of the 451 ROSMAP donors with enough microglia once, with supports of 159 to 167 donors per class and no case–control matching (see Methods). scPFN’s donor AUROC was 0.755 with balanced supports (mean of three repeats, 0.750 to 0.760), 0.749 with all training donors of both classes and 0.583 with labels permuted within sex and study, and 0.657, 0.659 and 0.652 in astrocytes, oligodendrocytes and L2/3 intratelencephalic neurons (Fig. 5b, Supplementary Table 17). scPFN read the raw counts of all genes without gene selection. A pseudobulk logistic regression on log counts per million of up to 1,000 nuclei per donor, with genes selected within each training fold, reached 0.819 on the same folds. This rebuilt pipeline of Marchi et al. ^47^ reproduced its reported separation of clinicopathologically defined Alzheimer’s disease from microglia and astrocytes (0.887, 0.844–0.925), for which scPFN, reading 20 nuclei per donor, reached 0.746 from microglia. scPFN’s explanations recovered the atlas genes higher in the disease with an average precision of 0.264 (matched genes, 0.092) and those of an independent pseudobulk analysis of the Mount Sinai brain bank in the same atlas, whose donors never entered a support, with 0.201 (matched genes, 0.073), slightly below the class-mean difference of the labeled donors (0.280 and 0.213). Supports with permuted labels recovered them much less (0.134, matched genes 0.089, Fig. 5a). PTPRG ranked 2, behind DPYD, consistent with the atlas analysis and with the regression of Marchi et al., and fell to 524 with permuted labels. With ROSMAP supports and no further training, scPFN classified the 490 Mount Sinai donors with an AUROC of 0.822, and its explanations of those donors again ranked DPYD and PTPRG first (Fig. 5c). Fitted on the same ROSMAP donors and applied unchanged, the pseudobulk pipeline reached an AUROC of 0.820 on these donors. scPFN was level with it for this endpoint (scPFN minus pipeline, 0.002, 95% CI −0.038 to 0.044) and for the contrast of Marchi et al. (0.033, −0.023 to 0.085), and higher by 0.062 (0.019–0.103) for CERAD 1–2 versus 3–4, also when astrocytes were added to the pipeline (0.042, 0.004–0.085, Supplementary Table 18). The explanations also exposed a confounder of the unmatched cohort: XIST ranked 3 on the side of the disease, because donors with definite Alzheimer’s disease were more often women, and it ranked 1 with labels permuted within sex and study, as did DPYD at rank 2. The leading rank of DPYD therefore does not by itself show disease specificity, but the Mount Sinai analysis also found DPYD higher in the disease.

#### Single nuclei, pathology beyond the label and cognition

Because every donor and nucleus was explained, the evidence could be related to variables that never served as labels, in analyses specified before any association was computed (see Methods). The calls of single nuclei carried pathology beyond the label. In each of the six microglial and macrophage supertypes (Micro-PVM) of the atlas annotation, nuclei of CERAD 1 donors had larger margins toward the disease than those of CERAD 4 donors, most of all Micro-PVM_3 nuclei, of which 0.70 came from CERAD 1 donors (all nuclei, 0.55), and the Mount Sinai donors repeated this pattern (0.76 and 0.52; Fig. 5d). The fraction of a donor’s microglial nuclei called toward the disease rose with tangle density beyond the CERAD class (false discovery rate 0.00086, against 0.41 for amyloid load), and with Braak stage in the Mount Sinai donors, whose records give the stage but not the density (*P* = 0.000081, Fig. 5e). In ROSMAP, the stage itself was not significant (*P* = 0.066). The association with tangle density held for every CERAD endpoint and cell type tested (Supplementary Table 19). Among donors with CERAD 1–2 and Braak stage IV or higher, those with Alzheimer’s dementia carried more evidence than cognitively unimpaired donors in ROSMAP (*P* = 5 × 10^−4^; 192 and 64 donors) and in the Mount Sinai donors (*P* = 4 × 10^−4^; 295 and 13; Fig. 5f), but adjusting for tangle density and Braak stage removed the significance of the ROSMAP difference (*P* = 0.77). Evidence averaged over Hallmark and microglial state programs was not associated with APOE *ε*4 dosage, cognition or any co-pathology after false-discovery-rate control (0 of 126 tests), and no Hallmark pathway was newly enriched in the primary analysis. In secondary analyses, three met the prespecified criteria: myogenesis genes in microglia, and genes repressed by KRAS signaling and fatty acid metabolism genes in oligodendrocytes (Supplementary Table 20). Cell-resolved explanations thus followed the tangle burden of a donor beyond the plaque-based label they were trained on, consistent with causal modeling in this cohort that places a microglial state between amyloid and tau pathology, and tau pathology before cognitive decline ^49^.

#### Explanations of perturbations

The explanations also showed what distinguishes perturbations. For the drugs of the sci-Plex3 screen, the attributions of each drug’s cells recovered the 100 genes that changed most in held-out cells treated with the same drug at a tenth of the dose, against vehicle, with an average precision of 0.120 over the 12 drugs with a measurable response, against 0.0037 for random genes, 0.054 for exact deletion in Kumo-L trained on the prior, 0.077 for a ranking by mean expression and 0.044 for a differential-expression test on the support cells. scPFN was ahead of Kumo-L for 11 of the 12 drugs (Fig. 5g). Heat-shock genes ranked high for the HSP90 inhibitor tanespimycin (HSPA1A 19 and HSPH1 36 of 22,942 genes), but Hallmark pathways of the expected mechanisms were not significantly enriched, and many drug explanations were led by mitochondrial and nuclear transcripts, a likely technical signal of the culture wells. The enrichment profiles agreed more with those of held-out cells for active than for inactive drugs (Spearman 0.37 against 0.05). For CRISPR interference, deletion cannot credit a target that is already depleted. Replacing each gene by its value in the other classes instead (see Methods, with a per-cell Spearman correlation with exact replacement of 1.000) recovered the targets with an average precision of 0.135, against 0.008 for deletion and 0.017 for exact deletion in Kumo-L trained on the prior, averaged over three support draws, of which the first gave the values above (Fig. 5h). scPFN’s deletion effects pointed instead to the downstream response: the genes that changed in held-out cells with the same target, without the target itself, were recovered with an average precision of 0.204 (0.207 with the target masked), against 0.114 for Kumo-L, 0.120 for the differential-expression test and 0.020 for random genes. The deletion effects of scPFN thus point to the consequences of a CRISPR-interference target rather than to the target itself, consistent with its accuracy being the same with and without the target gene.

### Evaluation tasks and atlases

The tables below list every task of the benchmark and the atlases used for atlas plausibility and calibration. Dataset and version identifiers of every arm are in the Source Data. Supplementary Table 9 reports the prior ablations. Supplementary Table 10 reports the ROSMAP benchmark per model, endpoint and support size.

**Supplementary Table 2.** Suites and datasets of the benchmark, with support budgets, endpoints and pretraining exposure. Budgets are labeled cells (or donors) per class in the support set. The core panels and ROSMAP also served to set parameter ranges of the prior and to choose between model variants, and are reported apart from the benchmark. “Seen” marks possible exposure of a foundation model to the evaluation data during pretraining: it counts the task × foundation-model pairs whose query cells overlapped the model’s pretraining corpus at the cell, dataset or study level, out of all pairs, with the tasks beyond cell type counted by base task. Codes in parentheses identify the suites in the figures and the Source Data. Every task and dataset is identified in the Supplementary Tables. ROSMAP was run separately from the benchmark, through the same routes (see Methods).

| Suite | What is tested | Size | Budgets | Endpoint | Seen |
|---|---|---|---|---|---|
| Cross-study (S1) | Human cell type across studies | 72 tasks (43 with 100 cells), 19 tissue groups | 1, 10, 100 cells (5 draws each) | Balanced accuracy | 261/720 |
| Post-cutoff and new donors (S2) | Collections released after every corpus cutoff and new donors of a cohort | 9 + 6 tasks | 1, 10, 100 cells | Balanced accuracy | 6/150 |
| Species (S3) | Cell type across species | 37 tasks (21 with 100 cells), 12 species | 1, 10, 100 cells | Balanced accuracy | 39/370 |
| Beyond cell type (S4) | Disease, age group, masked sex, perturbation, developmental stage | 24 base tasks (160 variants), 5 families | 2, 4, 8 donors or 1, 10, 100 cells | Donor AUROC or balanced accuracy | 45/240 |
| Core panels | PBMC and human cortex cell type, and kidney | 4 panels + kidney | 1, 10, 100 cells (20 draws) | Balanced accuracy | 20/50 |
| Held-out atlases (S6), noise-calibration atlases (CAL) | Atlas plausibility and technical-stack calibration | 5 + 10 atlases | – | Two-sample and distribution statistics | – |
| TabArena | Retention on generic tables | 21 tasks | released vs fine-tuned | Balanced accuracy and AUROC (15 binary tasks) | – |
| Explanations | Genes with known ground truth, speed and faithfulness | 12 tasks | as in the source suite | Average precision, rank correlation, seconds | – |
| Pilots | Interferon-*β* stimulation and 3′ vs 5′ chemistry | 2 studies | donor-disjoint | Balanced accuracy | – |
| ROSMAP | Alzheimer’s disease neuropathology in three brain cell types | 9 tasks (3 endpoints × 3 cell types), 10 splits | 2, 4, 8, 34–40 donors (CERAD 1 vs 4 also 112) | Donor AUROC | 9/90 |

**Supplementary Table 3.** Cross-study tasks: human cell typing. Tissue, UBERON tissue group. Classes, number of cell types. Budgets, labeled cells per class, each with five support draws. Support and query, CELLxGENE collections of the two arms. Calib., tasks whose data informed simulator calibration or model selection during development. ^†^The 24 tasks on which Kumo-S was evaluated

| Task | Tissue | Classes | Budgets | Support collection | Query collection | Calib. |
|---|---|---|---|---|---|---|
| S1-0f6ae3955187 | blood | 10 | 1, 10, 100 | ed9185e3-5b82-40c7-9824-b2141590c7f0 | eb735cc9-d0a7-48fa-b255-db726bf365af |  |
| S1-101dbb259a62<sup>†</sup> | blood | 10 | 1, 10, 100 | ced320a1-29f3-47c1-a735-513c7084d508 | 60a2676d-9f37-46cc-9b02-c7370a53be9c |  |
| S1-1792020b931e<sup>†</sup> | blood | 6 | 1, 10, 100 | f7cecffa-00b4-4560-a29a-8ad626b8ee08 | ecb739c5-fe0d-4b48-81c6-217c4d64eec4 |  |
| S1-1e19112c761e | blood | 4 | 1, 10 | 62ef75e4-cbea-454e-a0ce-998ec40223d3 | a9254216-6cd8-4186-b32c-349363777584 |  |
| S1-25abe028124d<sup>†</sup> | blood | 10 | 1, 10 | ddfad306-714d-4cc0-9985-d9072820c530 | c672834e-c3e3-49cb-81a5-4c844be4a975 |  |
| S1-266db152bd93<sup>†</sup> | blood | 2 | 1, 10 | 38833785-fac5-48fd-944a-0f62a4c23ed1 | 3a518635-c062-4c66-a9bd-c4581a5e3c63 |  |
| S1-3c36c7956f0d<sup>†</sup> | blood | 10 | 1, 10, 100 | cc431242-35ea-41e1-a100-41e0dec2665b | 60a2676d-9f37-46cc-9b02-c7370a53be9c |  |
| S1-3f96271050df<sup>†</sup> | blood | 8 | 1, 10 | 7d7cabfd-1d1f-40af-96b7-26a0825a306d | 03f821b4-87be-4ff4-b65a-b5fc00061da7 |  |
| S1-3fb3c87537e7 | blood | 6 | 1, 10 | a72afd53-ab92-4511-88da-252fb0e26b9a | 7d7cabfd-1d1f-40af-96b7-26a0825a306d |  |
| S1-478b82ce577f<sup>†</sup> | blood | 2 | 1, 10 | 29f92179-ca10-4309-a32b-d383d80347c1 | ecb739c5-fe0d-4b48-81c6-217c4d64eec4 |  |
| S1-5361378d2d6a | blood | 4 | 1, 10, 100 | 0a839c4b-10d0-4d64-9272-684c49a2c8ba | 29f92179-ca10-4309-a32b-d383d80347c1 |  |
| S1-5da1b7c4fba4 | blood | 8 | 1, 10 | ed9185e3-5b82-40c7-9824-b2141590c7f0 | e5f58829-1a66-40b5-a624-9046778e74f5 |  |
| S1-68b4a1f5c5cf<sup>†</sup> | blood | 4 | 1, 10, 100 | a72afd53-ab92-4511-88da-252fb0e26b9a | e1a9ca56-f2ee-435d-980a-4f49ab7a952b |  |
| S1-7c0f984d101f | blood | 8 | 1, 10, 100 | 436154da-bcf1-4130-9c8b-120ff9a888f2 | f7cecffa-00b4-4560-a29a-8ad626b8ee08 |  |
| S1-96ebcb274393 | blood | 6 | 1, 10, 100 | 0a839c4b-10d0-4d64-9272-684c49a2c8ba | ddfad306-714d-4cc0-9985-d9072820c530 |  |
| S1-9e4344d19df3<sup>†</sup> | blood | 7 | 1, 10, 100 | 77f9d7e9-5675-49c3-abed-ce02f39eef1b | d1e0e64d-6d2a-4a3e-b7f4-43ed909a9d9c |  |
| S1-d2a443bfea17 | blood | 10 | 1, 10, 100 | 03f821b4-87be-4ff4-b65a-b5fc00061da7 | bf325905-5e8e-42e3-933d-9a9053e9af80 |  |
| S1-f96121404035 | blood | 5 | 1, 10, 100 | 436154da-bcf1-4130-9c8b-120ff9a888f2 | ced320a1-29f3-47c1-a735-513c7084d508 |  |
| S1-71eb3b437503 | bone marrow | 8 | 1, 10, 100 | 793fdaec-5067-428a-a9db-ecefe135c945 | 26b5b4f6-828c-4791-b4a3-abb19e3b1952 |  |
| S1-8f109ef11057 | bone marrow | 5 | 1, 10 | e5f58829-1a66-40b5-a624-9046778e74f5 | 93eebe82-d8c3-41bc-a906-63b5b5f24a9d |  |
| S1-92c67fc37db4 | bone marrow | 2 | 1, 10 | 62ef75e4-cbea-454e-a0ce-998ec40223d3 | 2a0b02c0-fea6-47bd-92b9-9b03f5d2580c |  |
| S1-036c6e136472<sup>†</sup> | brain | 5 | 1, 10, 100 | c53573b2-eff4-4c5e-9ad0-b24d422dfd9b | b3ab2f02-ba90-4abf-87c2-f9d5bd850abc |  |
| S1-0a2e4a6c4327 | brain | 6 | 1, 10, 100 | ceb895f4-ff9f-403a-b7c3-187a9657ac2c | cec4ef8e-1e70-49a2-ae43-1e6bf1fd5978 | yes |
| S1-101e78d48bb1 | brain | 3 | 1, 10 | 91c8e321-566f-4f9d-b89e-3a164be654d5 | 0986e4cd-7a58-405d-9b91-4b199bb4124e |  |
| S1-300058540558 | brain | 3 | 1, 10 | 91c8e321-566f-4f9d-b89e-3a164be654d5 | 7c4552fd-8a6d-4da3-9854-2dfa8baca8bf |  |
| S1-3f7e6586a10a | brain | 6 | 1, 10, 100 | cae8bad0-39e9-4771-85a7-822b0e06de9f | 7c4552fd-8a6d-4da3-9854-2dfa8baca8bf |  |
| S1-43702c5b78cc<sup>†</sup> | brain | 9 | 1, 10, 100 | a66d41a7-f1de-4b70-b983-7a4b790a0d5d | 16876983-d454-43db-a8ec-77fafca9bf38 |  |
| S1-4e6d4d955daf | brain | 3 | 1, 10, 100 | 9d63fcf1-5ca0-4006-8d8f-872f3327dbe9 | 1b014f39-f202-45ae-bb7d-9286bddd8d8b |  |
| S1-50e2b74547be | brain | 5 | 1, 10, 100 | aee9c366-f2fb-470b-8937-577d5d87d3fc | d0941303-7ce3-4422-9249-cf31eb98c480 |  |
| S1-566d1f04fc0e | brain | 3 | 1, 10, 100 | 0d35c0fd-ef0b-4b70-bce6-645a4660e5fa | d0941303-7ce3-4422-9249-cf31eb98c480 |  |
| S1-b3e54585b164 | brain | 5 | 1, 10, 100 | c114c20f-1ef4-49a5-9c2e-d965787fb90c | ceb895f4-ff9f-403a-b7c3-187a9657ac2c |  |
| S1-c0cddfc92f25 | brain | 10 | 1, 10, 100 | cae8bad0-39e9-4771-85a7-822b0e06de9f | 16876983-d454-43db-a8ec-77fafca9bf38 |  |
| S1-dc36198275d1 | brain | 4 | 1, 10, 100 | aee9c366-f2fb-470b-8937-577d5d87d3fc | c53573b2-eff4-4c5e-9ad0-b24d422dfd9b |  |
| S1-f42787469d9c<sup>†</sup> | brain | 5 | 1, 10, 100 | 1b014f39-f202-45ae-bb7d-9286bddd8d8b | cec4ef8e-1e70-49a2-ae43-1e6bf1fd5978 | yes |
| S1-e6e0391ca436 | breast | 4 | 1, 10 | c9706a92-0e5f-46c1-96d8-20e42467f287 | 48259aa8-f168-4bf5-b797-af8e88da6637 |  |
| S1-abd17e90be20<sup>†</sup> | colon | 5 | 1, 10, 100 | a48f5033-3438-4550-8574-cdff3263fdfd | 33d19f34-87f5-455b-8ca5-9023a2e5453d |  |
| S1-b3b423e21c02 | colon | 10 | 1, 10 | 17481d16-ee44-49e5-bcf0-28c0780d8c4a | e33ffcd3-7cbf-4b8c-b0f4-85587ad5019a |  |
| S1-ef7edee5aed1<sup>†</sup> | colon | 4 | 1, 10, 100 | 60358420-6055-411d-ba4f-e8ac80682a2e | e33ffcd3-7cbf-4b8c-b0f4-85587ad5019a |  |
| S1-fbfe173fc1bc | endocrine gland | 3 | 1, 10 | 83ed3be8-4cb9-43e6-9aaa-3fbbf5d1bd3a | de13e3e2-23b6-40ed-a413-e9e12d7d3910 |  |
| S1-0f76df4919c1 | heart | 6 | 1, 10 | e75342a8-0f3b-4ec5-8ee1-245a23e0f7cb | 3116d060-0a8e-4767-99bb-e866badea1ed |  |
| S1-2d63fd6c4397 | heart | 2 | 1, 10, 100 | b52eb423-5d0d-4645-b217-e1c6d38b2e72 | e75342a8-0f3b-4ec5-8ee1-245a23e0f7cb |  |
| S1-c34d28cb340a | heart | 4 | 1, 10, 100 | b52eb423-5d0d-4645-b217-e1c6d38b2e72 | c114c20f-1ef4-49a5-9c2e-d965787fb90c |  |
| S1-6db88c2c0c26 | kidney | 5 | 1, 10, 100 | 0f528c8a-a25c-4840-8fa3-d156fa11086f | 981b0c87-76d0-4edf-b201-58c52b5cd2f0 |  |
| S1-98620ef320a1 | kidney | 7 | 1, 10 | 1df8c90d-d299-4b2e-a54d-a5a80f36e780 | 0f528c8a-a25c-4840-8fa3-d156fa11086f |  |
| S1-43a9bbcdd88e<sup>†</sup> | large intestine | 10 | 1, 10 | 4d82bd8e-8827-410b-8fc7-685b7dd92585 | 7f7fdf50-aa0e-4a6f-979c-53655cac9d5d |  |
| S1-10429dcc6a5b | liver | 6 | 1, 10 | 74e10dc4-cbb2-4605-a189-8a1cd8e44d8c | 059202e1-1f1b-483f-9151-f3a25a380c39 |  |
| S1-a62ccca1ee5f<sup>†</sup> | liver | 6 | 1, 10, 100 | b1a879f6-5638-48d3-8f64-f6592c1b1561 | 9a71db9e-687f-41f0-b88e-544eb1314ef6 | yes |
| S1-f32ad7659aaf | liver | 5 | 1, 10 | 74e10dc4-cbb2-4605-a189-8a1cd8e44d8c | 854c0855-23ad-4362-8b77-6b1639e7a9fc |  |
| S1-02eb1dc38333 | lung | 8 | 1, 10 | 03cdc7f4-bd08-49d0-a395-4487c0e5a168 | ec329aed-22bc-4d6e-8935-8282dcb1acac | yes |
| S1-174eaee290f6 | lung | 10 | 1, 10 | 2d2e2acd-dade-489f-a2da-6c11aa654028 | f86d6317-7215-409e-bfda-3f4ded3dadaa |  |
| S1-23f162371244 | lung | 10 | 1, 10 | 5d445965-6f1a-4b68-ba3a-b8f765155d3a | 30704a65-1b50-409b-9cf6-1f26bf644c99 |  |
| S1-41cff6f038b0 | lung | 3 | 1, 10 | 3f7c572c-cd73-4b51-a313-207c7f20f188 | 30704a65-1b50-409b-9cf6-1f26bf644c99 |  |
| S1-6e52343bf5e8<sup>†</sup> | lung | 8 | 1, 10 | 38833785-fac5-48fd-944a-0f62a4c23ed1 | 07e12576-b41b-4350-adfc-059bfc4328ea |  |
| S1-9531646321ad<sup>†</sup> | lung | 10 | 1, 10, 100 | 5d445965-6f1a-4b68-ba3a-b8f765155d3a | c1241244-b22d-483d-875b-75699efb9f3c |  |
| S1-966012850406 | lung | 10 | 1, 10, 100 | 6f6d381a-7701-4781-935c-db10d30de293 | ec329aed-22bc-4d6e-8935-8282dcb1acac |  |
| S1-a848f499f301<sup>†</sup> | lung | 5 | 1, 10, 100 | 9f29fcd0-7075-4420-bd61-e2ec1aebad89 | e276e3e2-197a-4524-abd1-a753a48dc33a |  |
| S1-b680d84dd0af | lung | 9 | 1, 10, 100 | 4d74781b-8186-4c9a-b659-ff4dc4601d91 | 03cdc7f4-bd08-49d0-a395-4487c0e5a168 | yes |
| S1-cdfa4521204d | lung | 5 | 1, 10 | f86d6317-7215-409e-bfda-3f4ded3dadaa | 9f29fcd0-7075-4420-bd61-e2ec1aebad89 |  |
| S1-f60798cc2444 | lymph node | 10 | 1, 10, 100 | cc431242-35ea-41e1-a100-41e0dec2665b | 131c68c1-c457-4e3b-88bc-92c4e43ed680 |  |
| S1-8712d5110e36<sup>†</sup> | musculature | 7 | 1, 10 | 2d40e6a7-f2fd-49ba-9db9-6b97e4c6dad5 | 854c0855-23ad-4362-8b77-6b1639e7a9fc | yes |
| S1-50f6ee1cd178 | ovary | 2 | 1, 10, 100 | 2902f08c-f83c-470e-a541-e463e25e5058 | d36ca85c-3e8b-444c-ba3e-a645040c6185 |  |
| S1-75193d0cd2ef | placenta | 5 | 1, 10, 100 | a9254216-6cd8-4186-b32c-349363777584 | 5f80428b-222d-450b-a7de-a408186ceb86 |  |
| S1-e21bc0e81497 | placenta | 5 | 1, 10, 100 | e2c257e7-6f79-487c-b81c-39451cd4ab3c | 5f80428b-222d-450b-a7de-a408186ceb86 |  |
| S1-f7637d25abd1<sup>†</sup> | respiratory system | 10 | 1, 10, 100 | c1241244-b22d-483d-875b-75699efb9f3c | 4f30b962-d49b-4624-a233-64f048cf8632 |  |
| S1-0fe5d814185c | skin of body | 5 | 1, 10 | c353707f-09a4-4f12-92a0-cb741e57e5f0 | b1a879f6-5638-48d3-8f64-f6592c1b1561 |  |
| S1-6cfab66b3afd | skin of body | 2 | 1, 10 | c353707f-09a4-4f12-92a0-cb741e57e5f0 | 43d4bb39-21af-4d05-b973-4c1fed7b916c |  |
| S1-83b875c6b842 | skin of body | 2 | 1, 10, 100 | 43d4bb39-21af-4d05-b973-4c1fed7b916c | 73f82ac8-15cc-4fcd-87f8-5683723fce7f |  |
| S1-2a3fb4ea3b86<sup>†</sup> | small intestine | 10 | 1, 10 | 17481d16-ee44-49e5-bcf0-28c0780d8c4a | 7f7fdf50-aa0e-4a6f-979c-53655cac9d5d |  |
| S1-45cd4f972704 | small intestine | 3 | 1, 10, 100 | dfc09a93-bce0-4c77-893d-e153d1b7f9fa | 7651ac1a-f947-463a-9223-a9e408a41989 |  |
| S1-91dc4fefe9cf<sup>†</sup> | small intestine | 10 | 1, 10, 100 | 5c868b6f-62c5-4532-9d7f-a346ad4b50a7 | f11cb29c-b546-4738-9bd8-66ea621a7bd5 |  |
| S1-b8904729ee4e | small intestine | 7 | 1, 10, 100 | 5c868b6f-62c5-4532-9d7f-a346ad4b50a7 | dfc09a93-bce0-4c77-893d-e153d1b7f9fa |  |
| S1-db1436b523ee<sup>†</sup> | stomach | 10 | 1, 10, 100 | a18474f4-ff1e-4864-af69-270b956cee5b | f11cb29c-b546-4738-9bd8-66ea621a7bd5 |  |

**Supplementary Table 4.** Post-cutoff and new-donor tasks. Post cutoff, query collections released after the corpus cutoff of every evaluated foundation model. Sound Life, one cohort collection (young adult males, CMV-negative) split by donor into three folds at two label levels, so that query donors are new. Columns as in Supplementary Table 3

| Task | Set | Tissue | Budgets | Support collection | Query collection | Calib. |
|---|---|---|---|---|---|---|
| S2PC-0569d0bf6687 | post cutoff | brain | 1, 10, 100 | 854c0855-23ad-4362-8b77-6b1639e7a9fc | 4624894f-6cf7-45d2-91ff-51fff9da9f13 |  |
| S2PC-d28e9bbf808b | post cutoff | brain | 1, 10, 100 | d0941303-7ce3-4422-9249-cf31eb98c480 | 0986e4cd-7a58-405d-9b91-4b199bb4124e |  |
| S2PC-443f078868e4 | post cutoff | brain | 1, 10, 100 | 0986e4cd-7a58-405d-9b91-4b199bb4124e | 0e9fd1d3-ef4c-47c6-a2e4-ef4bfadf7c79 |  |
| S2PC-f4b360cd521a | post cutoff | lung | 1, 10, 100 | f86d6317-7215-409e-bfda-3f4ded3dadaa | e276e3e2-197a-4524-abd1-a753a48dc33a |  |
| S2PC-632dc3abc940 | post cutoff | brain | 1, 10, 100 | f406a653-c079-4bf9-aab6-85846c27571d | 4624894f-6cf7-45d2-91ff-51fff9da9f13 |  |
| S2PC-fea22df986e8 | post cutoff | liver | 1, 10, 100 | 854c0855-23ad-4362-8b77-6b1639e7a9fc | 9a71db9e-687f-41f0-b88e-544eb1314ef6 | yes |
| S2PC-e629864e98f5 | post cutoff | colon | 1, 10, 100 | f11cb29c-b546-4738-9bd8-66ea621a7bd5 | 3b8b7fec-ed65-4483-9579-9f98f5a93a74 |  |
| S2PC-fb65dea92d9c | post cutoff | colon | 1, 10 | 17481d16-ee44-49e5-bcf0-28c0780d8c4a | 3b8b7fec-ed65-4483-9579-9f98f5a93a74 |  |
| S2PC-d1bd3dc5da98 | post cutoff | brain | 1, 10, 100 | 22ccff12-9a18-4b01-ba10-302df57a01f8 | 0e9fd1d3-ef4c-47c6-a2e4-ef4bfadf7c79 |  |
| S2SL-l1-f0 | Sound Life | – | 1, 10, 100 | e9360edf-b0b7-4e01-bce8-e596814f13e7 | e9360edf-b0b7-4e01-bce8-e596814f13e7 |  |
| S2SL-l1-f1 | Sound Life | – | 1, 10, 100 | e9360edf-b0b7-4e01-bce8-e596814f13e7 | e9360edf-b0b7-4e01-bce8-e596814f13e7 |  |
| S2SL-l1-f2 | Sound Life | – | 1, 10, 100 | e9360edf-b0b7-4e01-bce8-e596814f13e7 | e9360edf-b0b7-4e01-bce8-e596814f13e7 |  |
| S2SL-l2-f0 | Sound Life | – | 1, 10, 100 | e9360edf-b0b7-4e01-bce8-e596814f13e7 | e9360edf-b0b7-4e01-bce8-e596814f13e7 |  |
| S2SL-l2-f1 | Sound Life | – | 1, 10, 100 | e9360edf-b0b7-4e01-bce8-e596814f13e7 | e9360edf-b0b7-4e01-bce8-e596814f13e7 |  |
| S2SL-l2-f2 | Sound Life | – | 1, 10, 100 | e9360edf-b0b7-4e01-bce8-e596814f13e7 | e9360edf-b0b7-4e01-bce8-e596814f13e7 |  |

**Supplementary Table 5.**
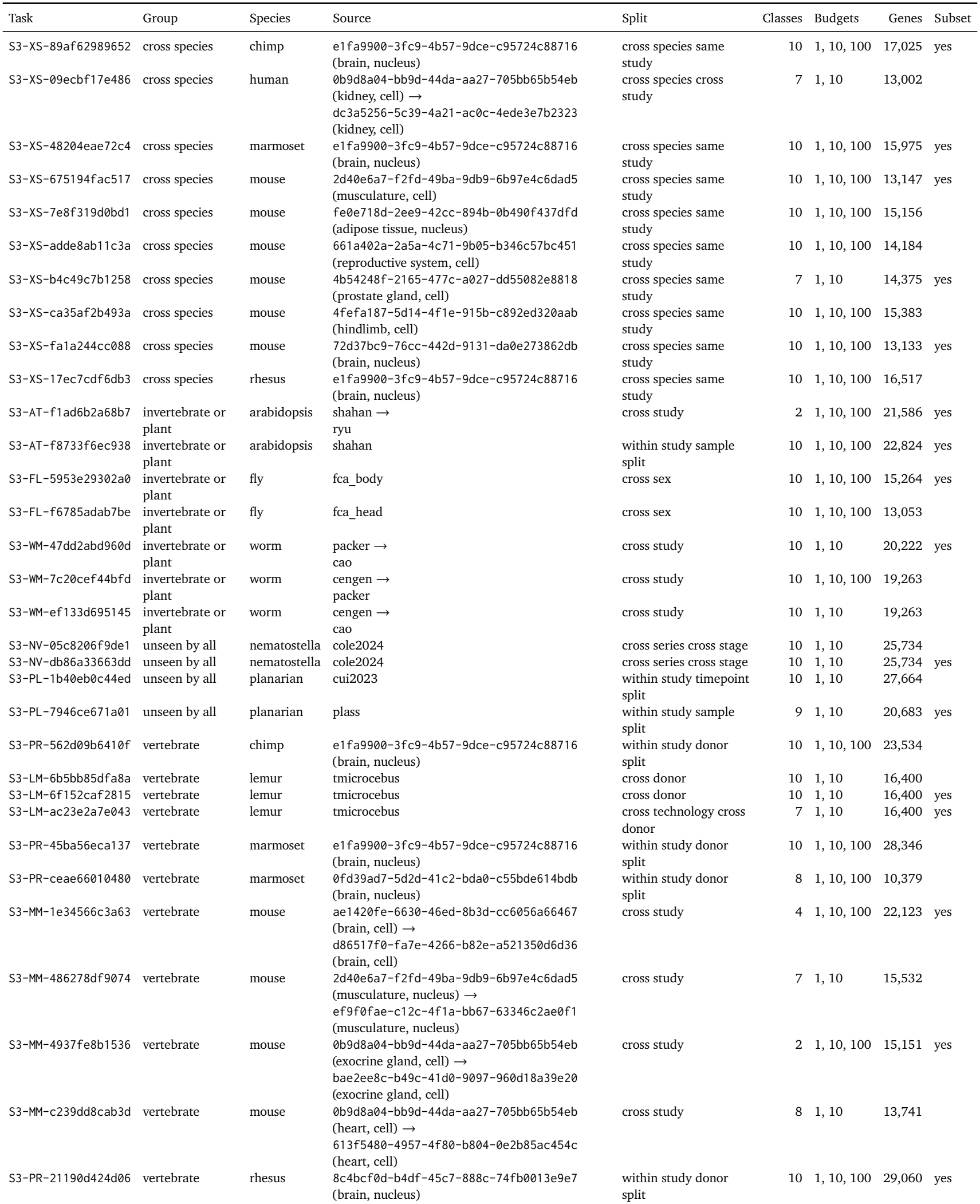
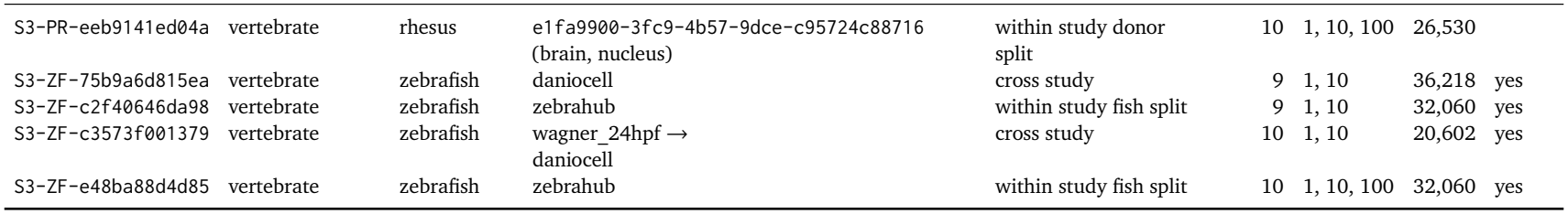
Species tasks: cell typing across 12 species. Group, task group (cross species: support and query cells from different species of one study). Source, CELLxGENE collection (tissue, suspension) or published atlas of the support and query cells (tmicrocebus ^57^, fca_body and fca_head ^60^, cengen ^64^, packer ^65^, cao ^66^, shahan ^58^, ryu ^59^, daniocell ^62,63^, zebrahub ^61^, wagner_24hpf ^71^, cole2024 ^67,68^, plass ^69^ and cui2023 ^70^). Split, how support and query cells were separated. Genes, number of genes of the task. Subset, the 20 tasks of the prior-effect comparison

| Task | Group | Species | Source | Split | Classes | Budgets | Genes | Subset |
|---|---|---|---|---|---|---|---|---|
| S3-XS-89af62989652 | cross species | chimp | e1fa9900-3fc9-4b57-9dce-c95724c88716 (brain, nucleus) | cross species same study | 10 | 1, 10, 100 | 17,025 | yes |
| S3-XS-09ecbf17e486 | cross species | human | 0b9d8a04-bb9d-44da-aa27-705bb65b54eb (kidney, cell) →<br>dc3a5256-5c39-4a21-ac0c-4ede3e7b2323 (kidney, cell) | cross species cross study | 7 | 1, 10 | 13,002 |  |
| S3-XS-48204eae72c4 | cross species | marmoset | e1fa9900-3fc9-4b57-9dce-c95724c88716 (brain, nucleus) | cross species same study | 10 | 1, 10, 100 | 15,975 | yes |
| S3-XS-675194fac517 | cross species | mouse | 2d40e6a7-f2fd-49ba-9db9-6b97e4c6dad5 (musculature, cell) | cross species same study | 10 | 1, 10, 100 | 13,147 | yes |
| S3-XS-7e8f319d0bd1 | cross species | mouse | fe0e718d-2ee9-42cc-894b-0b490f437dfd (adipose tissue, nucleus) | cross species same study | 10 | 1, 10, 100 | 15,156 |  |
| S3-XS-adde8ab11c3a | cross species | mouse | 661a402a-2a5a-4c71-9b05-b346c57bc451 (reproductive system, cell) | cross species same study | 10 | 1, 10, 100 | 14,184 |  |
| S3-XS-b4c49c7b1258 | cross species | mouse | 4b54248f-2165-477c-a027-dd55082e8818 (prostate gland, cell) | cross species same study | 7 | 1, 10 | 14,375 | yes |
| S3-XS-ca35af2b493a | cross species | mouse | 4fefa187-5d14-4f1e-915b-c892ed320aab (hindlimb, cell) | cross species same study | 10 | 1, 10, 100 | 15,383 |  |
| S3-XS-fa1a244cc088 | cross species | mouse | 72d37bc9-76cc-442d-9131-da0e273862db (brain, nucleus) | cross species same study | 10 | 1, 10, 100 | 13,133 | yes |
| S3-XS-17ec7cdf6db3 | cross species | rhesus | e1fa9900-3fc9-4b57-9dce-c95724c88716 (brain, nucleus) | cross species same study | 10 | 1, 10, 100 | 16,517 |  |
| S3-AT-f1ad6b2a68b7 | invertebrate or plant | arabidopsis | shahan →<br>ryu | cross study | 2 | 1, 10, 100 | 21,586 | yes |
| S3-AT-f8733f6ec938 | invertebrate or plant | arabidopsis | shahan | within study sample split | 10 | 1, 10, 100 | 22,824 | yes |
| S3-FL-5953e29302a0 | invertebrate or plant | fly | fca_body | cross sex | 10 | 1, 10, 100 | 15,264 | yes |
| S3-FL-f6785adab7be | invertebrate or plant | fly | fca_head | cross sex | 10 | 1, 10, 100 | 13,053 |  |
| S3-WM-47dd2abd960d | invertebrate or plant | worm | packer →<br>cao | cross study | 10 | 1, 10 | 20,222 | yes |
| S3-WM-7c20cef44bfd | invertebrate or plant | worm | cengen →<br>packer | cross study | 10 | 1, 10, 100 | 19,263 |  |
| S3-WM-ef133d695145 | invertebrate or plant | worm | cengen →<br>cao | cross study | 10 | 1, 10 | 19,263 |  |
| S3-NV-05c8206f9de1 | unseen by all | nematostella | cole2024 | cross series cross stage | 10 | 1, 10 | 25,734 |  |
| S3-NV-db86a33663dd | unseen by all | nematostella | cole2024 | cross series cross stage | 10 | 1, 10 | 25,734 | yes |
| S3-PL-1b40eb0c44ed | unseen by all | planarian | cui2023 | within study timepoint split | 10 | 1, 10 | 27,664 |  |
| S3-PL-7946ce671a01 | unseen by all | planarian | plass | within study sample split | 9 | 1, 10 | 20,683 | yes |
| S3-PR-562d09b6410f | vertebrate | chimp | e1fa9900-3fc9-4b57-9dce-c95724c88716 (brain, nucleus) | within study donor split | 10 | 1, 10, 100 | 23,534 |  |
| S3-LM-6b5bb85dfa8a | vertebrate | lemur | tmicrocebus | cross donor | 10 | 1, 10 | 16,400 |  |
| S3-LM-6f152caf2815 | vertebrate | lemur | tmicrocebus | cross donor | 10 | 1, 10 | 16,400 | yes |
| S3-LM-ac23e2a7e043 | vertebrate | lemur | tmicrocebus | cross technology cross donor | 7 | 1, 10 | 16,400 | yes |
| S3-PR-45ba56eca137 | vertebrate | marmoset | e1fa9900-3fc9-4b57-9dce-c95724c88716 (brain, nucleus) | within study donor split | 10 | 1, 10, 100 | 28,346 |  |
| S3-PR-ceae66010480 | vertebrate | marmoset | 0fd39ad7-5d2d-41c2-bda0-c55bde614bdb (brain, nucleus) | within study donor split | 8 | 1, 10, 100 | 10,379 |  |
| S3-MM-1e34566c3a63 | vertebrate | mouse | ae1420fe-6630-46ed-8b3d-cc6056a66467 (brain, cell) →<br>d86517f0-fa7e-4266-b82e-a521350d6d36 (brain, cell) | cross study | 4 | 1, 10, 100 | 22,123 | yes |
| S3-MM-486278df9074 | vertebrate | mouse | 2d40e6a7-f2fd-49ba-9db9-6b97e4c6dad5 (musculature, nucleus) →<br>ef9f0fae-c12c-4f1a-bb67-63346c2ae0f1 (musculature, nucleus) | cross study | 7 | 1, 10 | 15,532 |  |
| S3-MM-4937fe8b1536 | vertebrate | mouse | 0b9d8a04-bb9d-44da-aa27-705bb65b54eb (exocrine gland, cell) →<br>bae2ee8c-b49c-41d0-9097-960d18a39e20 (exocrine gland, cell) | cross study | 2 | 1, 10, 100 | 15,151 | yes |
| S3-MM-c239dd8cab3d | vertebrate | mouse | 0b9d8a04-bb9d-44da-aa27-705bb65b54eb (heart, cell) →<br>613f5480-4957-4f80-b804-0e2b85ac454c (heart, cell) | cross study | 8 | 1, 10 | 13,741 |  |
| S3-PR-21190d424d06 | vertebrate | rhesus | 8c4bcf0d-b4df-45c7-888c-74fb0013e9e7 (brain, nucleus) | within study donor split | 10 | 1, 10, 100 | 29,060 | yes |
| S3-PR-eeb9141ed04a | vertebrate | rhesus | e1fa9900-3fc9-4b57-9dce-c95724c88716 (brain, nucleus) | within study donor split | 10 | 1, 10, 100 | 26,530 |  |
| S3-ZF-75b9a6d815ea | vertebrate | zebrafish | daniocell | cross study | 9 | 1, 10 | 36,218 | yes |
| S3-ZF-c2f40646da98 | vertebrate | zebrafish | zebrahub | within study fish split | 9 | 1, 10 | 32,060 | yes |
| S3-ZF-c3573f001379 | vertebrate | zebrafish | wagner_24hpf →<br>daniocell | cross study | 10 | 1, 10 | 20,602 | yes |
| S3-ZF-e48ba88d4d85 | vertebrate | zebrafish | zebrahub | within study fish split | 10 | 1, 10, 100 | 32,060 | yes |

**Supplementary Table 6.** Keyword tables of the species tasks. Zebrafish task `S3-ZF-c3573f001379` (support: the 24-hpf atlas of Wagner et al. ^71^, query: Daniocell ^62^): each Daniocell tissue with the Wagner clusters assigned to it, with their cells. Unlisted clusters are left out, and the primordial germ cells (pgc), pronephros and muscle rows (asterisk) had fewer than 20 support cells and are not classes of the task. Planarian tasks ^69,70^: each broad class with its keywords. A label takes the class of the first keyword it contains, in the order listed, and labels without a keyword are left out. The other species tasks use the Cell Ontology (release 2026-03-26), the Plant Ontology (release 2026-01-09), the fly anatomy ontology (release 2026-10-01) or the zebrafish anatomy ontology (release 2026-07-16), or the labels of their atlas (Methods)

| Class | Assigned labels |
|---|---|
| *Zebrafish: Daniocell tissue, Wagner et al. 24-hpf clusters (cells)* |  |
| neural | neural - diencephalon (203), neural - diencephalon posterior (46), neural - dorsal hindbrain (667), neural - hindbrain gsx1 (245), neural - hindbrain roofplate (37), neural - midbrain (1,211), neural - midbrain ventral nkx6.2 (191), neural - posterior ventral nkx6.2 (146), neural - telencephalon (351), neural - ventral hindbrain (911) |
| eye | lens (14), optic cup (772), retina pigmented epithelium (37) |
| hematopoietic | endothelial (127), endothelial - posterior (53), erythroid (506), leukocyte (13) |
| epidermis | epidermal - acbd7 (2), epidermal - and1 (26), epidermal - anterior (75), epidermal - atp1a1a.2 (38), epidermal - col7a1l (60), epidermal - grhl3 (12), epidermal - kera (24), epidermal - muc5ac (17), epidermal - prr15la (24), epidermal - rbp4 (35), epidermal - s100a11 (8), pharyngeal pouch (53) |
| endoderm | endoderm (64) |
| pigment | neural crest - iridoblast (5), neural crest - melanoblast (23), neural crest - xanthophore (27) |
| axial | hatching gland (32), notocord (3) |
| otic | otic placode (33) |
| ionocytes | ionocyte - ca2 (31) |
| periderm | periderm (22) |
| pgc* | germline (9) |
| pronephros* | pronephric duct (8) |
| muscle* | muscle - myl1 (2), muscle - myl10 (2) |
| *Planarian: broad class, keywords (lower case, first match wins)* |  |
| neoblast | neoblast |
| epidermal | epiderm |
| muscle | muscle |
| neural | neur, chat, gaba, glia |
| intestine | gut, phagocyt, goblet, intestin |
| parenchymal | parenchym |
| pharynx | pharyn |
| protonephridia | protonephrid |
| pigment | pigment |
| secretory | secretory |
| cathepsin+ | cathepsin |

**Supplementary Table 7.** Base tasks beyond cell type. Variants, gene masks evaluated (masked: perturbation targets or sex-chromosome genes removed). Records, evaluated task records including support compositions and variants

| Base task | Family | Species | Endpoint | Label | Variants | Records |
|---|---|---|---|---|---|---|
| S4-ADNC-ALL | donor phenotype | human | donor AUROC | SEA-AD MTG ADNC High vs Not AD, all nuclei | – | 10 |
| S4-ADNC-MG | donor phenotype | human | donor AUROC | SEA-AD MTG ADNC High vs Not AD, microglia | – | 10 |
| S4-AGE-SEAAD | age group | human | donor AUROC | SEA-AD MTG age at death 90+ vs 65-77, all nuclei | – | 10 |
| S4-AGE-TMS-1 | age group | mouse | donor AUROC | Tabula Muris Senis droplet, lung: old (18-30 months) vs young (3 months) | – | 10 |
| S4-PERT-REPLOGLE-K562-1 | perturbation | human | balanced accuracy | Replogle 2022 K562 CRISPRi target identity, task 1 (10 targets) | masked, unmasked | 2 |
| S4-PERT-REPLOGLE-K562-2 | perturbation | human | balanced accuracy | Replogle 2022 K562 CRISPRi target identity, task 2 (10 targets) | masked, unmasked | 2 |
| S4-PERT-REPLOGLE-RPE1-1 | perturbation | human | balanced accuracy | Replogle 2022 RPE1 CRISPRi target identity, task 1 (10 targets) | masked, unmasked | 2 |
| S4-PERT-REPLOGLE-RPE1-2 | perturbation | human | balanced accuracy | Replogle 2022 RPE1 CRISPRi target identity, task 2 (10 targets) | masked, unmasked | 2 |
| S4-PERT-SCIPLEX3-A549 | perturbation | human | balanced accuracy | sci-Plex3 A549 drug identity at 10 *µ*M, 24 h, cross-plate (rep1 plates → rep2 plates) | – | 1 |
| S4-PERT-SCIPLEX3-K562 | perturbation | human | balanced accuracy | sci-Plex3 K562 drug identity at 10 *µ*M, 24 h, cross-plate (rep1 plates → rep2 plates) | – | 1 |
| S4-PERT-SCIPLEX3-MCF7 | perturbation | human | balanced accuracy | sci-Plex3 MCF7 drug identity at 10 *µ*M, 24 h, cross-plate (rep1 plates → rep2 plates) | – | 1 |
| S4-STAGE-ZF-1 | developmental stage | zebrafish | balanced accuracy | zebrafish developmental stage, cross-study: Zebrahub v1<sup>61</sup> (figshare 20510367) (support) → Daniocell 10x<sup>62</sup> (GSE223922) (query) | – | 1 |
| S4-T2-COMBAT | donor phenotype | human | donor AUROC | COMBAT COVID-19 vs healthy, PBMC | – | 10 |
| S4-T2-PEREZ | donor phenotype | human | donor AUROC | Perez 2022 SLE vs healthy, PBMC | – | 10 |
| S4-T2-POOL-1 | donor phenotype | human | donor AUROC | heart failure vs normal, heart (nucleus), collection 8c782494 | – | 10 |
| S4-T2-POOL-2 | donor phenotype | human | donor AUROC | type 2 diabetes mellitus vs normal, pancreas (cell), collection 58e85c2f | – | 10 |
| S4-T2-POOL-3 | donor phenotype | human | donor AUROC | chronic obstructive pulmonary disease vs normal, lung (cell), collection dc4cd1f7 | – | 10 |
| S4-T2-YOSHIDA | donor phenotype | human | donor AUROC | Yoshida 2022 COVID-19 vs healthy, PBMC | – | 10 |
| S4-T3W-1 | sex | human | donor AUROC | sex, within-study: skin of body, collection 61e422dd (melanoma, cell) | masked, unmasked | 20 |
| S4-T3W-2 | sex | human | donor AUROC | sex, within-study: brain, collection f406a653 (normal, nucleus) | masked, unmasked | 20 |
| S4-T3X-1 | sex | human | donor AUROC | sex, cross-study: blood, 8f126edf → 5542eeb0 (normal) | masked, unmasked | 2 |
| S4-T3X-2 | sex | human | donor AUROC | sex, cross-study: brain, ad2149fc → 854c0855 (normal) | masked, unmasked | 2 |
| S4-T3X-3 | sex | human | donor AUROC | sex, cross-study: lung, f86d6317 → cc431242 (normal) | masked, unmasked | 2 |
| S4-T3X-4 | sex | human | donor AUROC | sex, cross-study: eye, 0f7d022a → 7855daa4 (normal) | masked, unmasked | 2 |

**Supplementary Table 8.** Atlases for atlas plausibility (Held-out) and for calibrating the technical-noise stack (Calibration, the noise-calibration atlases), with CELLxGENE dataset identifiers. None entered scPFN’s training. Evaluation, suites whose support or query cells come from the same dataset (6 of the cross-study tasks, 1 of the post-cutoff tasks and 3 of the species tasks). These atlases contributed aggregate statistics only

| Set | Dataset | Title | Tissues | Assay | Donors | Cells | Evaluation |
|---|---|---|---|---|---|---|---|
| Calibration | 1e4214ce-7347-4ec7-97b3-fcf7c1938e8b | Lung cancer 4 patients archival FFPE samples profiling with Chromium FLEX | lung parenchyma | 10x Next GEM Flex v1 | 4 | 35,954 | – |
| Calibration | 535e9336-2d8d-43c3-944d-bcbebe20df8a | Human Male | gonad | 10x 5’ v1, 10x 5’ v2 | 21 | 133,811 | Species |
| Calibration | 19e46756-9100-4e01-8b0e-23b557558a4c | Single Cell Sequencing of Human PBMCs in Clonal Hematopoeisis of Indeterminant Potential | blood | 10x 3’ v3 | 24 | 66,985 | – |
| Calibration | fb90c70d-5917-4d03-920b-c78b230b51e5 | Programmed cycle-induced endometrial perturbations do not independently influence angiogenic imbalance or hypertensive disorders in pregnancy | endometrium | 10x Next GEM Flex v1 | 16 | 93,064 | – |
| Calibration | 02792605-4760-4023-82ad-40fc4458a5db | All cells types from scRNA-seq of human primary sclerosing cholangitis patients and healthy controls | caudate lobe of liver | 10x 5’ v1, 10x 5’ v2 | 16 | 65,396 | – |
| Calibration | b62f728b-a7eb-4889-8162-b3d457de93b9 | Combined human neural dataset | neural tube | 10x 3’ v3 | 4 | 43,485 | – |
| Calibration | 68b6114f-e990-4033-bfb3-c35536633aaa | Stromal cell diversity associated with immune evasion in human triple-negative breast cancer | mammary gland connective tissue | 10x 3’ v2 | 5 | 24,271 | – |
| Calibration | 0bbf93aa-2d3a-420f-95a1-26fe384024cb | Human liver cells (enriched for immune cells) | liver | 10x 3’ v3 | 6 | 32,900 | Cross-study, post-cutoff |
| Calibration | 4b6af54a-4a21-46e0-bc8d-673c0561a836 | non-immune cells | alveolus of lung | 10x 3’ v3 | 6 | 18,386 | Cross-study |
| Calibration | b796f27e-e191-4f2d-b40c-e6ac58163b4e | adult human skin cells of health and psoriasis vulgaris | skin of body | 10x 3’ v3 | 6 | 24,126 | – |
| Held-out | fb5eeccf-3c2a-473c-b6e3-7a1dda18d42d | scRNA-seq bladder atlas dataset | dome of urinary bladder, neck of urinary bladder, ureteral orifice, ureterovesical junction | 10x 3’ v3 | 5 | 64,981 | – |
| Held-out | c893ddc3-f25b-45e2-8c9e-155918b4261c | Transcriptional responses of the human dorsal striatum in opioid use disorder implicates cell type-specifc programs | caudate nucleus, putamen | 10x 3’ v3 | 12 | 98,848 | Cross-study |
| Held-out | cdbff22b-a287-460d-afae-7b497e403491 | Bone Marrow Reference | bone marrow cavity | 10x 3’ v2, 10x 3’ v3 | 31 | 117,308 | – |
| Held-out | b07fb54c-d7ad-4995-8bb0-8f3d8611cabe | Esophagus Epithelium | epithelium of esophagus | 10x 3’ v2 | 6 | 87,947 | – |
| Held-out | b3c9904b-2ffd-4038-8620-ee1c5b072e9c | Human muscle cells and nuclei | intercostal muscle | 10x 3’ v2, 10x 3’ v3 | 17 | 183,161 | Cross-study, species |

**Supplementary Table 9.** Prior ablations (Supplementary Methods). Paired differences in percentage points of balanced accuracy (donor AUROC × 100 for donor phenotypes) on the cases of the main evaluation, with 95% intervals from the cluster bootstrap by query collection for the cross-study tasks, the species tasks and the tasks beyond cell type and *t* intervals over cases for the core, kidney and cortex panels. Available, the mean over the budgets each task has. Cortex, unmeasured genes removed, the change when the genes that any study did not measure are removed, minus the comparator’s change

| Endpoint | Control | Study observation | Large studies | Wide panels | Combined |
|---|---|---|---|---|---|
| *Against the reference model* |  |  |  |  |  |
| Cross-study, 1 cell per class | 0.3 (0.1–0.5) | −4.5 (−5.4 to −3.5) | 0.9 (0.5–1.3) | 0.6 (0.3–0.9) | −4.2 (−5.1 to −3.4) |
| Cross-study, 10 cells per class | 0.0 (−0.4 to 0.3) | −2.7 (−4.6 to −1.0) | −0.1 (−0.2 to 0.0) | 0.0 (−0.3 to 0.2) | 0.1 (−1.0 to 1.2) |
| Cross-study, 100 cells per class | 0.1 (0.0–0.3) | −3.3 (−5.3 to −1.4) | 0.0 (−0.1 to 0.1) | 0.1 (−0.1 to 0.2) | −0.3 (−1.3 to 0.8) |
| Cross-study, available budgets | 0.1 (−0.1 to 0.3) | −3.6 (−4.6 to −2.7) | 0.3 (0.1–0.4) | 0.2 (0.0–0.4) | −1.7 (−2.3 to −1.2) |
| Species, available budgets | 0.3 (0.1–0.6) | −1.8 (−3.2 to −0.3) | 0.1 (−0.2 to 0.3) | 0.3 (0.1–0.5) | −0.6 (−1.5 to 0.6) |
| Donor phenotypes | −0.2 (−0.8 to 0.4) | −3.1 (−5.8 to −0.6) | −0.2 (−0.9 to 0.2) | −0.4 (−1.3 to 0.4) | −0.5 (−2.1 to 0.9) |
| Perturbation identity | 0.1 (−0.2 to 0.5) | −5.2 (−5.6 to −4.8) | 0.3 (0.1–0.6) | 0.4 (−0.2 to 1.1) | −1.0 (−1.1 to −1.0) |
| Core panels | −0.1 (−0.2 to 0.0) | −3.4 (−3.7 to −3.0) | 0.0 (−0.2 to 0.1) | 0.0 (−0.1 to 0.1) | −1.5 (−1.7 to −1.2) |
| Kidney panels | −3.1 (−6.3 to 0.1) | −4.3 (−7.5 to −1.2) | −0.3 (−1.4 to 0.7) | −3.1 (−6.0 to −0.1) | −3.0 (−6.0 to 0.0) |
| Cortex, unmeasured genes removed | −0.2 (−0.4 to 0.0) | 0.0 (−0.6 to 0.6) | −0.2 (−0.5 to 0.2) | −0.3 (−0.5 to 0.0) | −0.2 (−0.7 to 0.2) |
| *Against the control* |  |  |  |  |  |
| Cross-study, 1 cell per class | – | −4.8 (−5.7 to −3.8) | 0.6 (0.3–0.9) | 0.3 (0.1–0.5) | −4.5 (−5.4 to −3.7) |
| Cross-study, 10 cells per class | – | −2.6 (−4.3 to −1.2) | −0.1 (−0.4 to 0.3) | 0.0 (−0.1 to 0.2) | 0.2 (−0.8 to 1.0) |
| Cross-study, 100 cells per class | – | −3.4 (−5.4 to −1.6) | −0.1 (−0.3 to 0.0) | −0.1 (−0.2 to 0.0) | −0.5 (−1.3 to 0.5) |
| Cross-study, available budgets | – | −3.7 (−4.6 to −2.9) | 0.2 (0.0–0.3) | 0.1 (0.0 to 0.2) | −1.9 (−2.4 to −1.3) |
| Species, available budgets | – | −2.2 (−3.5 to −0.8) | −0.2 (−0.6 to 0.1) | 0.0 (−0.2 to 0.1) | −0.9 (−1.8 to 0.1) |
| Donor phenotypes | – | −2.9 (−5.6 to −0.2) | 0.0 (−0.7 to 0.5) | −0.1 (−0.7 to 0.2) | −0.3 (−1.5 to 0.8) |
| Perturbation identity | – | −5.4 (−5.4 to −5.3) | 0.2 (0.0–0.3) | 0.2 (0.0 to 0.6) | −1.2 (−1.5 to −0.9) |
| Core panels | – | −3.3 (−3.6 to −2.9) | 0.0 (−0.1 to 0.2) | 0.1 (0.0 to 0.1) | −1.4 (−1.7 to −1.2) |
| Kidney panels | – | −1.3 (−3.7 to 1.1) | 2.7 (−0.3 to 5.8) | 0.0 (−1.2 to 1.2) | 0.1 (−2.5 to 2.6) |
| Cortex, unmeasured genes removed | – | 0.2 (−0.5 to 0.8) | 0.0 (−0.3 to 0.4) | −0.1 (−0.3 to 0.1) | 0.0 (−0.5 to 0.4) |

**Supplementary Table 10.**
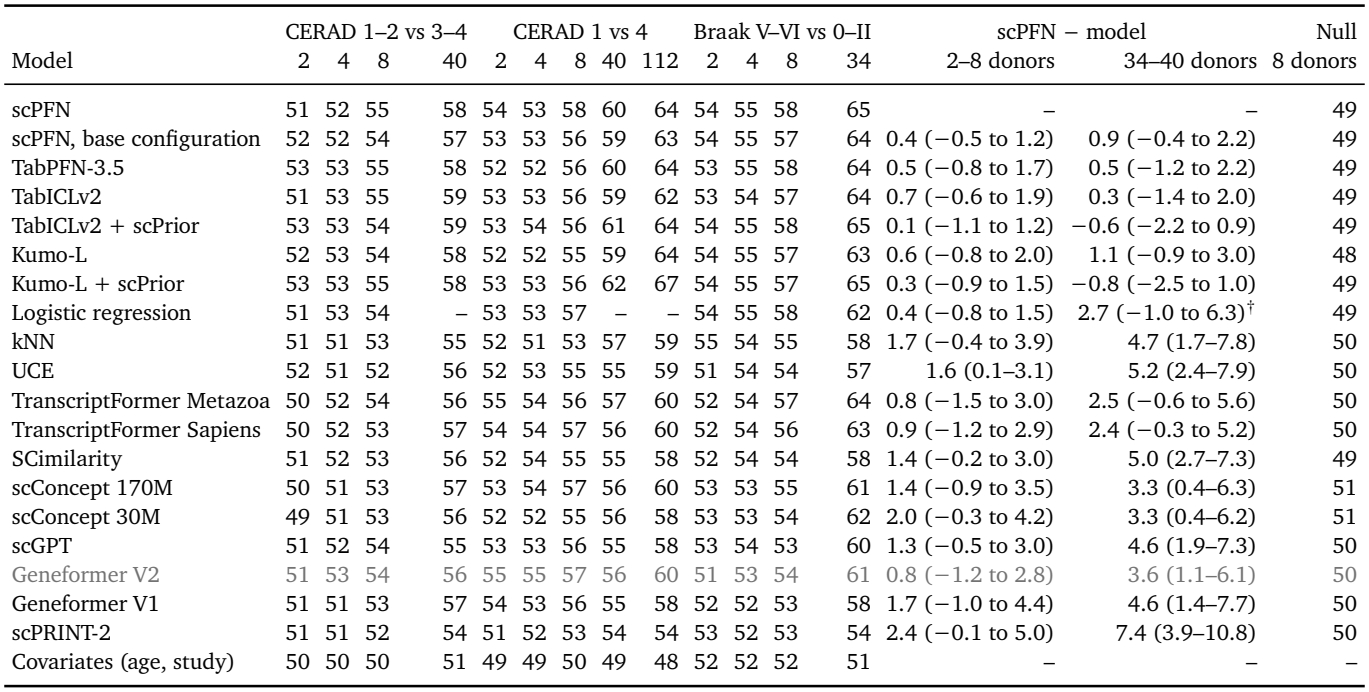
ROSMAP benchmark (see Methods and Supplementary Methods). Donor AUROC × 100 (rounded to integers) per model, endpoint and number of support donors per class, averaged over three cell types (microglia, oligodendrocytes and L2/3 intratelencephalic neurons) and ten splits with donor-disjoint support and query. scPFN − model: paired difference over the nine endpoint × cell-type tasks, averaged over 2, 4 and 8 donors per class or with 34–40, with 95% intervals from a donor × split bootstrap. A task in which a model returned no output for a split is excluded from its comparison (^†^logistic regression with 34–40 donors is compared on the four tasks it completed in every split: Braak V–VI vs 0–II in all three cell types and CERAD 1 vs 4 in oligodendrocytes), and its mean is not shown where a cell type lacks a split. Null: support labels permuted between donors within sex, 8 donors per class, mean over the nine tasks. Covariates: logistic regression on donor age and study. scPFN, base configuration: the same architecture without the gene–gene operator, trained in the base configuration of scPrior alone. Gray: the query held donors of a study in the model’s pretraining corpus

|  | CERAD 1–2 vs 3–4 |  |  |  | CERAD 1 vs 4 |  |  |  |  | Braak V–VI vs 0–II |  |  |  | scPFN − model |  | Null |
| Model | 2 | 4 | 8 | 40 | 2 | 4 | 8 | 40 | 112 | 2 | 4 | 8 | 34 | 2–8 donors | 34–40 donors | 8 donors |
|---|---|---|---|---|---|---|---|---|---|---|---|---|---|---|---|---|
| scPFN | 51 | 52 | 55 | 58 | 54 | 53 | 58 | 60 | 64 | 54 | 55 | 58 | 65 | – | – | 49 |
| scPFN, base configuration | 52 | 52 | 54 | 57 | 53 | 53 | 56 | 59 | 63 | 54 | 55 | 57 | 64 | 0.4 (−0.5 to 1.2) | 0.9 (−0.4 to 2.2) | 49 |
| TabPFN-3.5 | 53 | 53 | 55 | 58 | 52 | 52 | 56 | 60 | 64 | 53 | 55 | 58 | 64 | 0.5 (−0.8 to 1.7) | 0.5 (−1.2 to 2.2) | 49 |
| TabICLv2 | 51 | 53 | 55 | 59 | 53 | 53 | 56 | 59 | 62 | 53 | 54 | 57 | 64 | 0.7 (−0.6 to 1.9) | 0.3 (−1.4 to 2.0) | 49 |
| TabICLv2 + scPrior | 53 | 53 | 54 | 59 | 53 | 54 | 56 | 61 | 64 | 54 | 55 | 58 | 65 | 0.1 (−1.1 to 1.2) | −0.6 (−2.2 to 0.9) | 49 |
| Kumo-L | 52 | 53 | 54 | 58 | 52 | 52 | 55 | 59 | 64 | 54 | 55 | 57 | 63 | 0.6 (−0.8 to 2.0) | 1.1 (−0.9 to 3.0) | 48 |
| Kumo-L + scPrior | 53 | 53 | 55 | 58 | 53 | 53 | 56 | 62 | 67 | 54 | 55 | 57 | 65 | 0.3 (−0.9 to 1.5) | −0.8 (−2.5 to 1.0) | 49 |
| Logistic regression | 51 | 53 | 54 | – | 53 | 53 | 57 | – | – | 54 | 55 | 58 | 62 | 0.4 (−0.8 to 1.5) | 2.7 (−1.0 to 6.3)<sup>†</sup> | 49 |
| kNN | 51 | 51 | 53 | 55 | 52 | 51 | 53 | 57 | 59 | 55 | 54 | 55 | 58 | 1.7 (−0.4 to 3.9) | 4.7 (1.7–7.8) | 50 |
| UCE | 52 | 51 | 52 | 56 | 52 | 53 | 55 | 55 | 59 | 51 | 54 | 54 | 57 | 1.6 (0.1–3.1) | 5.2 (2.4–7.9) | 50 |
| TranscriptFormer Metazoa | 50 | 52 | 54 | 56 | 55 | 54 | 56 | 57 | 60 | 52 | 54 | 57 | 64 | 0.8 (−1.5 to 3.0) | 2.5 (−0.6 to 5.6) | 50 |
| TranscriptFormer Sapiens | 50 | 52 | 53 | 57 | 54 | 54 | 57 | 56 | 60 | 52 | 54 | 56 | 63 | 0.9 (−1.2 to 2.9) | 2.4 (−0.3 to 5.2) | 50 |
| SCimilarity | 51 | 52 | 53 | 56 | 52 | 54 | 55 | 55 | 58 | 52 | 54 | 54 | 58 | 1.4 (−0.2 to 3.0) | 5.0 (2.7–7.3) | 49 |
| scConcept 170M | 50 | 51 | 53 | 57 | 53 | 54 | 57 | 56 | 60 | 53 | 53 | 55 | 61 | 1.4 (−0.9 to 3.5) | 3.3 (0.4–6.3) | 51 |
| scConcept 30M | 49 | 51 | 53 | 56 | 52 | 52 | 55 | 56 | 58 | 53 | 53 | 54 | 62 | 2.0 (−0.3 to 4.2) | 3.3 (0.4–6.2) | 51 |
| scGPT | 51 | 52 | 54 | 55 | 53 | 53 | 56 | 55 | 58 | 53 | 54 | 53 | 60 | 1.3 (−0.5 to 3.0) | 4.6 (1.9–7.3) | 50 |
| Geneformer V2 | 51 | 53 | 54 | 56 | 55 | 55 | 57 | 56 | 60 | 51 | 53 | 54 | 61 | 0.8 (−1.2 to 2.8) | 3.6 (1.1–6.1) | 50 |
| Geneformer V1 | 51 | 51 | 53 | 57 | 54 | 53 | 56 | 55 | 58 | 52 | 52 | 53 | 58 | 1.7 (−1.0 to 4.4) | 4.6 (1.4–7.7) | 50 |
| scPRINT-2 | 51 | 51 | 52 | 54 | 51 | 52 | 53 | 54 | 54 | 53 | 52 | 53 | 54 | 2.4 (−0.1 to 5.0) | 7.4 (3.9–10.8) | 50 |
| Covariates (age, study) | 50 | 50 | 50 | 51 | 49 | 49 | 50 | 49 | 48 | 52 | 52 | 52 | 51 | – | – | – |

**Supplementary Table 11.** ROSMAP benchmark by cell type. Donor AUROC × 100 with 34 to 40 support donors per class, as the mean over the three endpoints of a cell type and ten splits, with 95% intervals from a donor × split bootstrap (see Methods). Bold marks the highest value of a column. In microglia, Kumo-L after fine-tuning on scPrior had the highest value: scPFN minus Kumo-L + scPrior was −3.0 points (−5.7 to −0.4), and Kumo-L + scPrior minus the released Kumo-L 4.5 points (2.3–6.7). Gray marks a model whose pretraining corpus includes one of the three studies. ^†^Logistic regression completed every split only for Braak V–VI vs 0–II and, in oligodendrocytes, for CERAD 1 vs 4. Its values (italics) are means over these tasks and are not ranked

| Model | Microglia | Oligodendrocytes | L2/3 intratelencephalic neurons |
|---|---|---|---|
| scPFN | 66.2 (61.8–70.4) | 57.3 (52.6–61.9) | 60.1 (55.4–64.6) |
| scPFN, base configuration | 65.6 (61.4–69.7) | 56.5 (52.0–61.0) | 58.8 (54.4–63.3) |
| TabPFN-3.5 | 65.0 (60.7–69.2) | **57.5** (52.9–61.9) | 59.5 (54.8–64.3) |
| TabICLv2 | 63.7 (59.4–67.9) | 57.1 (52.4–61.6) | **61.9** (57.1–66.6) |
| TabICLv2 + scPrior | 66.5 (62.2–70.7) | 57.3 (52.7–61.8) | 61.6 (56.8–66.6) |
| Kumo-L | 64.7 (60.5–69.0) | 56.6 (52.0–61.0) | 59.1 (54.4–63.7) |
| Kumo-L + scPrior | **69.2** (64.9–73.5) | 56.1 (51.3–60.6) | 60.5 (55.9–65.3) |
| Logistic regression<sup>†</sup> | *60.6* (53.1–67.9) | *57.0* (51.5–62.3) | *64.1* (56.6–71.3) |
| kNN | 59.7 (55.7–63.7) | 56.1 (51.9–60.3) | 53.6 (49.3–57.9) |
| UCE | 58.7 (54.6–62.6) | 53.5 (49.2–57.8) | 55.8 (51.4–60.3) |
| TranscriptFormer Metazoa | 59.4 (55.1–63.7) | 57.2 (52.7–61.7) | 59.3 (54.9–63.7) |
| TranscriptFormer Sapiens | 61.1 (56.8–65.4) | 57.1 (52.4–61.7) | 58.0 (53.6–62.4) |
| SCimilarity | 57.6 (53.2–62.0) | 53.8 (49.2–58.4) | 57.2 (52.5–61.9) |
| scConcept 170M | 62.6 (58.5–66.7) | 55.0 (50.7–59.4) | 56.0 (51.4–60.4) |
| scConcept 30M | 60.3 (56.3–64.3) | 56.6 (52.2–61.0) | 56.8 (51.9–61.6) |
| scGPT | 59.8 (55.7–63.7) | 53.7 (49.3–58.0) | 56.4 (51.7–61.0) |
| Geneformer V2 | 59.4 (55.1–63.6) | 54.0 (49.8–58.2) | 59.4 (55.1–63.8) |
| Geneformer V1 | 56.8 (52.4–61.3) | 55.0 (50.5–59.6) | 58.0 (53.3–62.4) |
| scPRINT-2 | 53.9 (49.4–58.5) | 54.6 (50.0–59.1) | 53.0 (48.4–57.5) |

**Supplementary Table 12.** General-purpose PFNs with standard single-cell gene selection (see Methods). Top: TabPFN-3.5 on 2,000 highly variable genes selected on the support minus the same model on all genes or all variable genes, and minus TabPFN-Wide and GeneICL on all genes, in balanced-accuracy percentage points with 1, 10 and 100 labeled cells per class, paired over common tasks with 95% cluster-bootstrap intervals over query collections. Bottom: number of the ten single-cell foundation models that each general-purpose PFN on 2,000 genes was ahead of, level with or behind (95% interval excluding zero or not), on all common tasks

| TabPFN-3.5 (2,000 HVGs) minus | Cross-study |  |  | Species |  |  |
|  | 1 | 10 | 100 | 1 | 10 | 100 |
|---|---|---|---|---|---|---|
| TabPFN-3.5, all genes | 1.6 (0.0–3.1) | 6.4 (4.9–7.8) | 4.8 (3.5–6.3) | 2.5 (−0.8 to 5.7) | 5.7 (3.5–8.4) | 0.5 (−0.9 to 2.0) |
| TabPFN-3.5, all variable genes | −1.0 (−2.7 to 0.5) | 2.7 (1.7–3.7) | 2.5 (1.6–3.5) | 0.2 (−4.1 to 3.8) | 2.2 (0.5–4.2) | −1.0 (−1.9 to −0.4) |
| TabPFN-Wide (all genes) | 6.0 (4.0–8.0) | 10.3 (8.4–12.3) | 4.0 (2.6–5.5) | 6.3 (2.8–10.5) | 14.8 (11.5–19.1) | 6.0 (3.5–10.2) |
| TabPFN-Wide v0.1.0 (all genes) | 5.3 (3.2–7.4) | 10.5 (8.6–12.4) | 5.7 (3.9–7.5) | 6.7 (4.1–10.2) | 14.0 (10.5–18.4) | 5.2 (2.9–8.7) |
| GeneICL (all genes) | 9.3 (7.4–11.3) | 16.0 (13.1–19.0) | 8.6 (5.4–11.9) | 8.5 (5.1–12.4) | 20.2 (17.3–23.1) | 13.4 (8.4–17.9) |
| *Ahead / level / behind of the ten single-cell foundation models* |  |  |  |  |  |  |
| TabPFN-3.5 (2,000 HVGs) | 0/1/9 | 4/5/1 | 9/1/0 | 0/2/8 | 7/3/0 | 5/5/0 |
| TabICLv2 (2,000 HVGs) | 1/1/8 | 3/6/1 | 9/1/0 | 2/2/6 | 7/3/0 | 5/5/0 |
| Kumo-L (2,000 HVGs) | 1/1/8 | 4/5/1 | 9/1/0 | 3/2/5 | 7/3/0 | 5/5/0 |

**Supplementary Table 13.** Accuracy, time and GPU memory with selected genes and with all genes (see Methods). Each model was run on the 2,000 and the 8,192 most variable genes of the support and on all genes of the task, with 10 and 100 labeled cells per class. Balanced accuracy is the mean over tasks of the mean over support draws. Seconds per task is the median time of one scoring call, which fits or conditions the model on one support draw and classifies all query cells of the task, and GPU memory is the highest peak recorded over these calls. Top: the 12 cross-study tasks on which every general-purpose PFN was run in all three views (8 tasks with 100 cells per class), with scPFN on the same tasks and draws. TabICLv2 was not run on all genes because of its cost. ^‡^Time and memory of the single scoring call that was run. ^*\**^For scPFN the highest peak over all cross-study tasks is given. Bottom: all 72 cross-study tasks (43 with 100 cells per class) for the models that were run there on all genes. All variable genes are the genes that vary among the support cells, with the number of TabPFN-3.5 estimators raised to cover them. On the 72 tasks GeneICL received counts per million, its documented input, and on the subset the normalization of the other models

|  |  | Balanced accuracy (%) |  | Seconds per task |  | GPU memory (GiB) |  |
| Model | Genes | 10 | 100 | 10 | 100 | 10 | 100 |
|---|---|---|---|---|---|---|---|
| *Subset of 12 cross-study tasks, five support draws* |  |  |  |  |  |  |  |
| scPFN | 2,000 | 76.0 | 75.3 | 1.7 | 1.7 | 0.9<sup>*</sup> | 1.0<sup>*</sup> |
|  | 8,192 | 77.5 | 77.1 | 5.3 | 5.3 | 0.9<sup>*</sup> | 1.1<sup>*</sup> |
|  | all | 76.7 | 76.0 | 15.0 | 19.0 | 1.0<sup>*</sup> | 1.6<sup>*</sup> |
| TabPFN-3.5 | 2,000 | 76.0 | 76.3 | 3.3 | 5.9 | 4.1 | 6.8 |
|  | 8,192 | 73.8 | 74.7 | 3.7 | 9.9 | 3.9 | 6.5 |
|  | all | 66.5 | 69.6 | 5.6 | 21.1 | 2.9 | 5.1 |
| TabICLv2 | 2,000 | 74.1 | 75.2 | 22.2 | 25.8 | 26.7 | 47.2 |
|  | 8,192 | 62.8 | 67.3 | 77.3 | 101.9 | 55.8 | 71.2 |
|  | all | not run | not run | 122.9<sup>‡</sup> | – | 64.9<sup>‡</sup> | – |
| TabICLv2 + scPrior | 2,000 | 76.6 | 77.2 | 22.2 | 26.1 | 26.7 | 47.2 |
|  | 8,192 | 70.3 | 71.3 | 76.7 | 102.6 | 55.8 | 71.2 |
|  | all | not run | not run | 123.4<sup>‡</sup> | – | 64.9<sup>‡</sup> | – |
| Kumo-L | 2,000 | 75.9 | 76.4 | 2.8 | 3.8 | 2.4 | 2.7 |
|  | 8,192 | 71.6 | 74.5 | 5.1 | 6.0 | 3.1 | 3.2 |
|  | all | 70.0 | 72.1 | 7.3 | 10.1 | 4.8 | 6.5 |
| Kumo-L + scPrior | 2,000 | 76.5 | 77.5 | 2.8 | 3.9 | 2.4 | 2.7 |
|  | 8,192 | 75.4 | 75.4 | 5.0 | 5.9 | 3.1 | 3.2 |
|  | all | 73.8 | 73.5 | 6.9 | 9.7 | 4.8 | 6.5 |
| TabPFN-Wide | 2,000 | 70.1 | 72.1 | 1.0 | 2.6 | 7.2 | 13.6 |
|  | 8,192 | 65.2 | 71.0 | 6.5 | 13.2 | 12.8 | 12.3 |
|  | all | 63.1 | 68.2 | 12.0 | 44.3 | 11.4 | 26.2 |
| GeneICL | 2,000 | 67.2 | 72.3 | 0.40 | 0.54 | 0.1 | 2.3 |
|  | 8,192 | 65.2 | 73.5 | 0.22 | 0.60 | 0.2 | 3.1 |
|  | all | 62.3 | 72.2 | 0.32 | 0.70 | 0.2 | 3.3 |
| *All 72 cross-study tasks* |  |  |  |  |  |  |  |
| scPFN | 2,000 | 81.5 | 82.5 | 1.5 | 1.8 | 0.9 | 1.0 |
|  | 8,192 | 81.5 | 83.1 | 4.9 | 5.7 | 0.9 | 1.1 |
|  | all | 80.3 | 82.2 | 13.8 | 17.1 | 1.0 | 1.6 |
| TabPFN-3.5 | 2,000 | 80.1 | 82.7 | 3.0 | 6.0 | 4.1 | 6.8 |
|  | all variable | 77.4 | 80.3 | 6.0 | 25.4 | 3.9 | 6.5 |
|  | all | 73.8 | 77.9 | 5.6 | 22.4 | 3.6 | 6.1 |
| TabPFN-Wide | all | 69.9 | 78.7 | 13.0 | 44.2 | 26.3 | 30.1 |
| GeneICL | all | 64.1 | 74.1 | 0.27 | 0.64 | 0.3 | 3.6 |

**Supplementary Table 14.** Prior envelope (see Methods). For every suite and support budget (beyond cell type: family and level), and for the development panels (core panels, kidney) and the Alzheimer’s cohort (ROSMAP), the best model trained on the prior (scPFN, or TabICLv2 or Kumo-L after fine-tuning) against the best other model: ahead (95% interval of the paired difference above zero), level (interval including zero) or behind (interval below zero), with intervals from the paired bootstrap of each suite. A comparison with a single query collection has no interval. Ahead or level is the count given in the text and shown in Fig. 2e. Best or level adds the comparisons without an interval in which a model trained on the prior had the highest mean

| Suite | Comparisons | Ahead | Level | Behind | No interval | Ahead or level | Best or level |
|---|---|---|---|---|---|---|---|
| *All models* |  |  |  |  |  |  |  |
| Cross-study | 3 | 1 | 0 | 2 | 0 | 1 | 1 |
| Post-cutoff | 3 | 0 | 2 | 1 | 0 | 2 | 2 |
| New donors | 3 | 0 | 0 | 0 | 3 | 0 | 0 |
| Species | 5 | 3 | 2 | 0 | 0 | 5 | 5 |
| Beyond cell type | 13 | 2 | 6 | 1 | 4 | 8 | 11 |
| Benchmark (the four suites) | 27 | 6 | 10 | 4 | 7 | 16 | 19 |
| Core panels | 12 | 1 | 4 | 7 | 0 | 5 | 5 |
| Kidney | 3 | 0 | 3 | 0 | 0 | 3 | 3 |
| ROSMAP | 5 | 0 | 5 | 0 | 0 | 5 | 5 |
| All | 47 | 7 | 22 | 11 | 7 | 29 | 32 |
| *Seen foundation models set aside* |  |  |  |  |  |  |  |
| Cross-study | 3 | 2 | 0 | 1 | 0 | 2 | 2 |
| Post-cutoff | 3 | 0 | 2 | 1 | 0 | 2 | 2 |
| New donors | 3 | 0 | 0 | 0 | 3 | 0 | 0 |
| Species | 5 | 4 | 1 | 0 | 0 | 5 | 5 |
| Beyond cell type | 13 | 2 | 6 | 1 | 4 | 8 | 11 |
| Benchmark (the four suites) | 27 | 8 | 9 | 3 | 7 | 17 | 20 |
| Core panels | 12 | 3 | 6 | 3 | 0 | 9 | 9 |
| Kidney | 3 | 0 | 3 | 0 | 0 | 3 | 3 |
| ROSMAP | 5 | 0 | 5 | 0 | 0 | 5 | 5 |
| All | 47 | 11 | 23 | 6 | 7 | 34 | 37 |

**Supplementary Table 15.** Lead with one labeled cell per class and scaling with labels (see Methods). Cross-study tasks with 1, 10 and 100 labeled cells per class (means over tasks complete at every budget, and foundation models with their declared heads). Δ: paired change from 10 to 100 cells with 95% cluster-bootstrap intervals. NLL, mean negative log-likelihood (nats); ECE, expected calibration error. Permuted: NLL with support labels permuted between cells, 100 cells per class (uniform guessing gives 1.75). Lead with one cell: foundation model minus scPFN with one labeled cell per class on the cross-study tasks whose query cells the model had not seen

| Model | Balanced accuracy |  |  | Δ 10→100 | NLL |  | Δ NLL | ECE |  | Permuted | Lead with one cell |
|  | 1 | 10 | 100 |  | 10 | 100 |  | 10 | 100 | NLL, 100 | unseen tasks |
|---|---|---|---|---|---|---|---|---|---|---|---|
| scPFN | 58.1 | 77.8 | 82.2 | 4.4 (3.2–5.6) | 0.63 | 0.55 | −0.08 (−0.13 to −0.02) | 0.10 | 0.09 | 1.74 | – |
| TabICLv2 + scPrior | 56.1 | 79.2 | 83.6 | 4.3 (3.0–5.6) | 0.69 | 0.52 | −0.16 (−0.21 to −0.12) | 0.11 | 0.09 | 1.75 | – |
| Kumo-L + scPrior | 58.4 | 79.1 | 83.3 | 4.1 (2.8–5.5) | 0.61 | 0.50 | −0.11 (−0.18 to −0.04) | 0.10 | 0.09 | 1.75 | – |
| Kumo-L | 50.3 | 78.4 | 82.8 | 4.4 (2.8–6.0) | 0.59 | 0.47 | −0.11 (−0.17 to −0.06) | 0.11 | 0.08 | 1.75 | – |
| TabICLv2 | 46.2 | 76.8 | 82.4 | 5.6 (4.0–7.2) | 0.69 | 0.52 | −0.17 (−0.23 to −0.11) | 0.10 | 0.08 | 1.77 | – |
| TabPFN-3.5 | 36.2 | 78.0 | 82.7 | 4.8 (3.3–6.3) | 0.63 | 0.49 | −0.14 (−0.20 to −0.09) | 0.13 | 0.08 | 1.75 | – |
| Logistic regression | 38.0 | 76.0 | 81.3 | 5.4 (3.6–7.1) | 0.70 | 0.59 | −0.11 (−0.18 to −0.03) | 0.14 | 0.09 | 3.33 | – |
| kNN | 38.2 | 56.2 | 77.4 | 21.2 (17.7–25.0) | 5.34 | 3.32 | −2.02 (−2.92 to −1.22) | 0.22 | 0.11 | 11.41 | – |
| UCE | 73.1 | 82.5 | 81.3 | −1.2 (−2.5 to 0.0) | 0.62 | 1.12 | 0.50 (0.24–0.81) | 0.09 | 0.12 | 9.24 | 12.4 (9.4–15.4) |
| SCimilarity | 76.8 | 76.1 | 76.9 | 0.8 (−0.6 to 2.1) | 0.90 | 1.06 | 0.15 (0.02–0.32) | 0.13 | 0.14 | 2.83 | 16.8 (13.6–20.0) |
| TranscriptFormer Metazoa | 71.5 | 77.9 | 79.8 | 1.9 (0.3–3.5) | 0.88 | 1.13 | 0.24 (0.10–0.40) | 0.12 | 0.13 | 6.92 | 9.8 (5.8–13.7) |
| TranscriptFormer Sapiens | 60.2 | 75.8 | 78.8 | 3.1 (1.2–4.9) | 0.91 | 1.12 | 0.21 (0.07–0.36) | 0.13 | 0.13 | 6.99 | 0.3 (−3.2 to 4.0) |
| scConcept 170M | 62.2 | 78.1 | 78.9 | 0.9 (−0.2 to 2.0) | 0.69 | 1.10 | 0.41 (0.18–0.68) | 0.09 | 0.13 | 8.72 | 1.4 (−4.2 to 6.5) |
| scConcept 30M | 63.2 | 78.5 | 78.6 | 0.1 (−1.3 to 1.3) | 0.76 | 1.22 | 0.46 (0.21–0.76) | 0.10 | 0.14 | 6.22 | 2.9 (−1.1 to 7.2) |
| scGPT | 60.3 | 75.6 | 77.1 | 1.5 (−0.2 to 3.4) | 1.01 | 1.30 | 0.29 (0.16–0.44) | 0.15 | 0.16 | 5.98 | 1.7 (−1.1 to 4.7) |
| scPRINT-2 | 63.9 | 70.2 | 73.4 | 3.2 (1.8–4.5) | 1.01 | 0.97 | −0.04 (−0.17 to 0.12) | 0.13 | 0.13 | 2.13 | 4.2 (0.9–7.6) |
| Geneformer V2 | 47.0 | 77.5 | 80.2 | 2.7 (1.4–4.1) | 0.82 | 0.99 | 0.16 (0.03–0.31) | 0.12 | 0.13 | 7.67 | −12.2 (−16.7 to −7.2) |
| Geneformer V1 | 34.5 | 61.1 | 69.6 | 8.5 (6.4–10.7) | 1.56 | 1.60 | 0.04 (−0.15 to 0.23) | 0.22 | 0.21 | 4.61 | −25.0 (−28.0 to −22.0) |

**Supplementary Table 16.**
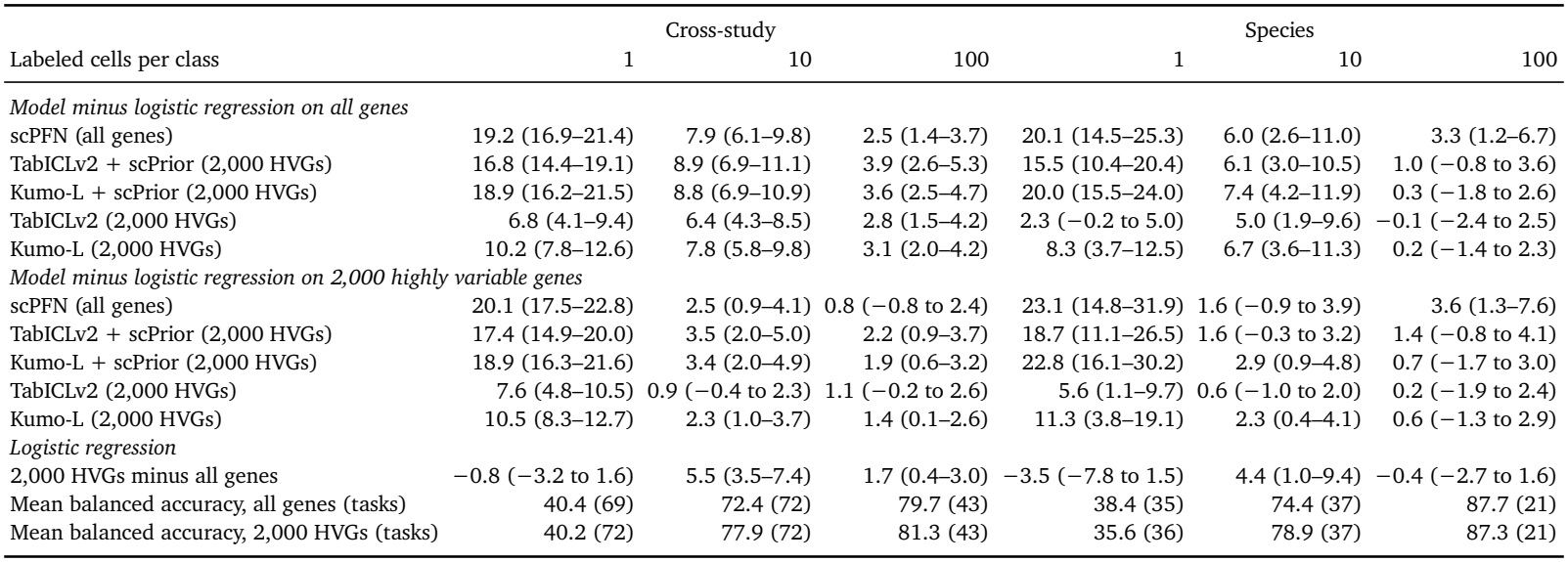
Models trained on the prior against logistic regression in cell typing (see Methods). Paired differences in balanced-accuracy percentage points with 1, 10 and 100 labeled cells per class (95% cluster-bootstrap intervals over query collections, on tasks complete for both models). Logistic regression was fitted on log-normalized values with the scorer of the benchmark, on all genes of the task, the input of scPFN, or on 2,000 highly variable genes selected on the support cells, the input of the general-purpose PFNs. Bottom: the effect of gene selection on logistic regression and its mean balanced accuracy (%) with the number of complete tasks. The scorer returned no finite log-probabilities for 4 of 935 all-gene cases on the cross-study tasks and 3 of 475 on the species tasks, all with one labeled cell per class. Their tasks are left out at that budget, as for such cases on 2,000 genes (0 on the cross-study tasks and 2 on the species tasks)

**Supplementary Table 17.** Explanations of the ROSMAP predictions recover Alzheimer’s disease genes (see Methods). Benchmark cases: CERAD 1 versus 4. AUROC, donor AUROC of scPFN (benchmark cases: on the explained nuclei). AP up and AP down, average precision of the genes higher or lower in CERAD 1 (adjusted *P* < 0.05) ranked by the attribution score or its negative, over genes detected in at least 1% of the cell type’s nuclei. Intervals, ten-split bootstrap. Cohort scale: cross-fitted ROSMAP donors (first repeat unless the row gives the mean of three) or Mount Sinai donors classified and explained with ROSMAP supports, for the endpoint given. The reference is the atlas contrast of CERAD 1 versus 4 (for the contrast of Marchi et al., the atlas contrast of clinical Alzheimer’s dementia versus no cognitive impairment) or the Mount Sinai pseudobulk analysis of the same endpoint. Null, the same with the reference genes permuted within bins of detection, expression and variation. Support diff., the class-mean difference of the labeled donors as ranking. Sign, share of the top 50 attributed reference genes with the reference direction. NES *ρ*, Spearman correlation of Hallmark enrichment scores with those of the atlas analysis. References: the atlas analysis of all donors, or a pseudobulk analysis of the Mount Sinai donors, which never entered a support Explanations of the ROSMAP predictions recover Alzheimer’s disease genes (continued).

| Donors per class | AUROC | AP up (95% CI) | Null | Support diff. | AP down | Null | Sign, top 50 | NES *ρ* |
|---|---|---|---|---|---|---|---|---|
| *Microglia, benchmark cases (ten splits)* |  |  |  |  |  |  |  |  |
| 2 | 0.511 | 0.124 (0.112–0.136) | 0.090 | 0.126 | 0.156 | 0.129 | 0.72 | 0.09 |
| 4 | 0.532 | 0.136 (0.117–0.155) | 0.090 | 0.136 | 0.160 | 0.129 | 0.74 | 0.17 |
| 8 | 0.588 | 0.154 (0.127–0.182) | 0.090 | 0.156 | 0.179 | 0.129 | 0.82 | 0.15 |
| 8, permuted labels | 0.498 | 0.103 (0.090–0.115) | 0.088 | 0.094 | 0.133 | 0.130 | 0.52 | 0.03 |
| 40 | 0.650 | 0.207 (0.187–0.229) | 0.091 | 0.223 | 0.224 | 0.128 | 0.95 | 0.18 |
| 112 | 0.699 | 0.279 (0.268–0.291) | 0.091 | 0.308 | 0.276 | 0.128 | 0.97 | 0.23 |
| *Oligodendrocytes, benchmark cases (ten splits)* |  |  |  |  |  |  |  |  |
| 2 | 0.536 | 0.191 (0.176–0.207) | 0.156 | 0.195 | 0.201 | 0.174 | 0.68 | 0.09 |
| 4 | 0.522 | 0.189 (0.170–0.206) | 0.156 | 0.188 | 0.195 | 0.174 | 0.65 | 0.08 |
| 8 | 0.539 | 0.199 (0.179–0.219) | 0.157 | 0.202 | 0.205 | 0.174 | 0.71 | 0.16 |
| 8, permuted labels | 0.464 | 0.154 (0.138–0.169) | 0.155 | 0.145 | 0.167 | 0.175 | 0.47 | −0.08 |
| 40 | 0.516 | 0.254 (0.238–0.270) | 0.157 | 0.271 | 0.247 | 0.174 | 0.84 | 0.35 |
| 112 | 0.530 | 0.286 (0.277–0.295) | 0.158 | 0.318 | 0.274 | 0.173 | 0.85 | 0.51 |
| *L2/3 IT neurons, benchmark cases (ten splits)* |  |  |  |  |  |  |  |  |
| 2 | 0.552 | 0.176 (0.154–0.194) | 0.114 | 0.171 | 0.342 | 0.311 | 0.73 | 0.27 |
| 4 | 0.536 | 0.169 (0.147–0.190) | 0.114 | 0.168 | 0.328 | 0.309 | 0.64 | 0.15 |
| 8 | 0.578 | 0.189 (0.166–0.210) | 0.114 | 0.195 | 0.342 | 0.309 | 0.67 | 0.16 |
| 8, permuted labels | 0.482 | 0.124 (0.110–0.139) | 0.114 | 0.107 | 0.295 | 0.307 | 0.54 | 0.10 |
| 40 | 0.591 | 0.227 (0.218–0.237) | 0.112 | 0.251 | 0.361 | 0.306 | 0.76 | 0.29 |
| 112 | 0.614 | 0.260 (0.254–0.266) | 0.112 | 0.324 | 0.380 | 0.305 | 0.80 | 0.30 |
| *Microglia, cohort scale* |  |  |  |  |  |  |  |  |
| CERAD 1 vs 4, balanced; atlas | 0.750 | 0.263 | 0.092 | 0.278 | 0.255 | 0.128 | 0.94 | 0.27 |
| CERAD 1 vs 4, balanced; Mount Sinai | 0.750 | 0.201 | 0.073 | 0.212 | 0.133 | 0.077 | 0.92 | – |
| CERAD 1 vs 4, balanced, mean of three repeats; atlas | 0.755 | 0.264 | 0.092 | 0.280 | 0.256 | 0.129 | 0.95 | – |
| CERAD 1 vs 4, balanced, mean of three repeats; Mount Sinai | 0.755 | 0.201 | 0.073 | 0.213 | 0.133 | 0.077 | 0.93 | – |
| CERAD 1 vs 4, all donors; atlas | 0.749 | 0.265 | 0.092 | 0.281 | 0.256 | 0.128 | 0.92 | 0.29 |
| CERAD 1 vs 4, all donors; Mount Sinai | 0.749 | 0.203 | 0.074 | 0.213 | 0.132 | 0.077 | 0.92 | – |
| CERAD 1 vs 4, permuted labels; atlas | 0.583 | 0.134 | 0.089 | 0.129 | 0.164 | 0.131 | 0.72 | – |
| CERAD 1 vs 4, permuted labels; Mount Sinai | 0.583 | 0.104 | 0.070 | 0.097 | 0.096 | 0.078 | 0.78 | – |
| CERAD 1 vs 4, Mount Sinai donors; atlas | 0.822 | 0.243 | 0.091 | 0.263 | 0.251 | 0.128 | 0.94 | – |
| CERAD 1 vs 4, Mount Sinai donors; Mount Sinai | 0.822 | 0.184 | 0.072 | 0.202 | 0.136 | 0.077 | 0.92 | – |
| CERAD 1–2 vs 3–4, balanced; atlas | 0.677 | 0.231 | 0.092 | 0.245 | 0.236 | 0.129 | 0.92 | 0.18 |
| CERAD 1–2 vs 3–4, balanced; Mount Sinai | 0.677 | 0.168 | 0.062 | 0.178 | 0.117 | 0.068 | 0.94 | – |
| CERAD 1–2 vs 3–4, all donors; atlas | 0.668 | 0.238 | 0.093 | 0.255 | 0.237 | 0.128 | 0.90 | 0.24 |
| CERAD 1–2 vs 3–4, all donors; Mount Sinai | 0.668 | 0.177 | 0.063 | 0.189 | 0.115 | 0.067 | 0.96 | – |
| CERAD 1–2 vs 3–4, Mount Sinai donors; atlas | 0.764 | 0.221 | 0.091 | 0.241 | 0.232 | 0.128 | 0.92 | – |
| CERAD 1–2 vs 3–4, Mount Sinai donors; Mount Sinai | 0.764 | 0.168 | 0.061 | 0.186 | 0.115 | 0.067 | 0.94 | – |
| Dementia vs NCI, all donors; atlas | 0.746 | 0.132 | 0.023 | 0.127 | 0.078 | 0.039 | 1.00 | 0.00 |
| Dementia vs NCI, all donors; Mount Sinai | 0.746 | 0.124 | 0.031 | 0.134 | 0.085 | 0.038 | 0.98 | – |
| Dementia vs NCI, Mount Sinai donors; atlas | 0.812 | 0.129 | 0.023 | 0.128 | 0.079 | 0.039 | 0.98 | – |
| Dementia vs NCI, Mount Sinai donors; Mount Sinai | 0.812 | 0.116 | 0.031 | 0.134 | 0.094 | 0.038 | 0.98 | – |
| *Oligodendrocytes, cohort scale* |  |  |  |  |  |  |  |  |
| CERAD 1 vs 4, balanced; atlas | 0.659 | 0.272 | 0.158 | 0.292 | 0.255 | 0.174 | 0.84 | 0.49 |
| CERAD 1 vs 4, balanced; Mount Sinai | 0.659 | 0.294 | 0.168 | 0.319 | 0.177 | 0.130 | 0.72 | – |
| CERAD 1 vs 4, Mount Sinai donors; atlas | 0.715 | 0.264 | 0.157 | 0.295 | 0.265 | 0.173 | 0.84 | – |
| CERAD 1 vs 4, Mount Sinai donors; Mount Sinai | 0.715 | 0.289 | 0.167 | 0.324 | 0.177 | 0.130 | 0.80 | – |
| CERAD 1–2 vs 3–4, balanced; atlas | 0.634 | 0.278 | 0.158 | 0.295 | 0.263 | 0.173 | 0.86 | 0.47 |
| CERAD 1–2 vs 3–4, balanced; Mount Sinai | 0.634 | 0.307 | 0.173 | 0.328 | 0.193 | 0.133 | 0.80 | – |
| CERAD 1–2 vs 3–4, Mount Sinai donors; atlas | 0.681 | 0.257 | 0.157 | 0.290 | 0.271 | 0.173 | 0.88 | – |
| CERAD 1–2 vs 3–4, Mount Sinai donors; Mount Sinai | 0.681 | 0.282 | 0.171 | 0.315 | 0.193 | 0.132 | 0.80 | – |
| Dementia vs NCI, all donors; atlas | 0.715 | 0.222 | 0.079 | 0.241 | 0.177 | 0.097 | 0.92 | 0.35 |
| Dementia vs NCI, all donors; Mount Sinai | 0.715 | 0.320 | 0.155 | 0.344 | 0.195 | 0.145 | 0.76 | – |
| Dementia vs NCI, Mount Sinai donors; atlas | 0.768 | 0.208 | 0.079 | 0.241 | 0.184 | 0.098 | 0.94 | – |
| Dementia vs NCI, Mount Sinai donors; Mount Sinai | 0.768 | 0.304 | 0.154 | 0.344 | 0.201 | 0.145 | 0.78 | – |
| *L2/3 IT neurons, cohort scale* |  |  |  |  |  |  |  |  |
| CERAD 1 vs 4, balanced; atlas | 0.652 | 0.256 | 0.112 | 0.314 | 0.391 | 0.307 | 0.82 | 0.06 |
| CERAD 1 vs 4, balanced; Mount Sinai | 0.652 | 0.227 | 0.109 | 0.262 | 0.161 | 0.117 | 0.66 | – |
| CERAD 1 vs 4, Mount Sinai donors; atlas | 0.730 | 0.253 | 0.112 | 0.311 | 0.396 | 0.308 | 0.88 | – |
| CERAD 1 vs 4, Mount Sinai donors; Mount Sinai | 0.730 | 0.224 | 0.108 | 0.261 | 0.156 | 0.117 | 0.84 | – |
| CERAD 1–2 vs 3–4, balanced; atlas | 0.607 | 0.245 | 0.113 | 0.305 | 0.385 | 0.306 | 0.82 | 0.05 |
| CERAD 1–2 vs 3–4, balanced; Mount Sinai | 0.607 | 0.221 | 0.104 | 0.259 | 0.126 | 0.090 | 0.64 | – |
| CERAD 1–2 vs 3–4, Mount Sinai donors; atlas | 0.684 | 0.236 | 0.112 | 0.304 | 0.385 | 0.307 | 0.82 | – |
| CERAD 1–2 vs 3–4, Mount Sinai donors; Mount Sinai | 0.684 | 0.221 | 0.103 | 0.256 | 0.118 | 0.090 | 0.82 | – |
| Dementia vs NCI, all donors; atlas | 0.705 | 0.330 | 0.102 | 0.400 | 0.340 | 0.256 | 0.82 | 0.35 |
| Dementia vs NCI, all donors; Mount Sinai | 0.705 | 0.211 | 0.079 | 0.221 | 0.106 | 0.077 | 0.74 | – |
| Dementia vs NCI, Mount Sinai donors; atlas | 0.792 | 0.328 | 0.102 | 0.400 | 0.337 | 0.257 | 0.82 | – |
| Dementia vs NCI, Mount Sinai donors; Mount Sinai | 0.792 | 0.210 | 0.078 | 0.221 | 0.109 | 0.077 | 0.78 | – |
| *Astrocytes, cohort scale* |  |  |  |  |  |  |  |  |
| CERAD 1 vs 4, balanced; atlas | 0.657 | 0.220 | 0.098 | 0.254 | 0.410 | 0.307 | 0.80 | 0.54 |
| CERAD 1 vs 4, balanced; Mount Sinai | 0.657 | 0.256 | 0.137 | 0.287 | 0.214 | 0.151 | 0.84 | – |
| CERAD 1 vs 4, Mount Sinai donors; atlas | 0.770 | 0.218 | 0.097 | 0.254 | 0.398 | 0.305 | 0.86 | – |
| CERAD 1 vs 4, Mount Sinai donors; Mount Sinai | 0.770 | 0.255 | 0.135 | 0.288 | 0.197 | 0.150 | 0.82 | – |
| CERAD 1–2 vs 3–4, balanced; atlas | 0.633 | 0.219 | 0.098 | 0.239 | 0.403 | 0.306 | 0.84 | 0.50 |
| CERAD 1–2 vs 3–4, balanced; Mount Sinai | 0.633 | 0.234 | 0.125 | 0.258 | 0.194 | 0.121 | 0.84 | – |
| CERAD 1–2 vs 3–4, Mount Sinai donors; atlas | 0.734 | 0.197 | 0.097 | 0.221 | 0.381 | 0.305 | 0.88 | – |
| CERAD 1–2 vs 3–4, Mount Sinai donors; Mount Sinai | 0.734 | 0.212 | 0.124 | 0.233 | 0.167 | 0.121 | 0.84 | – |
| Dementia vs NCI, all donors; atlas | 0.752 | 0.207 | 0.067 | 0.242 | 0.249 | 0.141 | 0.94 | 0.43 |
| Dementia vs NCI, all donors; Mount Sinai | 0.752 | 0.269 | 0.135 | 0.297 | 0.222 | 0.154 | 0.90 | – |
| Dementia vs NCI, Mount Sinai donors; atlas | 0.832 | 0.192 | 0.066 | 0.242 | 0.252 | 0.141 | 0.94 | – |
| Dementia vs NCI, Mount Sinai donors; Mount Sinai | 0.832 | 0.260 | 0.135 | 0.297 | 0.228 | 0.154 | 0.90 | – |

**Supplementary Table 18.** Transfer to the Mount Sinai brain bank: scPFN against a fitted pseudobulk pipeline (see Methods). The pipeline of Marchi et al., rebuilt from its description (pseudobulk log counts per million, genes selected within the training donors, logistic regression with the penalty given), was fitted on the ROSMAP donors of scPFN’s support and applied unchanged to the Mount Sinai donors. scPFN classified them from microglia with those ROSMAP donors as support. ROSMAP, cross-fitted donor AUROC within ROSMAP (mean over repeats where three were run, –, not run). Mount Sinai, donor AUROC on the Mount Sinai donors. scPFN’s AUROC is computed on the same donors as the pipeline’s. Input, the pipeline’s cell types (microglia, or microglia with astrocytes as in Marchi et al.). scPFN always read microglia. Difference, scPFN minus pipeline on the same donors, with a class-stratified paired donor bootstrap interval (2,000 resamples)

| Input, penalty | ROSMAP donors | Mount Sinai donors | Pipeline, ROSMAP | Pipeline, Mount Sinai | scPFN, ROSMAP | scPFN, Mount Sinai | Difference (95% CI) |
|---|---|---|---|---|---|---|---|
| *CERAD 1 vs 4, balanced support* |  |  |  |  |  |  |  |
| Microglia, L1 | 406 | 490 | 0.819 | 0.820 | 0.755 | 0.822 | 0.002 (−0.038 to 0.044) |
| Microglia, L2 | 406 | 490 | 0.801 | 0.786 | 0.755 | 0.822 | 0.036 (−0.004 to 0.079) |
| With astrocytes, L1 | 404 | 489 | 0.829 | 0.809 | 0.755 | 0.821 | 0.012 (−0.030 to 0.055) |
| With astrocytes, L2 | 404 | 489 | 0.802 | 0.821 | 0.755 | 0.821 | 0.000 (−0.039 to 0.039) |
| *CERAD 1 vs 4, all donors* |  |  |  |  |  |  |  |
| Microglia, L1 | 451 | 490 | 0.807 | 0.804 | 0.749 | 0.807 | 0.003 (−0.037 to 0.043) |
| Microglia, L2 | 451 | 490 | 0.791 | 0.789 | 0.749 | 0.807 | 0.018 (−0.022 to 0.057) |
| With astrocytes, L1 | 449 | 489 | 0.849 | 0.839 | 0.749 | 0.806 | −0.032 (−0.072 to 0.006) |
| With astrocytes, L2 | 449 | 489 | 0.801 | 0.812 | 0.749 | 0.806 | −0.006 (−0.047 to 0.034) |
| *CERAD 1–2 vs 3–4, balanced support* |  |  |  |  |  |  |  |
| Microglia, L1 | 532 | 718 | – | 0.702 | 0.677 | 0.764 | 0.062 (0.019–0.103) |
| Microglia, L2 | 532 | 718 | – | 0.694 | 0.677 | 0.764 | 0.071 (0.028–0.114) |
| With astrocytes, L1 | 529 | 717 | – | 0.721 | 0.677 | 0.764 | 0.042 (0.004–0.085) |
| With astrocytes, L2 | 529 | 717 | – | 0.734 | 0.677 | 0.764 | 0.030 (−0.009 to 0.068) |
| *CERAD 1–2 vs 3–4, all donors* |  |  |  |  |  |  |  |
| Microglia, L1 | 786 | 718 | – | 0.675 | 0.668 | 0.718 | 0.044 (−0.002 to 0.090) |
| Microglia, L2 | 786 | 718 | – | 0.659 | 0.668 | 0.718 | 0.059 (0.012–0.108) |
| With astrocytes, L1 | 782 | 717 | – | 0.723 | 0.668 | 0.718 | −0.005 (−0.048 to 0.040) |
| With astrocytes, L2 | 782 | 717 | – | 0.697 | 0.668 | 0.718 | 0.020 (−0.024 to 0.065) |
| *Dementia vs NCI (Marchi et al.), all donors* |  |  |  |  |  |  |  |
| Microglia, L1 | 303 | 418 | 0.843 | 0.780 | 0.746 | 0.812 | 0.033 (−0.023 to 0.085) |
| Microglia, L2 | 303 | 418 | 0.834 | 0.783 | 0.746 | 0.812 | 0.029 (−0.026 to 0.082) |
| With astrocytes, L1 | 299 | 417 | 0.887 | 0.826 | 0.746 | 0.811 | −0.016 (−0.066 to 0.037) |
| With astrocytes, L2 | 299 | 417 | 0.837 | 0.843 | 0.746 | 0.811 | −0.032 (−0.083 to 0.018) |

**Supplementary Table 19.** Prespecified analyses of donor- and cell-resolved evidence at cohort scale (see Methods and Supplementary Methods). Each block names its columns. Cross-fitted ROSMAP donors (microglia: three repeats averaged for N1 and N1b, first repeat for N2) and Mount Sinai donors classified with ROSMAP supports. False discovery rates (q) are Benjamini–Hochberg within the block and design. Mount Sinai records Braak stage but not tangle density, so Braak stage was selected as the measure of tangle pathology before the Mount Sinai association was examined. It records the clinical dementia rating instead of the clinical diagnosis Prespecified analyses of donor- and cell-resolved evidence at cohort scale.

| Analysis |  |  |  |  |  |  |
|---|---|---|---|---|---|---|
| *N1, program evidence against held-out variables: tests; FDR* < 0.05*; replicated; technical tests; technical FDR* < 0.05 |  |  |  |  |  |  |
| CERAD 1 vs 4, balanced, microglia | 126 | 0 | 0 | 28 | 0 |  |
| CERAD 1 vs 4, all donors, microglia | 126 | 0 | 0 | 28 | 0 |  |
| CERAD 1–2 vs 3–4, balanced, microglia | 126 | 0 | 0 | 28 | 0 |  |
| CERAD 1–2 vs 3–4, balanced, astrocytes | 126 | 0 | 0 | 28 | 0 |  |
| CERAD 1–2 vs 3–4, balanced, oligodendrocytes | 108 | 0 | 0 | 24 | 0 |  |
| CERAD 1–2 vs 3–4, balanced, L2/3 IT neurons | 126 | 0 | 0 | 28 | 0 |  |
| CERAD 1–2 vs 3–4, all donors, microglia | 126 | 0 | 0 | 28 | 0 |  |
| Dementia vs NCI, all donors, microglia | 126 | 0 | 0 | 28 | 0 |  |
| Dementia vs NCI, all donors, astrocytes | 126 | 0 | 0 | 28 | 0 |  |
| Dementia vs NCI, all donors, oligodendrocytes | 108 | 0 | 0 | 24 | 0 |  |
| Dementia vs NCI, all donors, L2/3 IT neurons | 126 | 0 | 0 | 28 | 0 |  |
| *N1b, factors of CERAD 1 donors (microglia, CERAD 1 vs 4): coefficient; P; q (ROSMAP, tangle density); coefficient; P (Mount Sinai, Braak stage)* |  |  |  |  |  |  |
| Factor 1 | 0.0026 | 0.027 | 0.41 | 0.0024 | 0.074 |  |
| Factor 2 | 0.0044 | 2.7 × 10<sup>−3</sup> | 0.12 | 0.0022 | 0.16 |  |
| Factor 3 | −0.0001 | 0.91 | 0.95 | −0.0005 | 0.48 |  |
| Factor 4 | −0.0007 | 0.41 | 0.92 | 0.0003 | 0.79 |  |
| Factor 5 | −0.0006 | 0.19 | 0.64 | 0.0004 | 0.46 |  |
| *N2a, median nucleus margin by supertype (microglia, CERAD 1 vs 4): CERAD 1 donors; CERAD 4 donors; share of nuclei from CERAD 1 donors; q (ROSMAP \| Mount Sinai)* |  |  |  |  |  |  |
| Micro-PVM_1 | 0.19 \| 0.17 | 0.16 \| 0.13 | 0.59 \| 0.59 | 0.035 \| 0.069 |  |  |
| Micro-PVM_2 | 0.07 \| 0.05 | 0.00 \| −0.05 | 0.53 \| 0.49 | < 10<sup>−300</sup> \| < 10<sup>−300</sup> |  |  |
| Micro-PVM_2_1-SEAAD | 0.10 \| 0.04 | 0.03 \| −0.02 | 0.51 \| 0.47 | 0.019 \| 0.035 |  |  |
| Micro-PVM_2_3-SEAAD | 0.05 \| 0.02 | −0.02 \| −0.04 | 0.51 \| 0.48 | < 10<sup>−300</sup> \| 2.7 × 10<sup>−24</sup> |  |  |
| Micro-PVM_3-SEAAD | 0.22 \| 0.21 | 0.14 \| 0.13 | 0.70 \| 0.76 | 5.7 × 10<sup>−16</sup> \| 8.6 × 10<sup>−10</sup> |  |  |
| Micro-PVM_4-SEAAD | 0.05 \| 0.10 | 0.04 \| 0.03 | 0.58 \| 0.49 | 0.23 \| 1.4 × 10<sup>−9</sup> |  |  |
| Lymphocyte | 0.21 \| 0.19 | 0.21 \| 0.18 | 0.64 \| 0.50 | 0.93 \| 0.13 |  |  |
| Monocyte | 0.08 \| 0.08 | 0.10 \| 0.11 | 0.57 \| 0.43 | 0.93 \| 0.68 |  |  |
| *N2b, fraction of nuclei called toward Alzheimer’s disease: coefficient; q (tangle density); coefficient; q (amyloid load); ROSMAP, adjusted for class, sex, age and study* |  |  |  |  |  |  |
| CERAD 1 vs 4, balanced, microglia | 0.046 | 8.6 × 10<sup>−4</sup> | 0.022 | 0.41 |  |  |
| CERAD 1 vs 4, all donors, microglia | 0.050 | 5.2 × 10<sup>−4</sup> | 0.043 | 0.13 |  |  |
| CERAD 1–2 vs 3–4, balanced, microglia | 0.045 | 4.0 × 10<sup>−7</sup> | 0.069 | 4.0 × 10<sup>−7</sup> |  |  |
| CERAD 1–2 vs 3–4, balanced, astrocytes | 0.043 | 4.4 × 10<sup>−9</sup> | 0.055 | 1.1 × 10<sup>−6</sup> |  |  |
| CERAD 1–2 vs 3–4, balanced, oligodendrocytes | 0.027 | 5.6 × 10<sup>−4</sup> | 0.042 | 5.6 × 10<sup>−4</sup> |  |  |
| CERAD 1–2 vs 3–4, balanced, L2/3 IT neurons | 0.045 | 8.8 × 10<sup>−5</sup> | 0.054 | 1.8 × 10<sup>−3</sup> |  |  |
| CERAD 1–2 vs 3–4, all donors, microglia | 0.037 | 1.6 × 10<sup>−5</sup> | 0.057 | 1.6 × 10<sup>−5</sup> |  |  |
| Dementia vs NCI, all donors, microglia | 0.028 | 0.070 | 0.053 | 0.070 |  |  |
| Dementia vs NCI, all donors, astrocytes | 0.055 | 5.7 × 10<sup>−3</sup> | 0.094 | 5.7 × 10<sup>−3</sup> |  |  |
| Dementia vs NCI, all donors, oligodendrocytes | 0.032 | 0.20 | 0.042 | 0.20 |  |  |
| Dementia vs NCI, all donors, L2/3 IT neurons | 0.029 | 0.12 | 0.066 | 0.069 |  |  |
| Braak stage instead: ROSMAP; Mount Sinai | 0.020 | 0.066 | 0.033 | 8.1 × 10<sup>−5</sup> |  |  |
| *N3, resilience among donors with CERAD 1–2 and Braak stage IV or higher: donors with dementia; unimpaired donors; median evidence (dementia; unimpaired); Mann–Whitney P; adjusted P; programs: tests, FDR* < 0.05*, replicated* |  |  |  |  |  |  |
| CERAD 1 vs 4 supports, ROSMAP | 124 | 24 | 0.526 | 0.516 | 0.095 | 0.62 |
| CERAD 1 vs 4 supports, Mount Sinai | 206 | 6 | 0.522 | 0.515 | 0.042 | – |
| CERAD 1 vs 4 supports, programs | 14 | 0 | 0 |  |  |  |
| CERAD 1–2 vs 3–4 supports, ROSMAP | 192 | 64 | 0.527 | 0.515 | 5.2 × 10<sup>−4</sup> | 0.77 |
| CERAD 1–2 vs 3–4 supports, Mount Sinai | 295 | 13 | 0.527 | 0.515 | 3.7 × 10<sup>−4</sup> | – |
| CERAD 1–2 vs 3–4 supports, programs | 14 | 0 | 0 |  |  |  |

**Supplementary Table 20.** Hallmark pathways in the cohort-scale explanations (prespecified analysis N4). Preranked enrichment of the pooled attribution score (50 Hallmark sets, 1,000 permutations). NES *ρ*, Spearman correlation with the atlas analysis; Atlas FDR < 0.05, pathways significant in the atlas analysis, and Same sign, those with the same sign in the explanations; FDR < 0.05, pathways significant in the explanations; New, significant in the explanations but not in the atlas analysis (FDR ≥ 0.25); Replicated, new pathways with the same sign and FDR < 0.25 in the Mount Sinai explanations or reference. The three replicated new pathways were KRAS signaling (down) and fatty acid metabolism in oligodendrocytes and myogenesis in microglia

| Cell type, endpoint | NES *ρ* | Atlas FDR < 0.05 | Same sign | FDR < 0.05 | New | Replicated |
|---|---|---|---|---|---|---|
| Microglia, CERAD 1 vs 4, balanced | 0.27 | 8 | 7 | 0 | 0 | 0 |
| Microglia, CERAD 1 vs 4, all donors | 0.29 | 8 | 7 | 0 | 0 | 0 |
| Microglia, CERAD 1–2 vs 3–4, balanced | 0.18 | 8 | 6 | 1 | 1 | 1 |
| Microglia, CERAD 1–2 vs 3–4, all donors | 0.24 | 8 | 6 | 0 | 0 | 0 |
| Microglia, Dementia vs NCI, all donors | 0.00 | 5 | 2 | 0 | 0 | 0 |
| Microglia, Dementia vs NCI, balanced | 0.03 | 5 | 2 | 0 | 0 | 0 |
| Astrocytes, CERAD 1 vs 4, balanced | 0.54 | 15 | 10 | 0 | 0 | 0 |
| Astrocytes, CERAD 1–2 vs 3–4, balanced | 0.50 | 15 | 11 | 0 | 0 | 0 |
| Astrocytes, Dementia vs NCI, all donors | 0.43 | 10 | 6 | 0 | 0 | 0 |
| Oligodendrocytes, CERAD 1 vs 4, balanced | 0.49 | 2 | 2 | 1 | 1 | 1 |
| Oligodendrocytes, CERAD 1–2 vs 3–4, balanced | 0.47 | 2 | 2 | 0 | 0 | 0 |
| Oligodendrocytes, Dementia vs NCI, all donors | 0.35 | 4 | 4 | 1 | 1 | 1 |
| L2/3 IT neurons, CERAD 1 vs 4, balanced | 0.06 | 7 | 5 | 0 | 0 | 0 |
| L2/3 IT neurons, CERAD 1–2 vs 3–4, balanced | 0.05 | 7 | 6 | 1 | 1 | 0 |
| L2/3 IT neurons, Dementia vs NCI, all donors | 0.35 | 10 | 9 | 0 | 0 | 0 |

**Supplementary Table 21.**
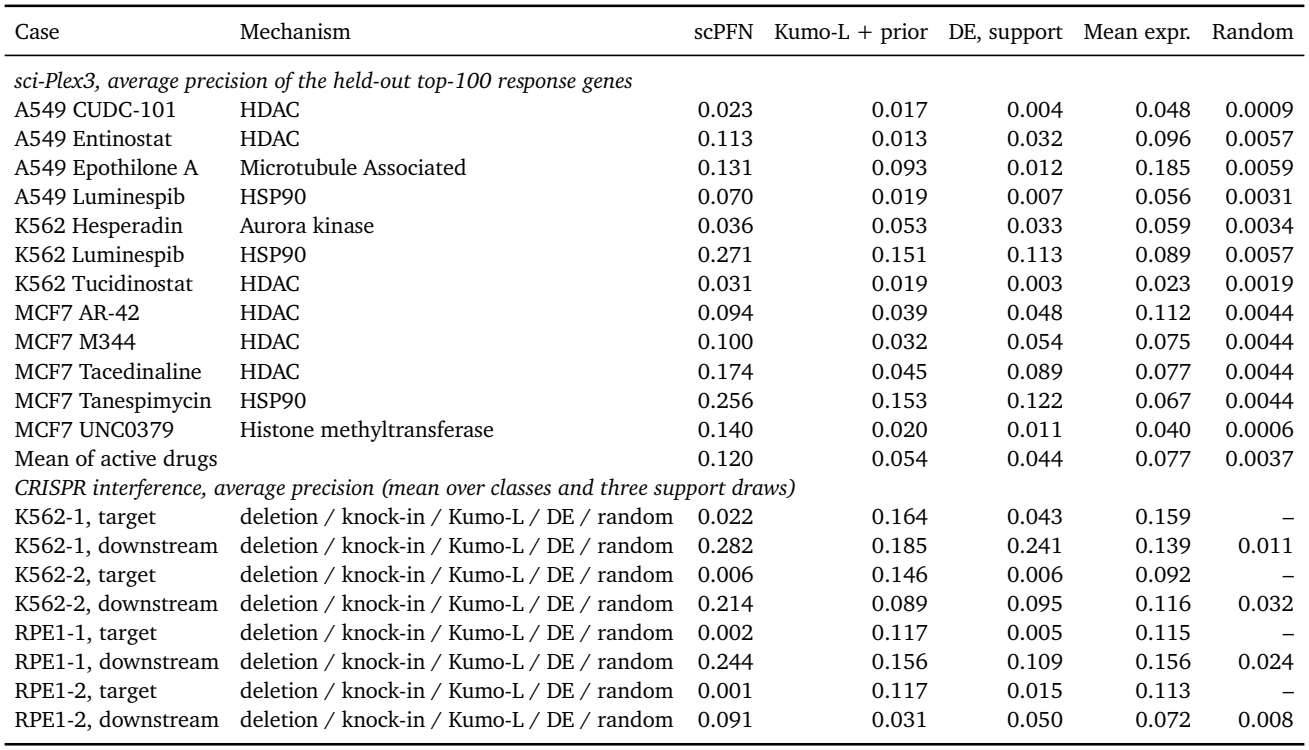
Explanations of perturbation identity (see Methods). Top: sci-Plex3 drugs with a measurable response (at least ten genes with adjusted *P* < 0.05 in held-out cells at 1 µM against vehicle); average precision of the 100 most significant held-out genes for scPFN’s one-sweep attributions, exact deletion in Kumo-L after fine-tuning on scPrior, a Wilcoxon test on the support cells and mean expression; Random, prevalence. Bottom: CRISPR-interference screens, unmasked cases; columns in the order given in the second column (scPFN deletion, scPFN knock-in, Kumo-L exact deletion, support DE, random)

**Supplementary Table 22.** Sex-chromosome genes in explanations of unmasked sex prediction, all sex records of the benchmark. 24 records of six base tasks (split records of a base task averaged; 4 donors per class, 2 for T3W-2; first support draw). Average precision of the truth over all genes of a task for scPFN’s one-sweep attributions, exact deletion in Kumo-L after fine-tuning on scPrior (2,000 genes, where unread genes score 0), a Wilcoxon test on the support cells and logistic-regression coefficients times expression; Random, prevalence. The ten named genes are those of Fig. 4e (*XIST* and nine Y-linked genes)

| Base task | Records | scPFN | Kumo-L + prior | DE, support | LR coef. | Random |
|---|---|---|---|---|---|---|
| *Truth: ten named sex-chromosome genes* |  |  |  |  |  |  |
| T3W-1 | 10 | 0.084 | 0.019 | 0.112 | 0.018 | – |
| T3W-2 | 10 | 0.317 | 0.011 | 0.467 | 0.011 | – |
| T3X-1 | 1 | 0.229 | 0.126 | 0.213 | 0.112 | – |
| T3X-2 | 1 | 0.294 | 0.223 | 0.446 | 0.225 | – |
| T3X-3 | 1 | 0.238 | 0.112 | 0.473 | 0.018 | – |
| T3X-4 | 1 | 0.312 | 0.039 | 0.396 | 0.006 | – |
| Mean of records | 24 | 0.212 | 0.034 | 0.305 | 0.027 | 0.0003 |
| Mean of base tasks | 6 | 0.245 | 0.088 | 0.351 | 0.065 | – |
| *Truth: all genes masked in the masked twin* |  |  |  |  |  |  |
| T3W-1 | 10 | 0.014 | 0.006 | 0.018 | 0.006 | – |
| T3W-2 | 10 | 0.038 | 0.005 | 0.062 | 0.006 | – |
| T3X-1 | 1 | 0.069 | 0.039 | 0.065 | 0.035 | – |
| T3X-2 | 1 | 0.041 | 0.041 | 0.092 | 0.034 | – |
| T3X-3 | 1 | 0.026 | 0.014 | 0.051 | 0.005 | – |
| T3X-4 | 1 | 0.102 | 0.035 | 0.166 | 0.004 | – |
| Mean of records | 24 | 0.032 | 0.010 | 0.049 | 0.008 | 0.003 |
| Mean of base tasks | 6 | 0.049 | 0.023 | 0.075 | 0.015 | – |

**Supplementary Table 23.**
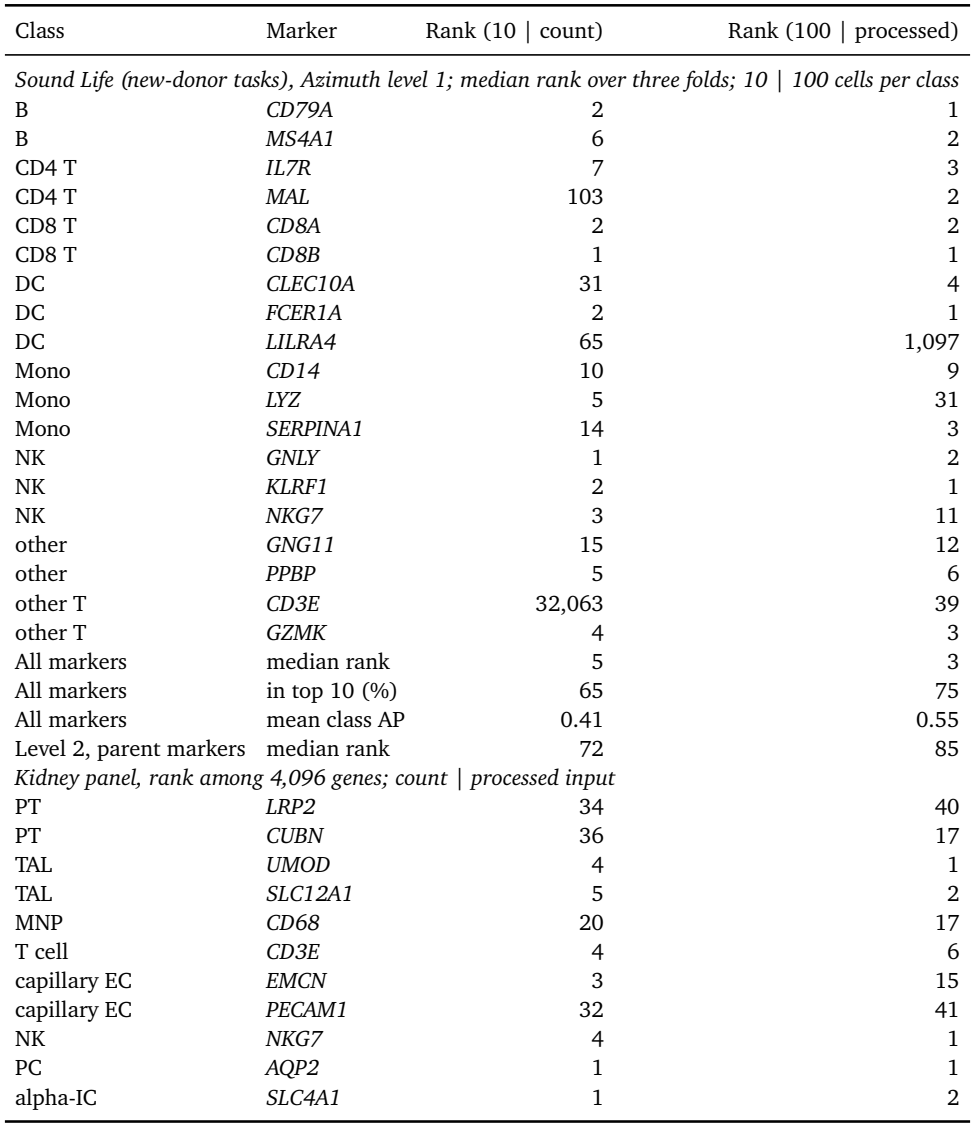
Canonical markers in scPFN’s one-sweep explanations. Top: the 19 PBMC markers of Fig. 4d, ranked by the signed class-mean attribution of their class among all 32,357 genes of the Sound Life tasks (new donors, three folds, first support draw, at most 24 correctly classified query cells per class). For level 2, each class takes the markers of its level-1 parent. Bottom: kidney panel (development panel, Extended Data Fig. 3), fold A, with count and processed input

| Class | Marker | Rank (10 \| count) | Rank (100 \| processed) |
|---|---|---|---|
| *Sound Life (new-donor tasks), Azimuth level 1; median rank over three folds; 10 \| 100 cells per class* |  |  |  |
| B | *CD79A* | 2 | 1 |
| B | *MS4A1* | 6 | 2 |
| CD4 T | *IL7R* | 7 | 3 |
| CD4 T | *MAL* | 103 | 2 |
| CD8 T | *CD8A* | 2 | 2 |
| CD8 T | *CD8B* | 1 | 1 |
| DC | *CLEC10A* | 31 | 4 |
| DC | *FCER1A* | 2 | 1 |
| DC | *LILRA4* | 65 | 1,097 |
| Mono | *CD14* | 10 | 9 |
| Mono | *LYZ* | 5 | 31 |
| Mono | *SERPINA1* | 14 | 3 |
| NK | *GNLY* | 1 | 2 |
| NK | *KLRF1* | 2 | 1 |
| NK | *NKG7* | 3 | 11 |
| other | *GNG11* | 15 | 12 |
| other | *PPBP* | 5 | 6 |
| other T | *CD3E* | 32,063 | 39 |
| other T | *GZMK* | 4 | 3 |
| All markers | median rank | 5 | 3 |
| All markers | in top 10 (%) | 65 | 75 |
| All markers | mean class AP | 0.41 | 0.55 |
| Level 2, parent markers | median rank | 72 | 85 |
| *Kidney panel, rank among 4,096 genes; count \| processed input* |  |  |  |
| PT | *LRP2* | 34 | 40 |
| PT | *CUBN* | 36 | 17 |
| TAL | *UMOD* | 4 | 1 |
| TAL | *SLC12A1* | 5 | 2 |
| MNP | *CD68* | 20 | 17 |
| T cell | *CD3E* | 4 | 6 |
| capillary EC | *EMCN* | 3 | 15 |
| capillary EC | *PECAM1* | 32 | 41 |
| NK | *NKG7* | 4 | 1 |
| PC | *AQP2* | 1 | 1 |
| alpha-IC | *SLC4A1* | 1 | 2 |

## Supplementary Methods

### Biological variation and gene programs

Let *G* denote the number of anonymous genes, *c*_*i*_ the cell type, *d*_*i*_ the donor, and *s*_*i*_ and *b*_*i*_ the study and batch of cell *i*. An experiment contains a positive baseline composition ***π*** with ∑_*g*_ *π*_*g*_ = 1, cell-type programs, donor metadata and shared nuisance parameters. Gene identities are procedural indices. A single permutation is applied consistently to all cells in a delivered task. No correspondence to named real genes is required. The experiment hierarchy has four studies with one batch per study and 16 generated donors. Fixed training banks use eight donors, eight cell types and 8,192 genes. Bank construction and the subsequent selection of task targets are separate operations.

The abundance distribution combines a lognormal body with a sparse high-abundance component, following the use of heterogeneous gene means and outliers in single-cell simulation ^31^. It is normalized to a composition and constrained so that no gene exceeds 10% of baseline mass. Three biological task families generate distinct relationships between expression and cell type: distributed mean programs, intermittently expressed markers superimposed on stable mean programs, and signed covariance programs. The bank schedule allocates these families in a 2:1:1 ratio. Biological parameters and technical randomness have separate seed namespaces, permitting controlled changes to observation conditions without redefining the underlying experiment.

For mean-program tasks, sparse gene loadings are combined into class-dependent shifts, with a hierarchy producing shared variation among related classes. For a normalized gene-weight vector ***w***, the implementation centers a shift ***v*** by *v*_*g*_ − ∑_*h*_ *w*_*h*_*v*_*h*_ and scales its weighted squared magnitude to the configured energy. Class shifts use 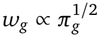. Their final values are smoothly bounded by *L* tanh (*v*_*g*_ /*L*), with *L* = 4.5. A class template is proportional to *π*_*g*_ exp (*v*_*cg*_). A construction is admitted only if every class template has maximum gene share at most 0.35, with at most 16 construction attempts. These bounds apply to the class template, rather than imposing the same bound on every fully perturbed cell.

The marker family adds a class-specific sparse marker set. A Bernoulli draw controls whether the marker program is expressed in a cell, and a lognormal multiplier varies its amplitude. Marker and class shifts are combined before saturation, preserving the same class-shift ceiling. Hidden subtypes add within-class modes whose offsets are centered using their Dirichlet mixture weights. This permits multimodality without introducing an arbitrary unweighted class-mean shift. Optional trajectories vary position along class-centered program directions, with cell-specific position jitter. Class-by-study and class-by-donor interactions provide domain-dependent changes in expression. Both trajectory and interaction blocks are independently enabled with probability 0.25 in the principal specification.

The covariance family isolates information carried by relationships between genes. Six sparse programs *V*_*jg*_ are arranged in three pairs. For each pair, *u* _*j*_ is a Rademacher variable and *e* _*j*_ ∈ {−1, 1} has expectation *ρ*. The private class code supplies a sign *a*_*c j*_ ∈ {−1, 1}. The latent coordinates are *z*_2 *j* − 1_ = *u* _*j*_ and *z*_2 *j*_ = *a*_*c j*_*u* _*j*_*e* _*j*_, so their marginal means are zero and their paired correlations have class-dependent signs. The biological profile is

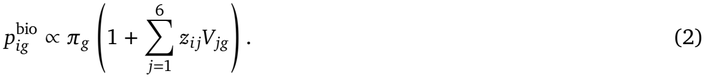

Program construction enforces positivity and weighted centering. Thus the class signal is placed in covariance at this biological layer. Downstream nuisance transformations and count sampling remain part of the complete observation model.

Within-type cell state combines an independent residual with shared sparse programs and a weaker quality-associated direction. If *r*_*ig*_ is the energy-normalized residual and *h*_*ig*_ the centered structured state, the combined shift is

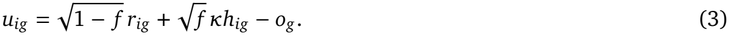

Here *f* is the structured fraction, *κ* is fixed once per experiment using a separate reference sample of 256 cells per class, and *o*_*g*_ partially compensates the mean introduced by exponentiating structured variation. Program genes are sampled with probabilities proportional to baseline abundance raised to an experiment-specific power. Programs can be shared across classes or restricted to one class. Their activation probabilities vary by donor through a Gaussian donor-by-program logit shift. Fixing the normalization reference before cell production prevents the state scale from depending on the requested batch size or cell order.

Donor metadata are generated using the simulator’s vine-copula machinery. Continuous latent metadata are transformed to their public measurement scales, including age and sex. Centered, standardized metadata act through sparse anonymous gene directions, normalized by baseline-weighted energy. Configurable nonlinear kernels introduce additional shared gene responses. Selected-target and other-metadata contributions are retained separately and multiplied without renormalizing the combined effect. These metadata generate labels and expression jointly. Task labels are not imposed independently on a completed expression matrix. The distinction between donor-disjoint phenotype tasks and closed-set donor-identity tasks is maintained during episode construction.

The donor aging component adapts stochastic perturbations in normalized log-count coordinates ^52^. A profile is placed at fixed reference depth 1,500, transformed by *q*_*g*_ = log (1 + *x*_*g*_) /max_*h*_ log (1 + *x*_*h*_), perturbed by an initial Gaussian increment and a sequence of clipped Gaussian increments, and transformed back. Chronological age maps from the fixed 5–110-year coordinate system to 0–105 steps. Generated donor ages span 60–90 years. Initial and per-step standard deviations are 0.01 and 0.005, respectively, with a lognormal donor rate of mean one and log-standard deviation 0.2. Gene-specific rate mixtures and donor jitter vary susceptibility. A donor’s entire clipped walk is prepared once as an equivalent offset and lower/upper clipping map, then reused for all its cells. This preserves the sequential clipping operation while amortizing the step loop. Before compositional renormalization, expression is bounded to *e*^−1^–*e*^1^ times the unaged input. The direct metadata age direction is disabled when the clock is active. Separate configured components add directional age shifts and age-dependent cell-noise scaling. The latter scales deviations around the expected log-state shift, preserving that log-state expectation rather than mean expression after exponentiation. Parameter distributions are given in Supplementary Table 24.

### Observation model and calibration

The biological profile, metadata/aging effects, cell state, donor effects and study/batch effects are combined in log-expression space and normalized:

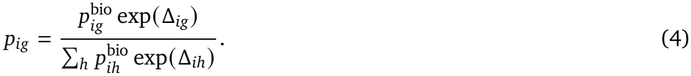

Here Δ_*ig*_ comprises the enabled shifts, with the aging component inserted through the log-ratio of aged to unaged biology so that metadata are not applied twice. Library size has a log-additive study–batch–donor–cell hierarchy,

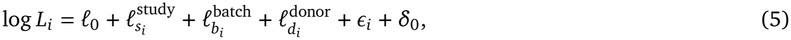

with experiment-specific scale multipliers and a lower library bound of 50. The normalized profile is converted to counts through a gamma–Poisson model:

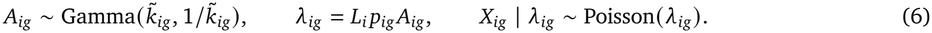

The second gamma argument is scale, giving unit mean and variance 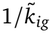. Conditional on *L* _*i*_, *p*_*ig*_ and 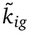, integrating the gamma draw yields mean *L*_*i*_ *p*_*ig*_ and variance 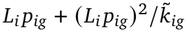. The terminal Poisson sampler is applied exactly once.

Dispersion follows the realized class template where a class-mean template exists, and otherwise the baseline profile.

At nominal mean *m*_*cg*_,

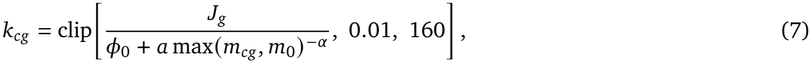

where *J*_*g*_ is lognormal gene jitter, *ϕ*_0_ = 0.1, *m*_0_ = 0.1, *α* = 1.2, and *a* is drawn log-uniformly from 0.05–2.0. For the enabled age-dependent noise multiplier 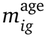, the sampler uses the effective shape 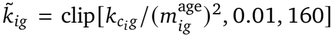. Without this modifier, 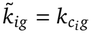. The fitted dispersion is an effective observed-variation model. It does not identify all real overdispersion as technical noise. The full configuration has explicit observation dropout disabled. Study-specific detection and structural gene absence are available for their named prior ablations. The simulator additionally supports technical observation effects, described separately in the supplement.

#### Software interfaces and streaming

The software exposes three coordinated interfaces: prior configurations, a stream of training tasks, and annotated dataset export. The kernel of the trained prior uses NumPy computations ^112^.

scPFN’s task producer uses spawned CPU workers with bounded prefetch and deterministic result delivery. Fixed biology banks amortize experiment initialization across multiple support/query views, while prefetch permits CPU production to overlap model consumption. Counts are stored as uint16 only when all values are exactly representable, otherwise retaining int32. There is no count clipping to meet a storage width. The model-neutral fine-tuning bank stores expression views and local labels before model-specific preprocessing, allowing the same scPrior tasks to be consumed in different model environments.

For independent simulation use, the command-line interface writes simulated datasets as AnnData ^113^ files with sparse observed counts and the cell type, donor and donor covariates of every cell. Working memory for direct generation scales with the microbatch’s cell-by-gene arrays plus fixed biological state. Exported datasets and prefetched banks add their own storage. The supplement specifies these memory terms.

#### Simulator parameter distributions and reusable software interfaces

Supplementary Table 24 describes the full configuration. Intervals denote distributions across independently seeded experiments, not confidence intervals. The base configuration and named ablation arms retain separate configuration records. Values in this table must not be retroactively assigned to every training phase. Integer counts are drawn on inclusive integer ranges. Class-signal, residual-cell, group-nuisance, class/domain-interaction and trajectory energies are log-uniform, as are intermittent-marker log-effect/amplitude SD and the dispersion jitter’s log-SD. Fractions, correlation magnitude, hierarchy/subtype parameters, structured-state parameters and donor-library hyperparameters use uniform draws on their stated ranges. Program activation probabilities are uniform draws per program. Program size is lognormal around the drawn median with log-SD 0.7, clipped to 2–*G* /4 genes. Positive state-program loadings have lognormal log-SD 0.5. Nonlinear-metadata density and energy are uniform, whereas kernel-reuse size is an integer draw.

**Supplementary Table 24.** Parameters of scPrior in its full configuration.

| Component | Specification | Interpretation |
|---|---|---|
| Experiment topology | 4 studies; 1 batch/study; 16 generated donors; training bank uses 8 donors | Group identities are generated before episode selection. |
| Training bank | 8 × 8 × 256 cells; 8,192 genes | Donor × cell type × cells per type; 16,384 cells/bank. |
| Biological families | Mean programs : marker multimodality : signed covariance, 2:1:1 | Fixed family schedule for consecutive bank roots. |
| Baseline body | Lognormal log-SD 1.5–2.3 | Procedural anonymous gene abun-dance. |
| High-abundance component | Probability 0.001–0.025; log-location 4.0–6.3; log-scale 0.3–1.0 | Maximum normalized baseline gene share 0.1. |
| Mean programs | 24 programs; gene fraction 0.015–0.16; at least 24 genes; loading 0.30–3.00 | Class energy 0.03–2.0. |
| Marker-family stable pro-grams | 24 programs; gene fraction 0.03–0.08; at least 24 genes; loading 0.5–2.0 | Stable class energy 0.05–2.0. |
| Intermittent markers | Gene fraction 0.002–0.05; at least 8 genes; activation 0.15–0.85 | Log-effect 0.35–2.0; log-amplitude SD 0.05–0.60. |
| Class hierarchy | 2–4 levels; level SD ratio 0.3–1.0 | Marker fraction 0.003–0.02; log-effect 1.75–3.25. |
| Class bounds | Metric proportional to baseline<sup>0.5</sup>; satura-tion 4.5 | Maximum class-template gene share 0.35; 16 admission attempts. |
| Hidden subtypes | Activation probability 0.3–0.8; 2–4 sub-types; energy ratio 0.2–2.0 | Dirichlet-weighted centering after satu-ration. |
| Covariance family | 6 programs; gene fraction 0.05–0.08; load-ing 0.9–1.1 | Energy 0.07–0.12; pair correlation mag-nitude 0.75–0.95. |
| Cell-state energy | 0.03–0.12 for each family | Baseline-weighted energy metric. |
| Structured cell state | Fraction 0.7–0.95; 8–20 programs; median size 80–250 genes | Activation 0.1–0.5; shared fraction 0.7–0.95. |
| Structured-state modifiers | Quality weight 0.02–0.1; abundance power 0.6–1.0 | Mean compensation 0.3–0.7; donor program-logit SD 0.5–1.0. |
| Group nuisance energy | Study 0.003–0.03; batch 0.003–0.03; donor 0.002–0.015 | Gene-wise shifts independent of target labels. |
| Class/domain interactions | Enabled probability 0.25 | Study energy 0.001–0.035; donor en-ergy 0.001–0.045. |
| Trajectory | Probability 0.25; energy 0.001–0.040 | Position-jitter SD 0–0.20. |
| Linear metadata | Selected-target multiplier 0.25; other-metadata multiplier 0.6 | Scaling follows effect normalization; donor aging is separate. |
| Nonlinear metadata | Gene density 0.02–0.05; shared-kernel group size 20–100; energy 0.003–0.02 | Direct age kernels excluded while the clock is active. |
| Age and sex | Age 60–90, rounded; binary sex threshold 0.5 and steepness 10 | Public variables derived from generated copula metadata. |
| Aging coordinate | Fixed depth 1,500; normalized log1p counts; 105 maximum steps | Ages mapped using fixed bounds 5–110. |
| Aging noise | Initial SD 0.01; step SD 0.005; donor-rate log-SD 0.2 | Prepared donor-specific clipped maps; pre-normalization fold bounds *e*<sup>−1</sup>–*e*<sup>1</sup>. |
| Aging gene-rate mixture | Noisy fraction 0.1–0.3; noisy log-SD 0.5–1.0 | Quiet scale maximum 0.2; donor jitter SD 0.1. |
| Age-dependent cell noise | Gene fraction 0.05–0.2; increasing fraction 0.6–0.67 | Susceptible-class fraction 0.5–0.8; slope 0.05–0.25; expected log-state shift pre-served. |
| Directional age effects | Gene fraction 0.02–0.1; negative fraction 0.6–0.9 | Energy 0.001–0.01. |
| Library hierarchy | Global log-mean 7.53; base study/batch/cell SD 0.443/0.45/0.50 | Study/batch multipliers 0.3–1.0; cell multiplier 1.0–1.65. |
| Donor library | SD 0.2–0.45; global log-offset −0.6–0 | Minimum library 50. |
| Mean-dependent dispersion | *ϕ*<sub>0</sub> = 0.1, *m*<sub>0</sub> = 0.1, exponent 1.2; ampli-tude log-uniform 0.05–2.0 | Class-template reference; gamma-shape bounds 0.01–160; lognormal jitter SD 0.3–0.8. |
| Observation dropout | Disabled in principal configuration | Study-specific detection and absence be-long to named ablations. |
| Bank composition | Global Dirichlet concentration 1–3; donor concentration 2–10 | At least 64 available rows; age-composition class fraction 0.2–0.3 and log-effect −0.5–0.5. |
| Low-count bank QC | Redraw cells below 20 observed counts, up to 8 technical redraws | Keep the highest-count candidate; banks containing any zero-count cell are rejected. |

#### Reusable components and execution boundaries

Optional capabilities in Supplementary Table 25 are software interfaces or separately evaluated interventions, not additional unreported components of the principal prior.

**Supplementary Table 25.** Simulator software capabilities and their relationship to the evaluated system.

| Component | Implemented capability | Usage boundary |
|---|---|---|
| Experiment assembly | Configurable cell hierarchy and donor meta-data | Principal tasks use the controlled four-study topology. |
| Biological providers | Procedural task families | scPFN uses the mixed task provider. |
| Observation effects | Library scaling, overdispersion, dropout, am-bient mixture, doublets, panel masks, 5′/3′ bias and FFPE decay | General simulator options; the princi-pal task-owned observation model is specified in the Methods. |
| Controlled prior interventions | Additional donor cohorts, study detection and gene absence | Used only where the named ablation activates the corresponding block. |
| Independent producers | Spawned CPU processes, bounded prefetch and deterministic task order | Implemented by the scPFN adapter around independently initialized DGPs. |
| Task reuse | Count banks and metadata | Different targets and support/query views reuse fixed biological counts. |
| Annotated export | AnnData with sparse observed counts, writ-ten as H5AD | Cell type, donor and donor covariates are exported with the counts. |
| Ground truth and provenance | Separate public and hidden donor metadata, seeds and array hashes | Hidden state is excluded from model-facing episode payloads. |
| Serialization | Reconstruct task datasets from configuration and seed | Worker processes rebuild datasets from the configuration. |

#### Usage

Examples for simulating datasets and for drawing training tasks are given in the README of the code repository (Code availability). Generation remains on CPU. Downstream model code can transfer its selected tensors to an accelerator.

#### Memory and numerical representation

Let *B* be the simulation microbatch size and *G* the gene count. The active generator holds several dense *B* × *G* arrays plus experiment-level class/program/donor state. The constant depends on which biological blocks are enabled. The scPFN fixed-bank path uses materialization batches of 64 cells and releases simulator objects after bank production. One 16,384-cell, 8,192-gene bank occupies 512 MiB as int32 or 256 MiB when losslessly stored as uint16, excluding metadata. Active and prefetched banks add to this memory. Prepared donor-aging maps cost *O* (*TG*) once per donor for *T* walk steps and *O* (*G*) per subsequent application, preserving each intermediate clipping operation.

#### Further timing measurements

A separate benchmark streamed one million cells (62 datasets of 16,384 cells and 8,192 genes) with 1, 8 and 16 pinned single-thread CPU workers for scPrior, in three repeats, and with 1 and 16 for Splat, and ten million cells with 16 workers for scPrior. Wall time, cells per second and peak memory per worker were recorded with `/usr/bin/time`. Four further sets of measurements used the same protocol. First, scPrior and Splat were timed on one core for datasets of 4,096 to 262,144 cells with 8,192 genes and of 2,048 to 32,768 genes with 16,384 cells. For scPrior we changed the number of cells per donor and cell type and the number of genes and kept every other setting of the trained prior. Only datasets of 16,384 cells and 8,192 genes were used in training. Scaling exponents are least-squares slopes of the logarithm of time on the logarithm of size. Second, the other simulators were given 16 cores. scDesign3 is the only one with an option to use several cores for one dataset, and it was run with this option at 2,048 and at 8,192 genes. splatPop was run as 16 independent processes. SymSim and SERGIO have no such option and exceed the two-hour cap per dataset on one core, so they were not run again. Third, we read from the training log of scPFN how much of its time training waited for simulated data, as the summed time spent fetching tasks divided by the summed time of all updates, and how many simulated datasets it consumed per hour during updates 1 to 40,000, 40,001 to 64,000, 64,001 to 80,000 and 80,001 to 96,000. The first three segments used the base configuration and the last the full configuration. Each training run used one GPU and eight simulator workers. Fourth, scPrior streamed ten million cells (611 datasets) with 32 and 64 workers, and Splat one million cells with 32 processes. In every stream of ten million cells, also the earlier one with 16 workers, the same dataset draw failed a construction check of the simulator and stopped its worker. The datasets of that worker were not counted, which left 573, 592 and 601 datasets with 16, 32 and 64 workers, and rates refer to the cells of the counted datasets. In the one-core grid, which ran 16 measurements side by side, the training-size dataset took 45.5 s. scDesign3 was also run to generate one million cells of 2,048 genes on one core, with its memory limited to 256 GiB. Memory is the peak resident memory of a process.

#### Calibration and test of the technical observation effects

For each effect, a signature that the effect changes was computed for the samples, datasets and pairs of datasets of these atlases and for simulated data over a grid of effect strengths. The range of strengths was chosen whose simulated signatures cover those of the atlases. Ambient RNA, 5′ and length bias and the batch gene scale could be calibrated in this way, and logistic dropout only at mild values. Doublets, FFPE decay, the plate gene scale, expression jitter and panel masks were not identifiable from these data and kept the package defaults. The calibrated stack was then tested on the five held-out atlases of the plausibility analysis. For each of the nine statistics above, its distance to the atlases was allowed to exceed that of the prior without technical effects by at most the tolerance, which is the largest distance between two halves of the same atlas.

#### Support summaries and same-gene neural relations

The support encoder applies a shared multilayer perceptron independently to each cell–gene pair. Its features include expression, standardized expression and detection, support-wide and class-specific moments, and, for count inputs, square-root composition (full definitions below). The two input projections have widths 10 → 64 and 9 → 64 for count and processed inputs, respectively, followed by GELU, a 64 → 64 linear map and layer normalization. For a sequence of gene features *h*_*g*_, both the support and relation encoders use the symmetric reduction

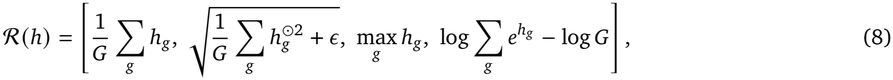

with componentwise operations. This retains average, energy, extreme and smoothly aggregated responses while allowing arbitrary gene counts and permutations, in the spirit of set-based representations ^53^. The resulting 256-dimensional support-row vector is projected to 448 dimensions, followed by three residual, pre-normalized multilayer perceptron blocks with hidden width 1,792.

Within class *c*, learned inducing queries assign weights to support rows. If *e*_*i*_ is the row embedding and *ē*_*c*_ its class mean, summary *k* has weights

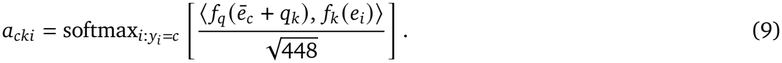

Here *f*_*q*_ and *f*_*k*_ are learned affine maps from 448 to 448 dimensions. The implementation allocates eight summary slots and activates min(*n*_*c*_, 4), where *n*_*c*_ is class support size. Inactive slots are masked. At one support cell per class, precisely one summary is active. Each summary is a weighted average of the per-gene support views, retaining the correspondence between a query gene and that same gene in the support.

For every query *q*, class *c*, summary *k* and gene *g*, the relation input concatenates the query view, the weighted support view, their elementwise product and absolute difference, and additional support statistics and row-level covariates. It has 28 channels for counts or 22 for processed expression. Separate 28 /22 → 448 projections feed a shared GELU–linear–layer-normalization network producing 224 relation channels. Applying equation 8 across genes yields an 896-dimensional vector for each query–class–summary combination. A linear projection, GELU and layer normalization map this vector to 448 dimensions, and a learned summary-role embedding is added.

Eight learned program queries cross-attend to the active summary tokens using eight attention heads. The attended output is added to the program queries and layer-normalized. A learned token specifying count or processed mode is prepended, and the resulting nine tokens pass through two pre-normalized transformer layers ^54^, each with eight heads, width 448, feed-forward width 1,792, GELU and zero dropout. Mean and maximum pooling over the eight transformed program tokens, excluding the mode token, yields an 896-dimensional vector *h*_*qc*_. The direct classifier is a 896 → 448 → 1 multilayer perceptron with GELU, producing one unbounded neural logit per class. Its output contains no fixed analytic score or residual correction to an external classifier. Support-derived analytic quantities are input features only. The backbone without the gene–gene operator has 11,925,345 learned parameters.

#### Support-fitted gene–gene operator

The operator supplies joint gene information to the neural relation and classification paths. It estimates pooled within-class covariance from the support-standardized vectors in equation 1. Let *μ*_*c*_ be the class mean of these vectors, 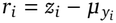, and *ν* = ∑_*c*_ max(*n*_*c*_ − 1, 0). A gene is support-variable if its maximum and minimum standardized support values differ. All other genes are masked from the operator, including its distances and channels. On the *G*_*\**_ support-variable genes, for *ν* > 0, define

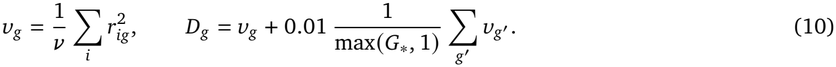

If the additive floor is at most 10^−10^, it is replaced by 1. If *ν* = 0, the diagonal is the identity. These safeguards keep completely constant or within-class constant support finite. Masked genes have zero inverse scale.

We diagonalize the support-row Gram matrix of 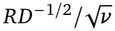 in float64. From its leading eigenvalues *η* _*j*_ and eigenvectors, we recover orthonormal gene loadings *U* in the diagonally standardized coordinates. The number of candidate components is at most min (32, ⌊*ν*/2⌋, *N*). Retained spikes are *λ* _*j*_ = max (*η* _*j*_ − 1, 0), with zero-spike components discarded. The implied covariance is

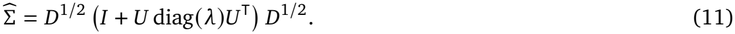

This pooled estimator has no per-class low-rank subspaces. It is fitted without gradients from support cells alone. No trainable covariance matrix or gene-identity embedding is introduced.

For query–class difference *d*_*qc*_ = *z*_*q*_ − *μ*_*c*_, put *a*_*qc*_ = *D*^− 1/2^ *d*_*qc*_ and *b*_*qc*_ = *U*^T^*a*_*qc*_. The squared Mahalanobis distance and whitened difference are

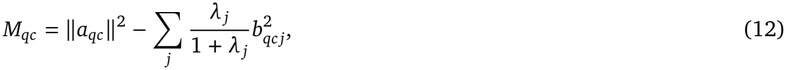

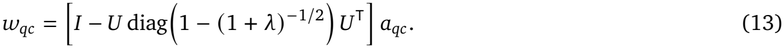

Before clipping, ∥*w*_*qc*_ ∥^2^ = *M*_*qc*_. Computed distances are lower-bounded by zero to remove round-off artifacts. The gate

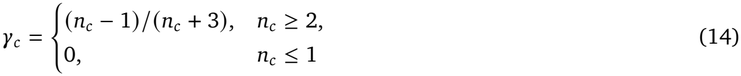

sets the operator’s contribution to exactly zero for one-shot classes. The gene channel is *γ*_*c*_ clip(*w*_*qcg*_, −8, 8)/4. A bias-free 1 → 448 projection adds this channel to the relation network’s input projection, shared across summaries.

The second path provides class-comparative operator information to the classifier. With C_+_ = {*c* : *n*_*c*_ ≥ 2}, define

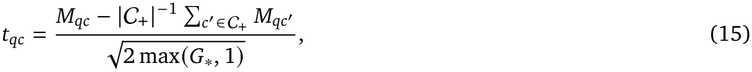

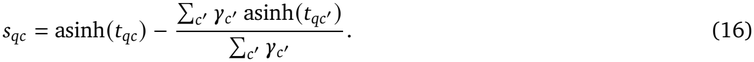

Empty-set denominators are replaced by 1. All contributions then vanish through the gate. If *r* is the retained pooled rank, the three inputs are *u*_*qc*_ = (*γ*_*c*_ *s*_*qc*_, *γ*_*c*_*r*/32, *γ*_*c*_). A 3 → 448 → 896 GELU multilayer perceptron *f* modifies the classifier input as *h*_*qc*_ + *γ*_*c*_ *f* (*u*_*qc*_). Thus both the scalar inputs and the head output are gated. The second centering in equation 16 ensures ∑_*c*_ *γ*_*c*_ *s*_*qc*_ = 0 even for unequal support sizes. The gene projection and the output layer of *f* are initialized to zero, preserving the common parent model’s predictions at initialization. These paths add 404,544 parameters, giving 12,329,889 parameters in total.

We distinguish three trained arms: no operator, diagonal operator and full operator. The diagonal arm uses equations 10–16 with no low-rank correction, 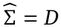, while retaining the full support fit’s rank scalar *r*/32. Its neural dimensions, gate and initialization match the full arm. The no-operator arm omits both added neural paths. All three arms continue from the same no-operator parent with matched task schedules. Separately, operator-off and rank-zero interventions remove pathways or low-rank corrections during inference with trained parameters fixed. These interventions measure dependence of an existing predictor on its operator. They are not substitutes for training the corresponding ablation. One-shot gating likewise does not require independently trained arms to agree, because their shared backbone parameters can diverge during training.

### Reusable simulated banks, task sampling and optimization

The trainer receives simulated counts from scPrior through a deterministic bank interface. Each independently seeded bank contains eight donors, eight cell types and 256 cells per donor–type combination at 8,192 parent genes. Thirty-two episodes reuse each bank with separately sampled targets, cells, gene panels, gene orders and class-label permutations. Four banks are interleaved, with one episode per bank in each four-task optimizer opportunity. Reuse therefore increases task exposure without creating additional independent biological datasets. During bank construction in the full configuration, a row with fewer than twenty counts receives up to eight technical redraws at the same biological coordinates. The highest-count attempt is retained, stopping when the threshold is reached. Any remaining zero-count row invalidates the bank.

Targets comprise binary donor metadata, four-category donor metadata, cell type and donor identity. Metadata targets use one query donor per label and other eligible donors as support, within one selected cell type. Cell-type targets use two query donors and six support donors. Donor-identity tasks use the same donor classes but disjoint support and query cells. They consequently train identification, not transfer of a phenotype to unseen donors. The first 32 cells of every donor–type combination are reserved for diagnostics. Support cells are sampled by cycling across eligible donors. Metadata values are assigned native binary labels or rank-based binary/four-category labels without splitting ties. Incompatible target fields are replaced by other eligible fields, and a bank with no compatible target produces a recorded zero-weight task.

Support budgets are drawn from 1, 10 and 100 cells per class with probability 0.25 each, 2, 4, 8 and 16 with probability 0.04 each, and 32 and 64 with probability 0.045 each. Requested gene panels contain 2,048, 4,096 or 8,192 genes, sampled without replacement and permuted jointly for support and query. A 12.5-million-element cap reduces gene width when necessary while preserving requested cell counts. The nominal query budget is 100 cells per class. In the cell-type tasks of the full configuration, the total 100*C* is distributed according to available class frequencies. The curriculum laws, target allocation and admission rules are specified in Supplementary Table 27.

The evaluated model was trained on 320,000 scheduled episodes from 10,000 banks of the base configuration, followed by 64,000 episodes from 2,000 banks of the full configuration. The gene–gene paths were added at the start of this 64,000-episode stage. There were 96,000 optimizer opportunities in total, and 276,828 episodes contributed nonzero loss, including all 64,000 final-stage episodes. These are distinct from the number of banks or simulated cells. All scPFN arms use model seed 42 and task-stream seed 15113. The endpoint was the declared training milestone, rather than a checkpoint selected by maximum real-panel accuracy. Summary statistics of real datasets set the parameter ranges of the simulator, and the development panels served to choose between model variants.

The objective is mean query cross-entropy within each task, averaged uniformly over accepted tasks in an optimizer opportunity. Rejected tasks contribute zero weight. An opportunity with no accepted task does not apply an optimizer step. AdamW ^55^ uses *β*_1_ = 0.9, *β*_2_ = 0.999 and weight decay 10^−4^. Its learning-rate multiplier has 8,000 warm-up opportunities and cosine decay to a 0.1 floor over a 200,000-opportunity horizon. The base rate is 10^−4^ for the first 40,000 opportunities and 10^−5^ thereafter. At the operator stage, pre-existing Adam moments and counters are restored by parameter name. New operator parameters start with fresh optimizer state and use ten times the backbone rate, multiplied by a linear 1,000-opportunity ramp. Backbone and operator parameter groups are separately clipped to gradient norm 5. Training uses PyTorch ^114^ with bfloat16 autocast on one NVIDIA H100 80-GB GPU per run. Feature statistics and losses use float32 and the covariance fit uses float64. Gene and query–class chunking, and activation checkpointing during training, bound working memory without changing the mathematical reduction.

### Fine-tuning: preprocessing, replay and optimization

Cellular counts were log-normalized and transformed using support-fitted 2k HVGs or a principal-component view with at most 100 components. View choice, preprocessing ensemble choice and randomness were recorded per task. Neither feature selection, standardization nor projection was fitted to query rows. TabICL used its support-fitted ensemble generator, with identity or power normalization, Latin feature shuffling, shifted class labels and outlier threshold 4. Training used one or two ensemble members per scPrior task, averaging their query cross-entropies. Kumo used its own default preprocessing recipe fitted to support rows: four recipe members expose its four numerical transformations, and the task plan selects one or two members for gradient accumulation. Gradients pass through the classifier behind Kumo’s class-count wrapper. The module remains in evaluation mode during this differentiable route, which has no dropout or batch-statistic update.

Generic replay tables were drawn from TabICL’s mixed structural-causal-model prior with 5–100 features, at most ten classes, at most 1,024 rows and support fractions between 0.1 and 0.9. For Kumo, replay query rows whose class is absent from support are masked. The update loss averages valid task losses. All three principal fine-tuning arms used float32 training, AdamW with peak learning rate 3 × 10^−5^, zero weight decay, *β* = (0.9, 0.999), 125 linear warm-up updates, cosine decay to zero at update 2,500 and global norm clipping at 1. Recorded invalid tasks were bounded by a cap of 40, rather than silently replaced. Checkpoints at updates 313, 625, 1,250 and 2,500 correspond to approximately 5,000 and exactly 10,000, 20,000 and 40,000 scPrior tasks. Evaluation used each model’s deployment preprocessing. Kumo used eight ensemble members for the small model and 16 for the large model, with seed 0. No additional supervised head was fitted for these in-context predictions.

#### scPFN feature definitions and tensor dimensions

The feature definitions below specify the count and processed branches of the same predictor. Let *b*_*ig*_ = **1**(*x*_*ig*_ > 0), *f*_*i*_ = *G*^−1^∑_*g*_ *b*_*ig*_, and let 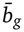 and 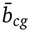 denote support-wide and class-specific detection fractions. Support-wide and class-specific population moments of *ℓ* are (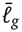, *s*_*g*_) and (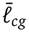, *s*_*cg*_), respectively. Define 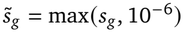. This floored support-wide standard deviation is used both in equation 1 and in the neural input features. Class-specific standard deviations are descriptive features and can be zero. For count inputs, define 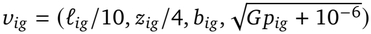. The processed view omits the fourth component. All row depths and detection fractions use the delivered gene panel, rather than a gene chunk.

The support-gene input consists, in order, of *v*_*ig*_, 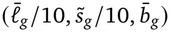 and 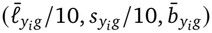. This gives ten count channels or nine processed channels. The support summary is 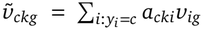. The relation input begins with 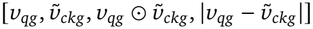. It then appends the three support-wide and three class-specific gene statistics above. In count mode, its row-level features are log (1 + *d*_*q*_)/ 12, *f*_*q*_, the summary-weighted support log (1 + *d*_*i*_) /12, and the summary-weighted support *f*_*i*_. Processed mode contains only the two detection features. Both modes finish with log (1 + *n*_*c*_)/ log (101) and the alignment channel 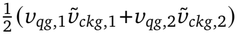. Thus the dimensions are 16 + 6 + 4 + 1 + 1 = 28 and 12 + 6 + 2 + 1 + 1 = 22.

Support-row and relation reductions use population RMS, not standard deviation, and log-mean-exp, not unnormalized log-sum-exp. Gene chunks accumulate sums, sums of squares, maxima and log-sum-exp before normalization by the total gene count. The reference configuration uses 1,024 genes and 32 query–class pairs per chunk. The padded summary dimension is eight, of which at most four entries per class are active. Relation representations therefore have logical dimensions *Q* × *C* × 8 × *G* × 224, but are reduced in chunks rather than materialized in full. Summary tokens have dimensions *Q* × *C* × 8 × 448, program tokens *Q* × *C* × 8 × 448, and logits *Q* × *C*. Masks exclude inactive summaries from cross-attention. No positional encoding is attached to gene columns, support rows or query rows. Joint permutation of support and query genes leaves the prediction unchanged up to floating-point arithmetic. Support-row permutations and relabeling classes have the corresponding invariant/equivariant action.

The gene–gene fit uses the class means of clipped standardized expression, which generally differ from standardizing the un-clipped class means. For a support-variable gene with zero within-class variance, the shared diagonal floor remains active. A gene constant across every support row is excluded even if a query value differs. Eigenvectors are obtained from the *N* × *N* support Gram matrix and mapped to gene coordinates. The implementation does not construct a dense *G* × *G* covariance. Float64 factors are detached from automatic differentiation, while the gene channel and three pair scalars are returned in float32. The operator’s two learned integration maps remain differentiable. The operator therefore represents statistical dependence estimated from the prompt, without interpreting covariance as a directed or causal gene network.

**Supplementary Table 26.** scPFN architecture and learned parameter counts. The diagonal and full gene–gene arms have the same learned parameter shapes and counts. The covariance estimator itself has no learned parameters.

| Component | Dimensions and computation | Parameters |
|---|---|---|
| Support-gene encoder | Count 10 → 64; processed 9 → 64; GELU; shared 64 → 64; layer normalization | 5,632 |
| Support-row projection | Four 64-channel reductions; 256 → 448; GELU; layer normalization | 116,032 |
| Support-row residual blocks | Three blocks: layer normalization; 448 → 1, 792 → 448; GELU | 4,826,304 |
| Summary query projection | 448 → 448 | 201,152 |
| Summary key projection | 448 → 448 | 201,152 |
| Summary queries | Eight learned vectors of width 448 | 3,584 |
| Summary roles | Eight learned vectors of width 448 | 3,584 |
| Relation encoder | Count 28 → 448; processed 22 → 448; GELU; shared 448 → 224; layer normalization; includes 448 operator-stem parameters | 124,768 |
| Relation reduction projection | Four 224-channel reductions; 896 → 448; GELU; layer normalization | 402,752 |
| Program queries | Eight learned vectors of width 448 | 3,584 |
| Program cross-attention | Width 448; eight heads | 804,608 |
| Cross-attention normalization | Layer normalization, width 448 | 896 |
| Observation-mode embeddings | Two learned vectors of width 448 | 896 |
| Program transformer | Two pre-normalized layers; width 448; eight heads; feed-forward width 1,792; GELU; no dropout | 4,828,544 |
| Direct classifier | Program mean/max; 896 → 448 → 1; GELU | 402,305 |
| Operator scalar head | Three scalars; 3 → 448 → 896; GELU | 404,096 |
| Total, diagonal or full operator | Includes the operator’s 448-weight gene stem and 404,096-parameter scalar head | **12,329,889** |
| Total, no operator | Same backbone with both operator integration paths absent | **11,925,345** |

#### Training distributions, objectives and checkpoint reconstruction

For zero-based bank index *j*, define *p*_*j*_ = clip ((*j* − 1, 000) / 9, 000, 0, 1). The probabilities of binary metadata, categorical metadata, cell type and donor identity are (1 − 0.4*p*_*j*_, 0.2*p*_*j*_, 0.15*p*_*j*_, 0.05*p*_*j*_). Binary and categorical tasks have two and four classes, respectively. Cell-type and donor-identity tasks draw uniformly from two, four, six and eight classes. Requested panel width is 2,048 before bank 1,000 and thereafter has probabilities (1 − 0.7*p*_*j*_, 0.35*p*_*j*_, 0.35*p*_*j*_) for 2,048, 4,096 and 8,192 genes. These are requested widths. The memory cap can reduce them. Natural-frequency query allocation imposes a floor of ten cells per class, caps allocations by available cells and adjusts rounding to retain the nominal 100*C* total when feasible. Metadata targets select the bank’s dominant non-age covariate with probability one-half and otherwise draw an eligible metadata field. Age can be a target from bank 10,000. Its generative effects need not be absent before it becomes a supervised target.

Let A_*t*_ be accepted tasks in optimizer opportu nity *t*, and *Q*_*e*_ the query count in task *e*. The objective is In the base-configuration stage, admission is applied with probability 1 − *j* / 10, 000. On separate diagnostic cells (16 support and 16 query cells per class), the better of the empirical-Bayes negative-binomial and combined raw/standardized-expression similarity controls must achieve accuracy at least 1 /*C* + 0.10. A nearest-class-mean rule using only support-standardized log depth and detection fraction must score strictly more than 0.025 lower than that best control. Balanced diagnostic class sizes make accuracy equal balanced accuracy here. A rejected episode has zero training weight. The filter is inactive from bank 10,000. It does not use scPFN predictions or the cells used to calculate its training loss. Admission labels indicate performance of these diagnostic rules, not a proof that rejected tasks contain no biological information.

Let *A*_*t*_ be accepted tasks in optimizer opportunity *t*, and *Q*_*e*_ the query count in task *e*. The objective is

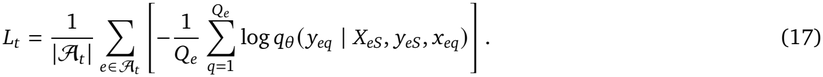

The normalization is over tasks, rather than pooling all query cells across tasks. Within a task it is ordinary query cross-entropy, without class weighting. No auxiliary distillation, reconstruction or contrastive objective is applied to the direct model. For *t* ≤ 8, 000, the learning-rate multiplier is *t*/8, 000. Subsequently it is 0.1 + 0.45 [1 + cos (*π* (*t* − 8, 000)/192, 000)]. The continuation retains this global schedule rather than restarting the warm-up. Its operator group multiplies the backbone rate by 10 min (1, max (0, *t* − 80, 000)/ 1, 000).

The base-configuration stage includes the specified retention of the early biological task distribution in one-half of banks after bank 5,000. This is a sampling component of that stage. In the full-configuration continuation, the early-prior flag is retained in task records but does not activate the baseline expression generator. Each continuation restores model weights, Adam moments, random-number states, task positions and receipt chains. This state restoration matters because parameters can have different optimizer step counters after admission filtering or mode-specific updates. The full and diagonal operators retain the parent tensor values and add only their declared, initially silent integration paths. Full training reproducibility therefore requires the staged recipe and parent state, rather than training a randomly initialized final architecture for 384,000 episodes on a single stationary prior.

The task-mixture comparison adds 16,000 episodes (4,000 update opportunities) to the same full-operator endpoint. Its targeted distribution assigns cell type and donor identity in a 3:1 ratio and skips signed-covariance banks. The reference continuation keeps the parent distribution. Both retain the architecture and optimization policy. The targeted arm keeps 500 banks but skips 166 intervening candidates, so its bank index reaches 12,665. Its training receipt’s 12,500 cumulative accepted-bank count must not be interpreted as the largest candidate index. The arms also deliver different cell counts per update, which is part of this distributional intervention.

**Supplementary Table 27.** Training and fine-tuning recipes. Counts distinguish independent simulated banks, scheduled tasks, tasks contributing loss and optimizer opportunities. The nominal 5,000-task fine-tuning milestone is update 313 and therefore contains 5,008 scPrior task slots.

| Setting | Evaluated configuration |
|---|---|
| Simulated bank | Eight donors × eight cell types × 256 cells, 8,192 genes; first 32 cells per donor–type reserved for diagnostics |
| Reuse and batch | 32 task views per bank; four interleaved banks; four scheduled tasks per opti-mizer opportunity |
| Support sizes | *B* = 1, 10, 100: probability 0.25 each; *B* = 2, 4, 8, 16: 0.04 each; *B* = 32, 64: 0.045 each |
| Query and element budget | Nominal 100 queries per class; frequency-weighted allocation for cell-type tasks of the full configuration; at most 12.5 million delivered matrix elements |
| Observation mixture | 70% raw-count and 30% processed-expression tasks |
| Initial stage, base configuration | 10,000 banks; 320,000 scheduled and 212,828 loss-bearing episodes; 80,000 optimizer opportunities |
| Continuation, full configuration | 2,000 additional banks; 64,000 scheduled and loss-bearing episodes; 16,000 additional optimizer opportunities |
| Principal endpoint | 12,000 banks; 384,000 scheduled and 276,828 loss-bearing episodes; 96,000 optimizer opportunities |
| scPFN random seeds | Model seed 42; task-stream seed 15113; one model initialization lineage |
| scPFN optimizer | AdamW; *β* = (0.9, 0.999); weight decay 10<sup>−4</sup>; groupwise gradient norm clipping at 5 |
| scPFN learning rate | Base 10<sup>−4</sup> through opportunity 40,000, 10<sup>−5</sup> thereafter; 8,000-step warm-up; cosine floor 0.1; horizon 200,000; operator group 10× backbone rate with a 1,000-step ramp from 80,000 |
| scPFN numerical policy | Float32 parameters/statistics/losses; bfloat16 neural autocast; float64 support covariance; gene/pair chunks 1,024/32 |
| Task-mixture continuation | Additional 500 accepted banks and 16,000 episodes; 4,000 opportunities; stan-dard distribution versus cell type:donor identity 3 : 1 with signed-covariance banks excluded |
| Tabular initialization | Released TabICL, 27,552,258 parameters; Kumo small, 27,458,266; Kumo large, 213,668,250 |
| Tabular task stream | Shared 40,000 scPrior tasks plus 10,000 generic replay tables; 16+4 tasks per update; 2,500 updates |
| Tabular task geometry | Support 1/10/100 in exact thirds; 32 queries per class; at most eight cellular classes; support-fitted 2k HVGs or at most 100 principal components |
| Tabular optimization | AdamW; model seed 42; *β* = (0.9, 0.999); zero weight decay; peak rate 3×10<sup>−5</sup>; 125 warm-up updates; cosine to zero at 2,500; norm clipping 1; float32 training |
| Fine-tuning milestones | Updates 313, 625, 1,250 and 2,500; approximately 5,000 and exactly 10,000, 20,000 and 40,000 scPrior task slots |
| Prior-content proxy endpoint | Update 625 (10,000 scPrior tasks), retaining the 2,500-update learning-rate horizon; task-draw replicates distinguished from model-seed replicates |

#### Prior ablations

Four ablations test three properties of real experiments that the trained prior leaves out: studies that differ in which genes they measure and how efficiently they detect transcripts, experiments with many donors and studies, and gene panels wider than 8,192 genes. Each ablation continues the reference model from update 96,000 for 4,000 updates with the seeds, learning-rate schedule and task schedule of the reference continuation of the task-mixture comparison, which serves as the control. Task family, support budget and queries per class equal the control’s task by task, and so does the panel width except where stated. The ablations therefore differ from the control only in the simulated datasets and, for large studies, in how tasks draw donors and studies from them. The ablations and their motivation were recorded before any of them was trained or scored. None of them informed the reference model, and all four are reported.

##### Study observation

Each of a dataset’s four studies loses, with probability 2/3, a random set of genes that are zero in every cell of that study. Their fraction is drawn uniformly between 0.2% and 30% of the genes. Each study also has its own detection curve, which multiplies a gene’s expected count *μ* by *σ* (*a*_*s*_ + *b*_*s*_ log (1+ *μ*)) before the Poisson draw, with *a*_*s*_ ~ *U* (0.5, 4) and *b*_*s*_ ~ *U* (0.7, 1.2) drawn per study. The reference prior has neither effect.

##### Large studies

Each dataset holds *D* donors in *S* studies, with *D* log-uniform between 16 and 256, *S* log-uniform between 4 and 32 but at most *D* / 2, and study sizes of two donors plus a Dirichlet–multinomial share of the remaining donors. The control’s eight donors in four studies form the first block, unchanged. Further studies and donors are new simulator instances on the same cell-type biology, with their own study, batch and donor effects. Tasks on the enlarged dataset draw from min (224, ⌊4,096 /*D*⌋) cells per donor and cell type. Cell-type tasks hold out whole studies: a quarter of the studies, and at least one, supply the queries and the others the support, with 1 to 32 support donors per class (log-uniform). Donor-metadata tasks label all *D* donors and use 1 to 64 support donors per class (log-uniform) and 4 to 16 query donors per class, disjoint from the support donors. Donor-identity tasks are unchanged.

##### Wide panels

Each dataset gains 24,576 genes at expression ranks 8,193 to 32,768, appended to its 8,192 genes, which stay unchanged. The abundance of the added genes follows the rank–abundance curve of real atlases. For each variable (cell type, donor, sex, age, disease-like covariates and study), the probability that an added gene responds and the size of its response follow per-rank laws measured on the seven noise-calibration atlases that are not evaluation datasets and, for donor-level variables, on ROSMAP aggregate statistics. Effect sizes were scaled so that each variable’s share of effect energy beyond rank 8,192 matches the measured share, except for age and sex-chromosome genes, which take the measured magnitudes directly. Extending the simulator’s own rule, under which each variable affects a fixed share of all genes regardless of their expression, to 32,768 genes would have placed most responsive genes beyond rank 8,192, whereas real atlases place a minority there. Before training, the added genes had to reproduce the atlases’ per-rank abundance statistics within their split-half variation wherever these were measurable, the shares of cell-type and donor responsive genes beyond rank 8,192 had to lie within the atlases’ range, and the change in nearest-centroid accuracy from 8,192 to 32,768 genes had to stay within the atlases’ change from their 8,192 most expressed genes to all genes. The added genes scale with each cell’s simulated library, which is smaller than the atlases’, so they are detected less often than in the atlases. Tasks whose control panel had 8,192 genes were redrawn with 8,192, 16,384 or 32,768 genes, one third each, and a wide panel holds every original gene plus a random subset of the added genes.

##### Combined

The fourth ablation combines the other three: large-study datasets in which every simulator instance carries its own added genes, the study observation effects on all genes, and the panel widths of the wide-panel ablation.

The ablations and the control were scored through the inference route of the main evaluation (all genes) on the cases on which the reference model was scored: the cross-study tasks, the species tasks, the tasks beyond cell type, the core panels, the kidney panels and the cortex panels after removal of the genes that any study did not measure. Each ablation is reported as paired differences against the control and against the reference model, with the cluster bootstrap of the Statistics section for the cross-study tasks, the species tasks and the tasks beyond cell type and *t*-intervals over support draws elsewhere. Supplementary Table 9 lists the results.

#### Tabular preprocessing and fine-tuning interfaces

Cellular episodes are converted to tables with support rows first, followed by query rows. The view builder normalizes counts to log1p counts per 10,000 before selecting genes using support-derived mean-binned dispersion statistics. The PCA view standardizes support rows, clips standardized values to [−10, 10] and retains min (100, *N* − 1, *H*) components, where *H* is the selected feature count. Each component is oriented so its largest absolute loading is positive. Queries undergo the corresponding support-fitted transformations. For TabICL, preprocessing returns an array with dimensions *E* × (*N* + *Q*) × *H*, support labels *E* × *N*, and query targets *E* × *Q*, where *E* ∈ {1, 2} is the ensemble-member count and *H* is the resulting feature width. Feature permutations, shifted class-label patterns and normalization settings are recorded, allowing probabilities to be returned to the original class order. These arrays are produced deterministically from the task plan, independently of worker completion order.

Kumo consumes the same support-fitted cellular views but applies its own support-fitted default recipe, rather than TabICL’s transforms. Its four recipe members and the one/two differentiated members are distinct quantities. One forward/backward pass is accumulated per selected member. Their losses are averaged within task before the task average. Gradient checkpointing is applied to model blocks. Deployment evaluation uses the released library route, including the class-count wrapper, with eight or 16 members for small or large models. Thus a single training member, a cellular episode, an optimizer update and an inference ensemble are not interchangeable exposure units. The fine-tuning interfaces retain checkpoint identity, task and replay array hashes, the consumed task chain, preprocessing settings and invalid-task reasons. External model libraries supply the pretrained model implementations, and the released code supplies the reproducible construction of scPrior tasks, model-specific training adapters and evaluation wrappers.

#### Experimental provenance

Optional capabilities of the software are identified separately from the components enabled in the experiments. Experiment records retain resolved configuration, model/checkpoint identifiers, initialization and task seeds, bank and task receipts, preprocessing settings, and source-array hashes.

#### Evaluation settings and statistical definitions

##### Further analyses of the benchmark results

For TabPFN-3.5 on all genes, the package’s limit on the number of features was lifted. At package defaults its eight estimators then cover at most 6,144 genes, so the variant on all variable genes raised the number of estimators until every gene that varies among the support cells was covered. TabICLv2 was not run on all genes beyond one task because of its memory and time. Time per task is the median duration of one scoring call, which conditions the model on one support draw and classifies all query cells of the task on one NVIDIA H100 GPU with 80 GB, and memory is the highest peak GPU memory over these calls. The logistic-regression scorer that was applied to all genes reproduced the stored result on 2,000 genes for the first draw of every task and budget, and a draw for which it returned no finite log-probabilities counted as failed for either gene set, so that its task was left out at that budget. The scaling analysis used the cross-study tasks with 1, 10 and 100 labeled cells per class and reported balanced accuracy, negative log-likelihood and expected calibration error (15 fixed-width bins) per budget, their paired changes from 10 to 100 cells, the negative log-likelihood under the label-permuted supports of the negative controls, and the difference to scPFN with one labeled cell per class on the tasks whose query cells a foundation model had not seen.

Supplementary Table 28 records the evaluated comparator contracts. The primary benchmark’s gene views are not interchangeable: a full-gene scPFN result, a support-selected tabular result and a gene-vocabulary embedding result compare practical inference routes rather than holding every input coordinate fixed. Hyperparameters below are the supplied evaluation settings, not proposed retuning.

**Supplementary Table 28.** Recorded comparator inputs and fitting settings.

| Comparator | Input and fitting data | Recorded settings |
|---|---|---|
| TabICLv2 | Support-selected genes; la-beled context | tabicl 2.2.0; released weights and package-default inference for the primary gene view. Support-only PCA is a separate sensitivity view. |
| TabPFN-3.5 | Support-selected genes; la-beled context | tabpfn 9.0.0; released weights and package defaults, includ-ing the feature guard. Non-commercial research use. |
| Kumo Tabular | Support-selected genes; la-beled context | Official 1.0.0 weights; 16 ensemble members for large, eight for small. Default recipe, at most 500 columns per member, logit averaging; float16 CUDA autocast with float32 weights. |
| Geneformer-V2-316M | Rank-value tokens mapped by Ensembl identifier; frozen mean embeddings | At most 4,094 genes per cell. Support-standardized L2 lo-gistic regression: *C* = 1, LBFGS, maximum 2,000 iterations. Geneformer 0.1.0 and Transformers 4.46.0. |
| scGPT whole-human | Gene-symbol vocabulary; frozen unit-length CLS embeddings | At most 1,199 nonzero genes per cell, seeded subsampling above this limit, 51 value bins. Support-standardized L2 logis-tic regression as for Geneformer V2; the unscaled regression of the original scGPT setting (*C* = 1, LBFGS, maximum 10,000 iterations) was a sensitivity analysis. scGPT 0.2.4. |
| Expression logistic re-gression | Support-selected expression genes or PCA; support fit only | Support standardization, *C* = 1, LBFGS, maximum 2,000 iterations, tolerance 10<sup>−6</sup>, random state 0. |
| CellTypist | Full processed gene panel; support fit only | CellTypist 1.7.1; *C* = 1, LBFGS, maximum 1,000 iterations, seed 42; no additional feature selection, stochastic-gradient fitting or query majority voting. Native one-versus-rest proba-bilities normalized for NLL/ECE without changing the best-match class. |
| SingleR | Full log-normalized panel; support cells as reference | BiocPy SingleR 0.5.0; classic pairwise markers, Spearman scoring, quantile 0.8, fine-tuning threshold 0.05. R SingleR 2.12.0 provided a separate concordance check. |
| scANVI | Up to 2,000 support-selected genes and counts | scvi-tools 1.4.2; scVI 400 epochs then scANVI ten epochs, training fraction 0.9, batch size 128, no class-balanced re-placement sampling (n_samples_per_label=None), seed 0. Separate inductive support-only and transductive support-plus-unlabeled-query conditions. |
| LDA diagnostics | Processed full-gene or 2,000-gene inputs; support fit | Diagonal, Ledoit–Wolf shrinkage and rank-32 low-rank covari-ance variants; recorded comparisons at ten and 100 supports. Full-gene low-rank comparisons use the Woodbury implemen-tation. |

##### Fixed inputs and feature provenance

The case builder checks the identity of the ZEBRA subsample and the evaluation-manifest identity before reusing its splits. The PBMC preparation joins exact source barcodes and retains the donor time codes without interpreting them as independently sampled subjects. Antibody quality-control totals in GEO metadata differed from the reproduction snapshot even though the antibody values and labels agreed. No protein-derived quantity entered inference. Feature selection is conditional on the labeled support matrix, except for the pre-existing kidney feature panels and the assay-availability mask explicitly described above.

For cortex count reconstruction, let *z*_*g*_ = exp (*x*_*g*_) −1 for a processed expression row and let *u* be its smallest positive entry. Candidate counts were *z*_*g*_ /*u*. A row was rejected if any coordinate was more than 0.001 from an integer or if its reconstructed CP10k/log-transform round trip differed by more than 2 × 10^−6^. Reconstruction preceded masking of unavailable genes. The 1,322 Yang Cortex cells failing this rule were excluded from eligible supports. Existing support rankings were filtered, preserved in order and extended deterministically from the eligible original support pool. The original query cohorts were retained exactly. These checks support a conditional integer-lattice reconstruction. They do not convert inferred counts into independently observed raw reads.

##### Sex-task units and label resolution

The study-matched oligodendrocyte positive control required XIST and at least four of RPS4Y1, DDX3Y, UTY, KDM5D and EIF1AY to have been measured. Its 46 female–male unit pairs spanned eight studies. Fourteen pairs entered each query split. The broader task added four Lim pairs and used sixteen query pairs. Common measured-gene universes were 16,708 and 12,668 genes, respectively, before support-selected 8,192-gene evaluation. Both tasks used the same four nested support-unit budgets, but 16 and 32 units supplied 160 and 320 cells per class, beyond the training support range. The joint change in studies and gene coverage is not a controlled removal of sex-linked genes. Means and ranges over reused-person splits are descriptive.

PBMC fine-task eligibility used the original donor quotas. Candidate tasks were retained when

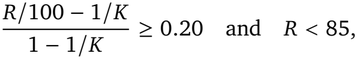

where *K* is the class count and *R* is the larger mean balanced accuracy of nearest-class-mean and logistic-reference classifiers at 100 supports. These references used support-standardized 2,000-gene expression. The rule did not consult scPFN/proxy outputs, but it did consult reference predictive performance and query labels. It therefore does not create an independent external test set. Nested labels and overlapping cells also prevent interpreting an eight-task mean as eight biological replicates.

##### Metric definitions

With *K* query classes, class sizes *n*_*c*_ and predictions *ŷ*_*i*_, balanced accuracy was

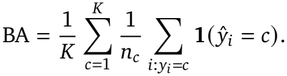

Every declared class had to occur among the queries. The scorer rejects silent class dropping. Probabilities were obtained from class logits, and NLL was −*n*^−1^∑ _*i*_ log max (*p*_*i,yᵢ*_, 10^−12^). ECE was 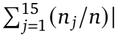 accuracy_*j*_ − confidence_*j*_ |, using confidence equal to the maximum class probability and bins [(*j* − 1)/15, *j* /15) for *j* = 1, …, 15 with the final right edge included. Empty bins contributed zero. Reported BA is multiplied by 100. BA differences are percentage points. AUC remains on the zero-to-one scale.

For a paired diagnostic contrast over *D* support draws, *d*_*s*_ was computed within draw before averaging. The conditional 95% interval was 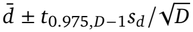. This construction was used only where the analysis supplied a ten- or twenty-draw interval. It was not applied to the three-draw headline benchmark or reused-person sex controls.

##### ROSMAP benchmark

Donors were eligible with recorded sex and age and at least 30 nuclei each of microglia with perivascular macrophages, oligodendrocytes and L2/3 intratelencephalic neurons (745 donors). Only nuclei measured on all 37,542 atlas genes were used. Nuclei of a later recovery that were measured on fewer genes were excluded, so that no unmeasured gene entered as a zero. The studies were multiome profiles of the superior temporal gyrus ^84^, the profiles of Green et al. and Fujita et al. ^49,85^ without donors that also had multiome profiles, and those of Mathys et al. ^86^. A donor eligible in more than one was assigned to the first, in this order, and only its nuclei and labels from that study were used. Seven units of the atlas (18,713 nuclei) that its documentation lists for exclusion from donor-level analyses could not be identified and were not excluded. Counts are CellBender-denoised reads rather than unique molecules. Recorded sex was used as given, although a few superior-temporal-gyrus donors of the atlas have sex-chromosome expression that disagrees with it. CERAD runs from 1 (definite) to 4 (no Alzheimer’s disease). Age bins were under 80, 80 to 84, 85 to 89 and 90 years or older. Studies that code ages above 89 as 89 place those donors in the 85-to-89 bin. In each split and for each endpoint and sex, cases and controls were paired within study and age bin by seeded permutation, and surplus donors of the larger class were left out of that split. Each split’s query held 30, 20 and 16 pairs per sex for the three endpoints (120, 80 and 64 donors), allocated across strata in proportion to their pairs. The remaining pairs formed the support in a seeded order, so supports are nested across levels and all levels of a split share its query. The large support was the largest equal number of pairs per sex, at most 20, available in every split (40 donors per class, and 34 for Braak). CERAD 1 versus 4 adds a support of 71 female and 41 male pairs (112 donors per class): the 73 and 41 pairs of the analysis inspected during development, capped to the female pairs that every split had available. No two splits shared a support. Logistic regression returned no output for 38 of the 120 cases with 34 or more donors per class, where its predicted log-probabilities underflowed. These cases are missing, not zero, and tasks lacking them are excluded from its comparisons. Because all tasks come from one cohort, the cluster bootstrap over query collections used for the tasks beyond cell type gives no interval. Instead, each of 10,000 replicates resampled the query donors with replacement within strata of sex, study, age bin and CERAD class, applied each donor’s multiplicity as a weight in every split, level, cell type and model (a weighted Mann–Whitney AUROC on the stored donor scores), and resampled the ten splits of each endpoint. Intervals are percentiles, and paired differences use the same replicates for both models. The remaining values in this paragraph are donor AUROC × 100. Permuting support labels between donors within sex, with 8 donors per class, gave means of 48.3 to 50.6 across models (scPFN, 48.9), and logistic regression on donor age and study gave 48.5 to 51.8. With 34 or more donors per class, scPFN’s AUROC was highest in microglia of the three cell types in every endpoint. On CERAD 1 versus 4 with 112 donors per class it reached 73.7 (66.8–80.3), against 82.3 (76.3–87.7) for Kumo-L trained on scPrior. That model was the only comparator more accurate than scPFN in any comparison, pooled or per endpoint, cell type or task: in microglia with 34 to 40 donors per class (scPFN − model, −3.0, −5.7 to −0.4) and on CERAD 1 versus 4 with 112 (−3.0, −6.0 to −0.2). A Nadeau–Bengio interval ^115^, 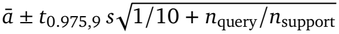 where *ā* and *s* are the mean and standard deviation over the ten splits and *n*_query_ and *n*_support_ the numbers of query and support donors of both classes, was a median 5 to 10 times as wide as the bootstrap interval with 2 to 8 donors per class, about twice as wide with 34 to 40 and similar with 112. For scPFN on CERAD 1 versus 4 in microglia with 40 donors per class (80 support and 80 query donors) it gave 57.5–78.1, against 60.8–74.4 from the bootstrap.

##### Knock-in variant of the sweep

Deletion sets a query gene to zero and therefore cannot credit a gene whose informative state is its absence, such as a target depleted by CRISPR interference. The knock-in variant replaces gene *g* of a query cell by a reference value *r*_*g*_, the mean of the support cells of the classes other than the cell’s predicted class, scaled to the query cell’s depth. The sweep is unchanged except that the replaced standardized coordinate is computed at the query cell’s own depth (deletion can use any depth because log (1 + 0) does not depend on it), and the first-order corrections become −*∂m*/ *∂d* (*r*_*g*_ − *x*_*g*_) − *∂m*/ *∂q* (𝟙 [*r*_*g*_ > 0] − 𝟙 [*x*_*g*_ > 0]) /*G* for read depth *d* and detected fraction *q* over *G* genes. Against exact replacement of 30 genes in 48 cells, the median per-cell Spearman correlation was 1.000 (relative error 0.006) in a CRISPR-interference case and 1.000 (0.005) in a sci-Plex3 case.

##### Prespecified analyses of donor- and cell-resolved evidence

The following analyses were written into the project record before any association was computed. The data were the cross-fitted donor-level attributions of the cohort-scale analysis (primary: microglia, CERAD 1 versus 4 with balanced supports, averaged over three repeats), replicated in the Mount Sinai donors scored with ROSMAP supports. Programs were ten Hallmark sets (TNF-*α* signaling via NF-*κ*B, inflammatory response, interferon-*α* and interferon-*γ* response, complement, unfolded protein response, oxidative phosphorylation, cholesterol homeostasis, mTORC1 signaling and hypoxia), homeostatic microglia (P2RY12, P2RY13, CX3CR1, TMEM119, CSF1R, SELPLG, GPR34, SALL1, OLFML3, LPAR6), disease-associated microglia (human orthologs of the genes of Keren-Shaul et al.: APOE, TREM2, TYROBP, CST7, LPL, SPP1, ITGAX, CD9, AXL, CLEC7A, CTSB, CTSD, CD63, LGALS3, GPNMB), MHC class II (HLA-DRA, HLA-DRB1, HLA-DPA1, HLA-DPB1, HLA-DQA1, HLA-DQB1, CD74, CIITA, HLA-DMA, HLA-DMB) and, as an artifact set, immediate-early and ex vivo activation genes (FOS, FOSB, JUN, JUNB, EGR1, IER2, IER3, HSPA1A, HSPA1B, DUSP1, NR4A1, ATF3, CCL3, CCL4, NFKBIZ, NFKBID) ^116^. A donor’s program evidence was the mean attribution over the program’s genes, standardized against 1,000 random gene sets matched in detection and expression. (N1) Program evidence was regressed on each of nine variables never used as labels (APOE *ε*4 dosage, clinical diagnosis, tangle density, amyloid load, TDP-43 stage, Lewy bodies, cerebral amyloid angiopathy, arteriolosclerosis and hippocampal sclerosis) with class, sex, age and study as covariates. False discovery rates were controlled over the program × variable tests, and post-mortem interval and brain pH were analyzed as technical controls. A finding required a false discovery rate below 0.05 and, where the Mount Sinai variables allowed (APOE, clinical dementia rating), the same sign with one-sided *P* < 0.05 in the Mount Sinai donors. Non-negative matrix factorization of the class-1 donors’ profiles (2,000 genes with the largest scores, with the rank chosen by agreement across repeats) described heterogeneity. The factors were annotated by a Fisher test of their 100 highest-loading genes against the Hallmark sets, their donor loadings were tested against the same variables, and the Mount Sinai CERAD 1 donors were projected onto them. (N2) Per-nucleus margins of the first repeat were compared between class-1 and class-0 donors within each microglial supertype of the atlas annotation (Mann–Whitney test), and the fraction of a donor’s scored nuclei with a positive margin was regressed on tangle density and on amyloid load with class, sex, age and study as covariates. Because the Mount Sinai records lacked tangle-density measurements, we selected Braak stage as the available measure of tangle pathology before examining the Mount Sinai association. (N3) Among donors with CERAD 1–2 and Braak stage IV or higher, the donor scores and program scores of cognitively unimpaired donors were compared with those of donors with Alzheimer’s dementia (Mann–Whitney test, and for donor scores also a linear model with sex, age, study, Braak stage and tangle density as covariates), and in the Mount Sinai donors a clinical dementia rating of 0 with one of at least 1. (N4) Pathways enriched in the cohort-scale attributions (false discovery rate below 0.05) but not in the atlas analysis (at least 0.25) were called new, and replicated when the Mount Sinai explanations or reference showed the same sign with a false discovery rate below 0.25. All pathway analyses were repeated without the artifact genes.

##### Conditional pool and operator updates for DS-LOO

For each query and its fixed predicted/runner-up classes, concatenate the pooled relation representations into *P* and the additive operator pair embeddings into *h*, with fixed-pair margin *H* (*P, h*). Holding query depth and detected fraction fixed, replace gene *g*’s relation vector *r*_*g*_ by its zero-expression counterpart 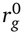. If *G* genes are supplied, the changes in the componentwise mean and RMS are

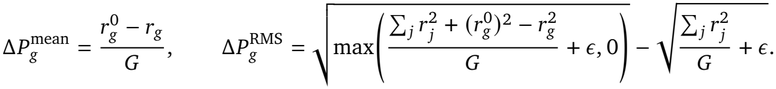

Top-two maxima and their indices give the exact maximum after replacement. Writing *L* = log∑ _*j*_ exp (*r* _*j*_) componentwise, the normalized log-sum-exp change is

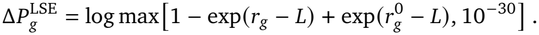

These replacements are exact conditional on the other relations and row-level scalars being fixed.

For the full operator, let Σ denote the fitted covariance in equation 11, restricted to support-variable coordinates, and let *v* be the support-fitted inverse diagonal scale and

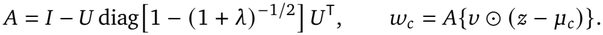

At fixed depth, setting gene *g* to zero changes its standardized coordinate by 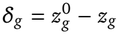. DS-LOO updates the own-gene whitening coordinate as

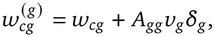

then applies the original clipping to [−8, 8], scaling by 1 /4 and support gate. Changes *A* _*jg*_ *v*_*g*_*δ*_*g*_ in other coordinates *j* ≠ *g* are omitted. Thus the low-rank operator introduces an explicit approximation beyond head linearization.

The operator’s scalar branch is updated separately. For every class *c*, its squared Mahalanobis distance changes according to

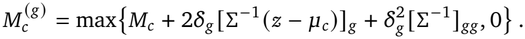

The implementation recomputes the original across-class centering, normalization, asinh transformation, gate-weighted recentering and gated scalar features from these distances, then reevaluates the nonlinear pair multilayer perceptron to obtain Δ*h*_*g*_. The resulting uncorrected approximation is

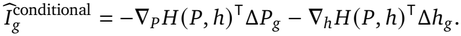

The second term is absent in the no-operator model. Pair-embedding reevaluation is exact for the conditional scalar inputs. The final scorer remains linearized. Selected-gene exact head replay evaluates *H* (*P* + Δ*P*_*g*_, *h* + Δ*h*_*g*_) and therefore isolates head linearization while retaining the conditional-state approximations.

##### First-order depth and detection correction

Let *d* = max (∑_*j*_ *x* _*j*_, 1) in count mode and *q* = *G*^−1^ ∑_*j*_ **1 (***x* _*j*_ > 0). With expression held fixed, differentiate the reconstructed fixed-pair margin with respect to independent depth and detection leaves at the original query. The implemented corrected estimate is

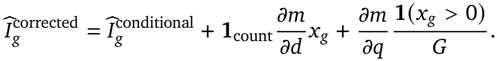

The depth derivative passes through the differentiable full query-side operator, including depth-induced changes to its whitening coordinates. It does not restore fixed-depth off-diagonal deletion effects. The correction is first order and does not eliminate nonlinear remainders or effects of clipping and the depth floor. Processed-mode inputs receive only the detected-fraction correction. Operator algebra uses float64, relation pools and head evaluation use float32, and TF32 is disabled.

The recovered historical consistency checks matched the reconstructed pooled representation and base operator channels exactly for all twelve case–model combinations. The largest recorded final-logit discrepancy was 1.04 × 10^−3^ for the reference model and 1.53 × 10^−4^ for the no-operator model. These checks are recorded execution diagnostics. They do not make the finite-deletion approximation exact.

Validation genes were drawn from unions of each method’s class-level top twenty, the bottom twenty for integrated gradients and the operator readout, and twenty random expressed genes, augmented with previously untested DS-LOO top/bottom genes. DS-LOO scored every gene, while exact validation covered this selected union. The analysis compared gradient-times-input and integrated-gradients variants ^82^ with the same finite-deletion target. Numerical agreement is evidence of fidelity to that target, not a proof that the attribution methods estimate identical scientific quantities. For the principal corrected-DS-LOO comparison, Spearman correlations were computed across the original exact-deletion gene set for each cell, summarized by the median within each class and then the median over classes. Constant or undefined correlations were excluded by the recorded finite-value rule. Relative Euclidean error was computed within each class after flattening the gene-by-selected-cell arrays, ∥Î − *I*∥ _*F*_/∥ *I* ∥_*F*_, and summarized by the median across classes. Additional DS-LOO-selected extreme genes augmented separately labeled uncorrected validation statistics. They did not augment the principal corrected statistic. Exact head replay and finite query deletion were kept distinct. Deletion-curve reversal denotes the original predicted-versus-runner-up margin becoming negative, not a recomputed global-argmax label change. Validation quantifies agreement with the specified finite-deletion target and supplies no analytical error bound or causal biological interpretation. The six cases include two representations of the same kidney cells and therefore are not six independent cohorts. Cell-level deletion curves and support-plus-query deletion experiments were kept separate because the latter refit the support statistics.

#### Query-gene deletion and DS-LOO

In the Alzheimer’s cohort, for every cell type and support level, exact deletion of 30 genes in 48 nuclei of the first split checked the sweep (class-mean Spearman correlation of at least 0.95 and median relative error of at most 0.25). Exact replacement in 48 cells and 30 genes checked the replacement variant of the sweep in the same way.

For a query *x* and fixed support set *S*, let *a* and *b* be the initially highest- and second-highest-logit classes. Define the fixed-pair margin *m*(*x*; *S*) = *f*_*a*_ (*x*; *S*) − *f*_*b*_ (*x*; *S*). The exact deletion target for gene *g* was

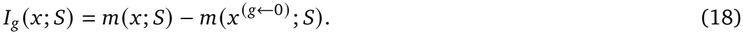

Only the query gene was set to zero. Support summaries and the fitted covariance operator were held fixed. A positive effect supports the original predicted class relative to its original runner-up. It is neither an expression-direction statistic nor an experimental perturbation effect. Negative effects oppose this fixed-pair margin. A gene already at zero has zero deletion effect, so this intervention cannot measure predictive information carried by its absence.

DS-LOO approximates all query-gene deletions by updating the mean, root-mean-square, maximum and log-mean-exp pools when each gene’s relation vector is replaced by its zero-expression counterpart. It also updates the gene–gene operator’s class-distance scalars and reevaluates their learned pair embedding. A first-order expansion of the prediction head combines the pooled and pair-embedding changes. The own-gene whitening-channel change is retained, whereas changes propagated to other genes through off-diagonal whitening are omitted. An additional gradient calculation supplies first-order corrections for query read depth in count mode and for the detected-gene fraction. All single-gene effects of a cell are thus obtained in one sweep instead of one forward pass per gene. The technical supplement specifies the estimator, numerical stabilization and validation boundaries.

#### Biological visualization and figure provenance

RNA maps (Fig. 4c, Extended Data Fig. 3c and Supplementary Fig. 1) were computed from the exact support/query unions of four fixed cases: coarse PBMC at 100 supports per class, fine PBMC at ten, and development and held-study cortex at ten, all with support draw zero. These comprise 320, 800, 7,769 and 7,163 query cells, respectively. Prediction labels and probabilities were recovered from the reference checkpoint’s cached evaluation bundles, with matching observation identifiers, gene order and class order. Model predictions were not recomputed or changed by visualization.

For count inputs, rows were normalized to 10,000 counts and log1p-transformed. Already processed cortex values were retained. Using Scanpy ^36^, a visualization-only Seurat-flavour selection retained up to 2,000 variable genes from the unlabeled support/query union. Genes were standardized and clipped at ten standard deviations. Principal-component analysis retained at most 50 components, followed by a 15-neighbor Euclidean graph and UMAP ^117^ with minimum distance 0.3 and random seed 42. Coordinates were fitted once per case without annotation or prediction labels, then reused for reference, prediction, error, donor/study and gene overlays. Only query cells are displayed. These coordinates are RNA visualizations and were never used as classifier features.

The expression and detection matrices in Fig. 4d summarize labeled supports. Spatial expression overlays in Supplementary Fig. 1 show query values. Attribution panels use the original selected correctly classified query cells. Case-local attribution indices were joined to query barcodes through the original case manifests, with gene symbols restored in benchmark column order. Unexplained cells remain visibly distinct from zero-valued explanations. Expression and signed-attribution colors span the observed ranges independently. Attribution colors are centered at zero. No cells or effect outliers were removed for visual appearance. The synthetic illustration uses one predetermined mean-program bank from the stated cellular configuration and displays all 16,384 generated cells. Its anonymous genes and embedding are separate from the real-data maps. This illustration is not an additional realism or throughput measurement.

## Supplementary Figures

**Supplementary Fig. 1.**
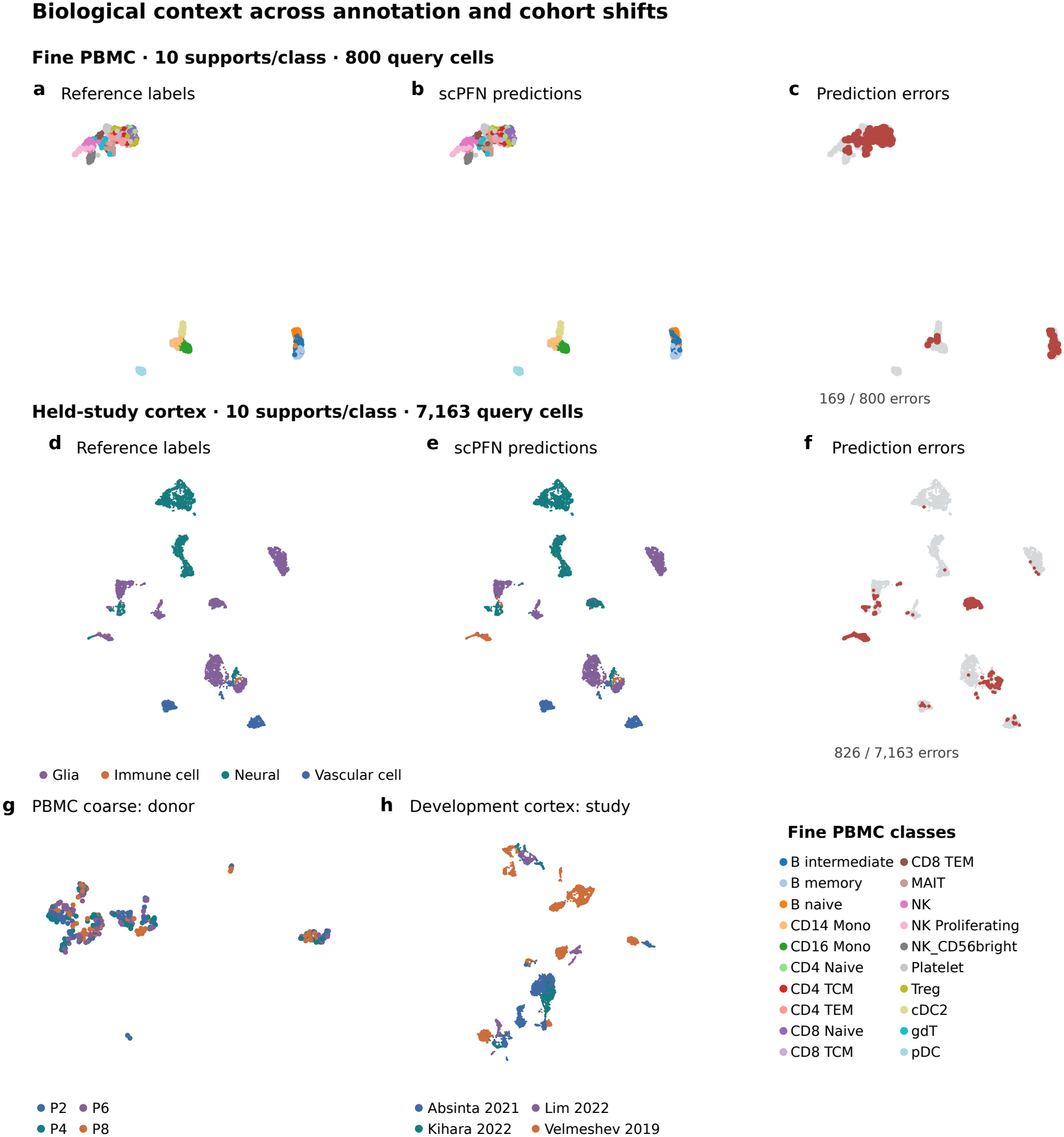
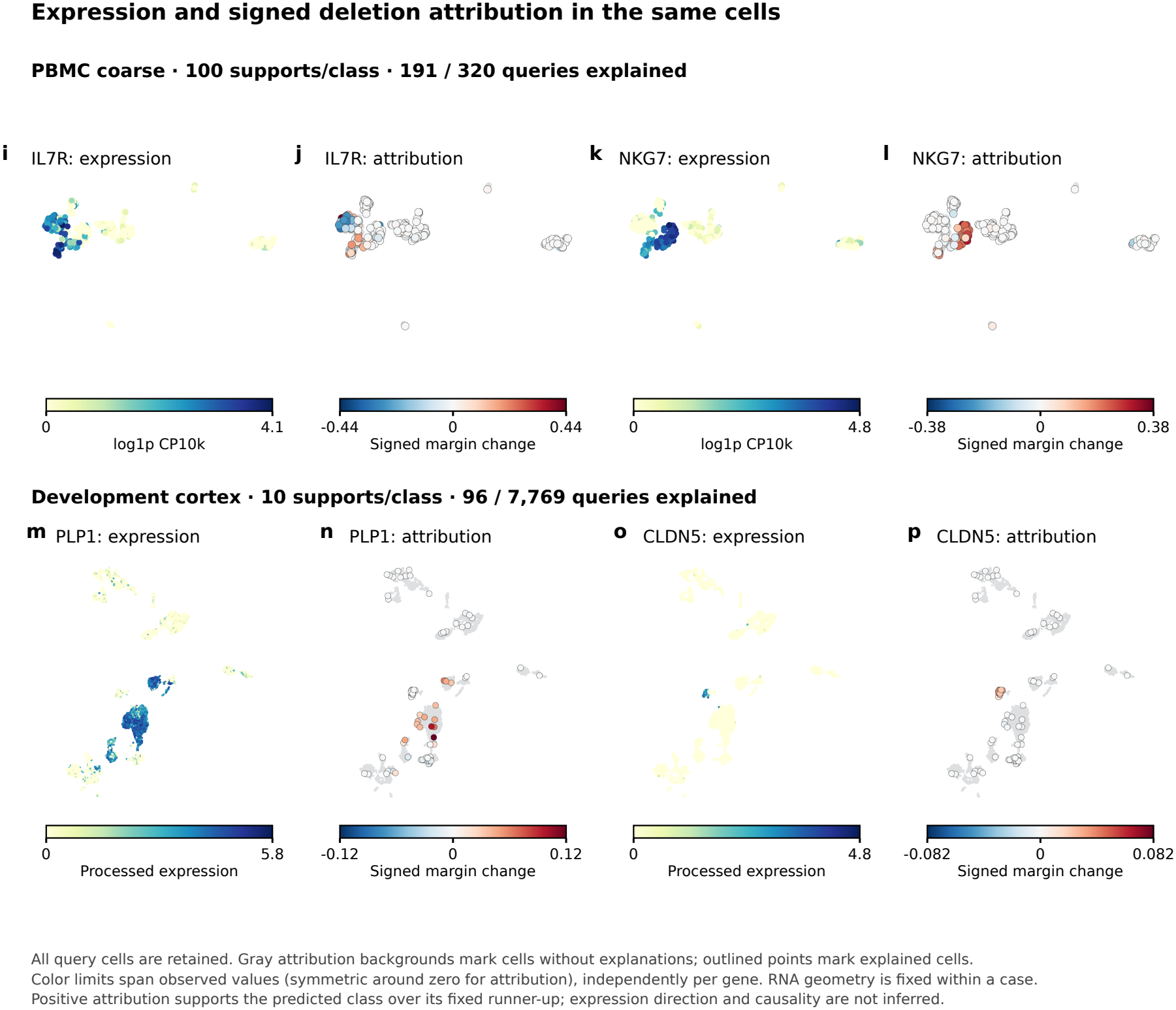
Expanded biological maps. **a–c**, Fine-PBMC reference labels, scPFN predictions and errors for all 800 queries at ten supports/class, draw 0. **d–f**, Corresponding views for all 7,163 held-study cortex queries, also at ten supports/class and draw 0. Gray points in error panels are correct predictions. Red points are errors. Fine PBMC uses a twenty-category palette. **g**,**h**, Coarse-PBMC donor context (320 queries, 100 supports/class) and development-cortex study context (7,769 queries, ten supports/class). These coordinates match Fig. 4c, Extended Data Fig. 3c and panels **i–p**. No batch integration is applied. All queries are retained. Each case’s RNA geometry was fitted once from its exact support/query union without labels: 2k HVGs, standardized expression clipped at ten standard deviations, at most fifty principal components, fifteen Euclidean neighbors and UMAP minimum distance 0.3, seed 42. Display preprocessing does not alter stored classifier inputs or outputs (see Supplementary Methods). Overlays within a case share coordinates. Independently fitted cases have no common coordinate frame. These maps show RNA variation and model outputs, not scPFN embeddings or independent cohort replication. Source data retain identities, coordinates and displayed values. The figure continues with panels **i–p. Expression and signed deletion attribution. i–l**, *IL7R*/*NKG7* query expression and corrected DS-LOO attribution in coarse PBMC (320 queries, 100 supports/class, draw 0). **m–p**, *PLP1*/*CLDN5* overlays in development cortex (7,769 queries, ten supports/class, draw 0). Marker choices preceded map generation. PBMC expression is log1p counts per 10,000. Cortex retains supplied processed values. Coordinates match panels **g**,**h**, Fig. 4c and Extended Data Fig. 3c. Expression uses each gene’s full observed range. Attribution limits are symmetric around zero, independently per gene. Positive attribution means that the observed gene favors the predicted class over its fixed runner-up. Negative values oppose that margin. Neither sign establishes regulation or causality. Pale-gray attribution backgrounds mark unexplained queries. Outlined colored points show all explained cells, including exact-zero scores, enlarged solely for visibility. Explanations cover 191/320 PBMC and 96/7,769 cortex queries, selected among correctly classified cells, and therefore do not characterize every query. Every query remains visible. RNA geometry and preprocessing are described in panels **a–h** and the Supplementary Methods. The renderer performs no additional normalization, embedding or model inference. Source data preserve cell identities, coordinates and displayed expression/attribution values.

